# Haplotype-based relationships for genomic selection and association mapping: a case study in a commercial hybrid maize breeding program

**DOI:** 10.64898/2026.12.18.774453

**Authors:** Romain Kadoumi, Nicolas Heslot, Fabienne Henriot, Alain Murigneux, Mathilde Berton, Laurence Moreau, Alain Charcosset

**Author notes:** **Corresponding author:** Alain Charcosset, UMR Génétique Quantitative et Evolution (GQE) - Le Moulon, Université Paris-Saclay, INRAE, CNRS, AgroParisTech, IDEEV, 91190, Gif-Sur-Yvette, France.

## Abstract

Continuous improvement of agronomic traits is a major goal of breeding programs. Although genome-wide association studies (GWAS) are typically conducted in diversity panels or designed mapping populations, breeders primarily work with highly selected, related, and continuously renewed material. We tested if routine breeding data can reveal useful polymorphisms and if a different genomic covariance modeling would affect inference. We analyzed six phenotypic traits in 24,272 experimental maize hybrids from a commercial European breeding program, comparing haplotype-based genomic relationship matrices (GRMs) with conventional SNP-based GRMs for genomic selection and GWAS. Haplotype-based GRMs modified variance decomposition and genomic predictions across traits. On average 14.5% of the inbreds in the top 10% of selected candidates differed between GRM parameterizations. They also yielded 79 additional significant marker-trait associations, including signals in known flowering- and height-related regions. Haplotypes carrying favorable variants were relevant to modern breeding objectives: shorter plant architecture, stable flowering time, and increased grain yield. These results demonstrate that large unbalanced routine breeding-data can support useful polymorphisms discovery within elite breeding germplasm. They further show that the estimation of genotype relatedness in GRMs, notably with a haplotype-based method, affects genomic predictions, association detection and interpretation.

**PLAIN LANGUAGE SUMMARY:** Genetic information helps breeders select parents that can produce superior hybrids, but the way genetic relatedness is estimated can affect their decisions. We compared estimates based on individual genetic markers with haplotypes (i.e., groups of neighboring markers inherited together) in more than 24,000 maize F1 hybrids, evaluated for six traits, in a commercial European breeding program. On average, 14.5% of the parents ranked in the top 10% differed between the two methods. Haplotypes-based genetic relatedness also detected 79 additional associations between markers and traits, including variants linked with shorter plants, stable flowering time, and higher grain yield. This study shows that routine breeding data can reveal useful genetic diversity within elite maize populations. It also shows that haplotypes offer a complementary view of relationships among breeding lines, which can help breeders find additional variants and understand how robust their selection decisions are.

## INTRODUCTION

In recent years, the development of genomic selection (GS) has revolutionized animal and plant breeding It is built upon the theoretical foundations of quantitative genetics and linear mixed-models and extends the best-linear unbiased prediction (BLUP) framework of breeding values based on pedigree (Henderson 1975). Whereas pedigree-based BLUP (PBLUP) relies on accurate pedigree records, genomic BLUP (GBLUP) uses dense single nucleotide polymorphism (SNP) markers to construct GRMs and estimate genomic breeding values (Habier et al. 2007; VanRaden 2008). By capturing Mendelian sampling and marker linkage disequilibrium (LD) between markers and causal loci, from models calibrated on genotyped and phenotyped individuals, GS can predict the expected genetic values of untested individuals based on their genotypes and discriminate superior individuals within families without additional phenotyping (Bernardo 1994). This enables higher selection intensity, shorter breeding cycles, lower phenotyping costs, and faster decision-making, thus translating into increased genetic gain (Schaeffer 2006; Bernardo and Yu 2007; Jannink 2010; Hickey et al. 2017). In crops, GS is particularly valuable for polygenic traits, including yield, grain quality, and plant architecture, controlled by numerous small-effect loci. However, prediction accuracy varies with trait heritability, population size, relatedness among genotypes, marker density, and marker–causal locus LD (Habier et al. 2007; Jannink et al. 2010; Technow et al. 2014). Genome-wide association studies (GWAS) test marker–phenotype associations to identify genomic regions underlying complex traits. Accounting for population structure and using adequate marker density facilitates characterization of trait genetic architecture and major-effect regions (Yu et al. 2006; Buckler et al. 2009; Kang et al. 2010). Together, these approaches support informed breeding decisions, prediction of inbred and hybrid performance, identification of important agronomic alleles, and accelerated recycling of elite genotypes, contributing to genetic gain (Hickey et al. 2017; Jines et al. 2025; Hernandez and Vogel 2026).

Advances in high-throughput genotyping, sequencing, and molecular analysis have enabled large-scale haplotype-based approaches as alternatives to single-marker analyses in crop genetics and breeding. Haplotypes refer to the combinations of closely-linked phased DNA variants that tend to be inherited jointly with limited recombination (Clark et al. 1998; Daly et al. 2001; Gabriel et al. 2002; Clark 2004). Compared with individual SNPs, which primarily capture identity-by-state, haplotypes can better reflect identity-by-descent, thus providing higher resolution for ancestry, population structure, relatedness, and recombination history (Lawson et al. 2012; Romay et al. 2013). They also facilitate tracking ancestral chromosomal segments, introgressions, bottlenecks, and selective sweeps, supporting monitoring of diversity, inbreeding, and long-term genetic trends in elite germplasm (Coffman et al. 2020; Bornowski et al. 2021). In GS and GWAS, haplotypes may strengthen LD with causal quantitative trait loci (QTLs) and capture local epistatic interactions among adjacent genes, intragenic variants, or regulatory elements (Meuwissen and Goddard 2000; Jiang et al. 2018). Reported improvements in genomic prediction accuracy are nevertheless trait-dependent (Cuyabano et al. 2014; Cuyabano et al. 2015a; Cuyabano et al. 2015b; Hess et al. 2017; Weber et al. 2023). In GWAS, fitting multiallelic haplotypes as fixed effects can increase degrees of freedom per test, but may reduce the number of tests, improve computational efficiency, and reveal associations missed by single-marker analyses because of SNP ascertainment bias or distorted LD patterns (Lorenz et al. 2010). Haplotype-based GRMs may modify estimated genetic relationships, affecting variance partitioning and prediction in GS and population-structure correction in GWAS. It is therefore interesting to evaluate the benefit of using them for understanding genetic variation and improving crop breeding.

Hybrid maize (*Zea mays subsp. mays*) breeding provides a relevant setting for comparing SNP- and haplotype-based GRMs. Breeders maintain differentiated heterotic groups and improve both parental groups based on intergroup hybrid performance, through the divergent stacking of favorable alleles and maximization of the complementary between the parental pools, often using tester-based reciprocal recurrent selection (Comstock et al. 1949; Hallauer et al. 1983). In quantitative genetics terms, hybrid performance is commonly partitioned into (1) the two parental general combining abilities (GCAs), which capture, for each parent, the parental additive effects, the average dominance against the opposite group, and intra-group additive epistasis, and (2) the specific combining ability (SCA) between the two parents, representing deviations from additive expectations based on parental GCA, and reflecting the departure from the average dominance and the inter-group epistatic effects (Sprague and Tatum 1942). Genomic models can also decompose hybrid genetic variance into additive, dominance and additive-by-additive epistasis components (González-Diéguez et al. 2021). The relative magnitude of additive versus non-additive variance determines whether selection within parental populations based on GCAs or selection of specific single-cross combinations (SCA) mostly drives genetic gain on hybrid values.

Maize GWAS have commonly relied on diversity panels, nested association mapping populations, or other purpose-built mapping resources (Buckler et al. 2009; Yang et al. 2018; Luo et al. 2020). In contrast, in applied breeding populations, long-term selection, breeding history, and genomic selection can shape the variation available for analysis: major-effect elite alleles may be fixed, families are strongly related, crosses are highly unbalanced and sparse, testers are repeatedly used, and phenotypes accumulate across years and environments. These features may reduce suitability of such population for association mapping purposes due to low diversity, marker fixation, high LD, and strong relatedness and population structure (Stich et al. 2005; Stich et al. 2007; Kadoumi et al. 2025). Nevertheless, analysis of breeding populations is directly relevant to improvement because it investigates allelic variation in the target elite germplasm and estimates population-specific allele substitution effects in breeding-relevant genetic backgrounds (Stich et al. 2006; Würschum 2012). Our first objective was therefore to assess whether routine multiyear data from a commercial hybrid maize breeding program could identify trait-associated variation of practical relevance within elite germplasm. Our second objective was to determine how the representation of the background genetic covariance affected genomic evaluations and association inference. Although haplotype-based approaches have been investigated in genomic prediction and association mapping, their effects on GRM construction, to model background covariance, remain less well characterized, especially in routine multiyear commercial hybrid breeding data. Understanding the consequences of using haplotypes in GRMs is important for interpreting genetic variance components and assessing the robustness of breeding evaluations and association signals.

We compared SNP-based GRMs with haplotype-informed GRMs from LD-defined blocks, and evaluated consequences of their use on both genomic evaluations and GWAS. This study was carried out using 24,272 experimental hybrids evaluated from 2015 to 2024 for six agronomic traits in a commercial European dent maize breeding program. For the marker-trait association analyses, we deliberately retained the same SNPs as the tested variants under both covariance parameterization, keeping focal-marker coding, test degrees of freedom, and the number of tests unchanged. This design allowed us to assess the sensitivity of association inference to the representation of background genetic covariance. Specifically, we aimed to (1) compare relationship structures and estimated genetic variance components between the two GRM covariance parameterizations; (2) quantify changes in hybrid and parental genomic evaluations; (3) assess the informativeness of GWAS using routine multiyear data from elite hybrid germplasm; (4) identify shared and GRM-specific SNP-trait associations; and (5) characterize underlying haplotypes in associated regions and track their frequency changes over time in parental and hybrid populations.

## MATERIALS AND METHODS

### Plant material, phenotypic data and adjusted means

We analyzed the hybrids evaluated from 2015 to 2024 in the *Limagrain Field Seeds* European mid-early/mid-late maize breeding program. This breeding program targets high-yielding grain dent hybrids adapted to southern France, Central and Eastern Europe (i.e., FAO maturity rating ranging 330-500) (Kadoumi et al. 2025). Phenotypic data comprised grain yield (GY; q-ha^-1^, adjusted to 15% grain moisture) and grain moisture at harvest (GM; % fresh weight) for 24,272 single-cross hybrids. Secondary traits were also recorded: plant height (PH; cm), ear height (EH; cm), ear-to-plant height ratio (EHPH), and silk emergence (FLO: number of days after June 1^st^), available for 23,258, 23,208, 23,021, and 14,803 hybrids, respectively. We excluded hybrids with fewer than 10 GY observations across environments (year x location combinations), environments containing fewer than 10 distinct hybrids, and inbred parents found in less than two hybrids. The final dataset included 349,960 observations from 24,272 hybrids derived from 3,576 Stiff Stalk (SS) female and 4,395 Non-Stiff Stalk (NSS) male parents, with on average 14 observations per hybrid. Phenotypes used as input in the computation of across-environments hybrid BLUPs were hybrids best linear unbiased estimates previously adjusted separately for within-field spatial effects. For each trait, across-environments hybrid BLUPs were obtained using the mixed model:

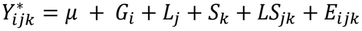

Where 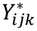 is the adjusted phenotype (BLUE) of the hybrid *i* at the location *j*, in the growing season *k; μ* is the intercept; *G*_*i*_, *L*_*j*_ and *S*_*k*_ are the random hybrid, location, and growing-season effects, respectively; *LS*_*jk*_ is the random location x growing-season interaction; and *E*_*ijk*_ is the residual error. All random effects were assumed to be independently, normally distributed and mutually orthogonal with variance 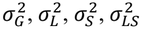, and 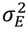. Unless otherwise stated, analyses were conducted in R v4.4.1 (R Core Team 2024), and visualizations were produced using ggplot2 v3.5.1 (Wickham et al. 2024).

### Genotyping, haplotype blocks construction

Parental inbred lines were genotyped using the *Limagrain*-designed Affymetrix array, comprising 18,780 SNPs selected to represent polymorphism in temperate European germplasm (Kadoumi et al. 2025). Missing genotypes were imputed and phased using the software BEAGLE v5.4, with default settings and no reference dataset (Browning et al. 2018). The dataset comprised 7,971 parents (3,576 SS and 4,395 NSS) genotyped at 18,529 SNPs, without filtering for minor allele frequency or marker heterozygosity. SNPs were coded 0, 1, or 2 for homozygous for the reference allele, heterozygous, or homozygous for the alternative allele genotypes, respectively, with the most frequent allele designated as the reference. Population structure was visualized by principal component analysis using *smart_pca()* in the R package *smartsnp* v1.1.0 with the eigenstrat method (Price et al. 2006; Herrando-Perez et al. 2021). Consecutive haplotype blocks (haploblocks) were defined jointly across both parental groups using the Solid Spine algorithm in HaploView v4.2, without accounting for population structure or relatedness (Barrett et al. 2005). The minimum D’ threshold was 0.2, and the maximum pairwise marker distance was 50 Mb (Kadoumi et al. 2026). All SNPs were assigned to blocks without allele-frequency or LD-pruning; single-SNP blocks were retained.

### Variance decomposition and genomic evaluations

Trait variance was partitioned using the AD(AA) GCA model proposed by González-Diéguez et al. (2021), fitted to hybrid BLUPs with either SNP-based or haplotype-informed GRMs:

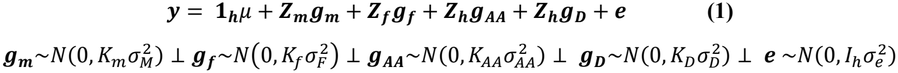

Here, ***y*** is the vector of BLUPs of *h* hybrids, **1**_***h***_*μ* is the intercept, ***g***_m_, ***g***_f_, ***g***_AA_, and ***g***_D_ are the vectors of male and female GCA effects, hybrid additive-by-additive epistatic, and hybrid dominance effects, respectively, and ***e*** is the vector of residuals. The ***Z*** matrices are incidence matrices that link observations to the corresponding genetic effects. The ***K*** matrices are the GRMs described below, and *σ*^2^ denotes each variance component. All random effects and residuals were assumed to be mutually orthogonal. Variance components were estimated by restricted maximum likelihood using the Min-Max algorithm in the *MMEst()* function from the R package *MM4LMM* v3.0.3 (Laporte et al. 2022; Laporte et al. 2024). Genetic-effect BLUPs were obtained with the *MMBlup()* function and compared between GRM parameterization to assess potential changes in selection decisions (e.g., values, ranking). Breeding consistency between GRM approaches was defined as the proportion of common individuals selected at a given truncation threshold.

### Genomic relationship matrices computation for biallelic and haplotypic molecular data

Genomic relationship matrices for the parental GCA effects were computed following GRM method 1 from VanRaden (2008):

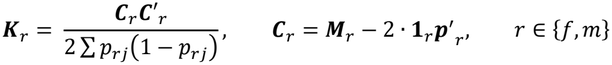

For parental group *r*, ***M***_*r*_ contains the genotype matrix with reference-allele dosages coded 0, 1, and 2 for the reference-allele homozygote, heterozygote, and alternative-allele homozygote, respectively, ***p***_*r*_ is the vector of the reference-allele frequencies in the group *r*, and **1**_*r*_ is a vector of ones of length equal to the number of parents in the group *r*. ***K***_*r*_ is then divided by two following González-Diéguez et al. (2021). The hybrid additive-by-additive epistatic GRM was computed as follows González-Diéguez et al. (2021):

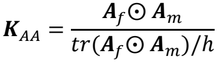

Here, ***A***_*r*_ = ***Z***_*r*_***K***_*r*_***Z***′_*r*_ maps parental relationships to the *h* hybrids, and ⨀ denotes the Hadamard product. The dominance GRM was obtained following González-Diéguez et al. (2021), with extended marker coding to accommodate residual parental heterozygosity:

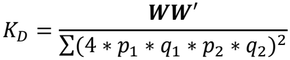

Here ***W***, the genotypic matrix (n x m) for the hybrids constructed from the parental genotypes, *p*_1_ and *p*_2_ are the frequencies of the reference allele in the female and male parents, respectively (Table 1). All GRMs were regularized to be positive-definite by adding 10^-6^ to the diagonal entries. Haplotype-based GRMs were constructed by converting haplotypes within each block into pseudo-biallelic markers and integrating blockwise contributions using the ICGRM approach (Jiang et al. 2019). Transformation was performed per-haploblock to give similar weights to all haploblocks and avoid unbalanced number of haplotypes per haploblock. SNP-based and haplotype-based GRMs were compared using correlations across all, diagonal, and upper-triangle off-diagonal entries. Eigen decomposition was computed, using the R function *eigen()*, to evaluate cumulative explained variance (i.e., inertia distribution) across the first 10 eigenvalues. The corresponding eigenvectors were compared by Procrustes superimposition alignment using *protest()* in the R package *vegan* to check for their geometric similarities (Oksanen et al. 2025). Overall matrix similarity was also assessed using the RV coefficient using the function *coeffRV()* of the R package *FactorMineR* (Robert and Escoufier 1976; Husson et al. 2026). In linear mixed model analyses, genetic variance estimates depend on the specification of the variance-covariance matrix. As a result, different sources of relationship information may lead to different variance components estimates. These differences are well known when comparing pedigree-based and marker-based models, but can also arise among marker-based models using different standardizations procedures for the same relationship matrix (Legarra 2016). To compare variance estimates across GRM parameterizations, we applied the normalization procedure of Legarra (2016):

**Table 1.** Dominance marker coefficients assigned to each combination of parental genotypes used to construct the dominance GRM for hybrids. Rows and column correspond to the genotypes of parent 2 and 1, respectively; p_i_ and q_i_ are the frequencies of alleles A and a in parental population i

|  |  | Parent 1 |  |  |
|  |  | *AA* | *Aa* | *aa* |
|---|---|---|---|---|
| Parent 2 | *AA* | −2*q*<sub>1</sub>*q*<sub>2</sub> | *q*<sub>2</sub> \* (*p*<sub>1</sub> − *q*<sub>1</sub>) | 2*p*<sub>1</sub>*q*<sub>2</sub> |
|  | *Aa* | *q*<sub>1</sub> \* (*p*<sub>2</sub> − *q*<sub>2</sub>) | −0.5 \* (1 − 2*p*<sub>1</sub>)(1 − 2*p*<sub>2</sub>) | *p*<sub>1</sub> \* (*q*<sub>2</sub> − *p*<sub>2</sub>) |
|  | *aa* | 2*q*<sub>1</sub>*p*<sub>2</sub> | *p*<sub>2</sub> \* (*q*<sub>1</sub> − *p*<sub>1</sub>) | −2*p*<sub>1</sub>*p*<sub>2</sub> |

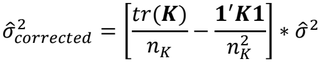

Here, *n*_*K*_ is the dimension of ***K*** and **1** is a vector of ones. These estimates are termed “corrected” in the results section.

### Genome-wide marker-trait association studies

Genome-wide associations for the six traits were performed at the SNP-level using a two-step fixed-variance procedure analogous to EMMAX (Kang et al. 2010). The tested SNPs were kept identical under the two GRM parameterizations. Thus, the comparison specifically evaluates how SNP-based versus haplotype-based modelling of polygenic background covariance changes association statistics, rather than comparing SNP tests with multi-allelic haplotype tests. For each trait and GRM parameterization, variance components were first estimated once from the null AD(AA) model, which contained no focal-marker effect. The resulting pre-computed total covariance matrix ***V*** combined female and male GCA, additive-by-additive epistatic, dominance, and residual covariance components and was then held fixed across all marker tests. This approximation avoids re-estimating variance components for each SNP while preserving the same covariance correction throughout a genome scan.

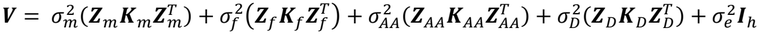

Parental markers genotypes were obtained from the imputed inbred genotypes, and hybrid genotypes were reconstructed *in silico* from their parents. SNPs were coded relative to the most frequent allele, consistently with GRMs construction. Markers with fewer than 50 minor-allele counts were excluded (i.e., approximately 0.3% for the least-recorded phenotypic trait). For each retained SNP, the alternative model was *y* = *X*_0_*b*_0_ + *X*_*m*_*b*_*m*_ + *u* + *e* (2), where *X*_0_*b*_0_ contains the intercept, *X*_*m*_*b*_*m*_ contains the focal-marker covariate or covariates, *u* is the sum of the four random genetic effects from the null AD(AA) model, and *e* is the residual, as defined in model (1). Marginally, y follows N(*X*_0_*b*_0_ + *X*_*m*_*b*_*m*_, ***V***), with ***V*** fixed at its null-model estimate. At the hybrid level, *X*_*m*_ included an additive dosage *x*_*A*_ and, a dominance indicator *x*_*D*_. At the parental-origin level, *X*_*m*_ included the female allele *x*_*F*_, the male allele *x*_*M*_, and *x*_*D*_. Fixed effects were estimated by generalized least squares. For each marker model, a matrix of contrasts *C* between marker effects was tested. The null hypothesis 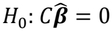 was evaluated with the Wald ***W*** statistic, which approximately follows a chi-square distribution with *df*, the number of degrees of freedom, equal to the rank of *C*.

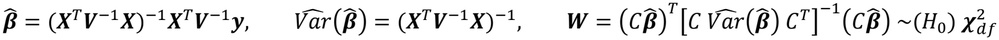

Here, ***y*** is the vector of phenotypic observations, ***X*** is the complete fixed-effect design matrix for a given marker model, and ***V***^−1^ is the estimated null-model inverse total covariance matrix, held fixed during marker testing. The vector 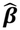 contains the estimated fixed-effect coefficients, and 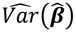 is their estimated variance-covariance matrix. *C* corresponds to the matrix of the tested contrasts.

We considered two complementary genetic parameterizations, defined at the hybrid and parental levels, respectively. At the hybrid level, marker genotypes were represented by an additive covariate *x*_*A*_, coding the number of copies of the alternative allele carried by the hybrid, and a dominance covariate *x*_*D*_, indicating hybrid heterozygosity. We tested the additive model *A* (1 df), the joint additive-dominance model *AD* (2 df), and the conditional tests *A[AD]* and *D[AD]* (1 df each), which assess the additive and dominance components, respectively, while accounting for the other component. Marker genotypes were also decomposed according to their female and male origins, using the covariates *x*_*F*_ and *x*_*M*_, together with a hybrid-specific deviation covariate *x*_*D*_. We tested the female additive effect *F* (1 df), the male additive effect *M* (1 df), their joint effects *FM* (2 df), and the full model including female-male-dominance *FMD* (3 df), as well as the corresponding 1-df and 2-df tests. In total, across both GRM parameterizations and 6 traits, 16 marker models were evaluated per SNP. These models distinguish an average hybrid additive effect, dominance, heterotic-group-specific substitution effects, and their joint contributions. They should not be interpreted as 16 independent GWAS because tests at the same focal SNP were correlated. Marker codings, model equations, and null hypotheses are provided in the Supplementary Material.

Multiple testing was adjusted using chromosome-wise eigen decomposition of marker correlations, with a cumulative explained-variance threshold of 0.995 (Gao et al. 2008). The estimated effective number of tests was 6,604, yielding *P* < 7.6 × 10^−6^ (0.05/6,604; −log_10_P = 5.12), compared with *P* < 2.7 × 10^−6^ (−log_10_P = 5.57) for Bonferroni correction across 18,529 markers for a genome-wide error rate of 5%. Population structure adjustment was assessed for each marker model, trait, and GRM parameterization using Q-Q plots and the genomic inflation factor λ^GC^ (Devlin and Roeder 1999), calculated as the median χ^2^ statistic derived from observed P-values divided by the theoretical median for the corresponding degrees of freedom. Values near 1 indicated little median inflation. We used a λ^GC^ > 1.4 as an operation threshold to flag analyses for further scrutiny. Elevated λ^GC^ can reflect unmodelled population structure, cryptic relatedness, or other sources of miscalibration from confounding effects, but can also arise from genuine polygenic signal (Price et al. 2010; Yang et al. 2011; Bulik-Sullivan et al. 2015). Favorable estimated allele effects were defined as positive for GY and negative for GM, FLO, PH, EH, and EHPH. For each GRM approach, significant marker-trait associations were grouped into QTLs. QTLs required at least two significant SNPs, associated with any of the six traits, within the same previously defined haploblock and within 1 Mb. Immediate adjacent haploblocks with significant marker-trait associations were merged into a single QTL. Marker clustering was performed across all six traits to identify putatively pleiotropic QTLs. QTLs were characterized by analyzing frequent haplotypes, public inbreds carrying them, temporal frequency change in parental and hybrid populations, and distributions of all six traits. Trait distributions between haplotypes were compared using t-tests. Candidate genes were identified using *MaizeGDB, EnsemblGenomes*, and published literature, including maize GWAS and functional studies using genome editing or transgenic approaches.

## RESULTS

### Haplotype segmentation and comparison between marker-based and haplotype-based GRMs

HaploView’s Solid Spine algorithm identified 1,316 LD-defined haplotype blocks (mean: 14.08 SNPs; range: 1-106 SNPs), comprising 163,976 unique haplotypes (mean: 124.6 per block; range: 2-1,174). SNP- and haplotype-based GRMs were highly concordant for parental additive effects and hybrid additive-by-additive epistasis, with correlations between 0.972 and 0.989 for diagonal element and between 0.979 and 0.982 for upper-triangle off-diagonal elements. Concordance was lower for hybrid dominance (0.768 and 0.734, for diagonal and off-diagonal elements, respectively), although variance of off-diagonal elements was comparable between parameterizations for all four genetic effects (Table 2). Nevertheless, variance explained by the first 10 principal components was broadly similar between parameterizations, differing between 0.28 to 4.48 percent. SNP-based parental additive GRMs explained more variance than haplotype-based GRMs, by 4.48 and 3.78 percent for female and male parents, respectively. Procrustes alignment scaling and RV coefficients likewise indicated strong agreement for parental additive and hybrid additive-by-additive GRMs but lower similarity for dominance (0.646 and 0.512, respectively; Table 2). Consistently, visualization of the first two principal components showed similar patterns between parameterizations for the additive and additive–additive GRMs, but more pronounced differences for dominance (Supplementary Figure 1).

**Table 2.**
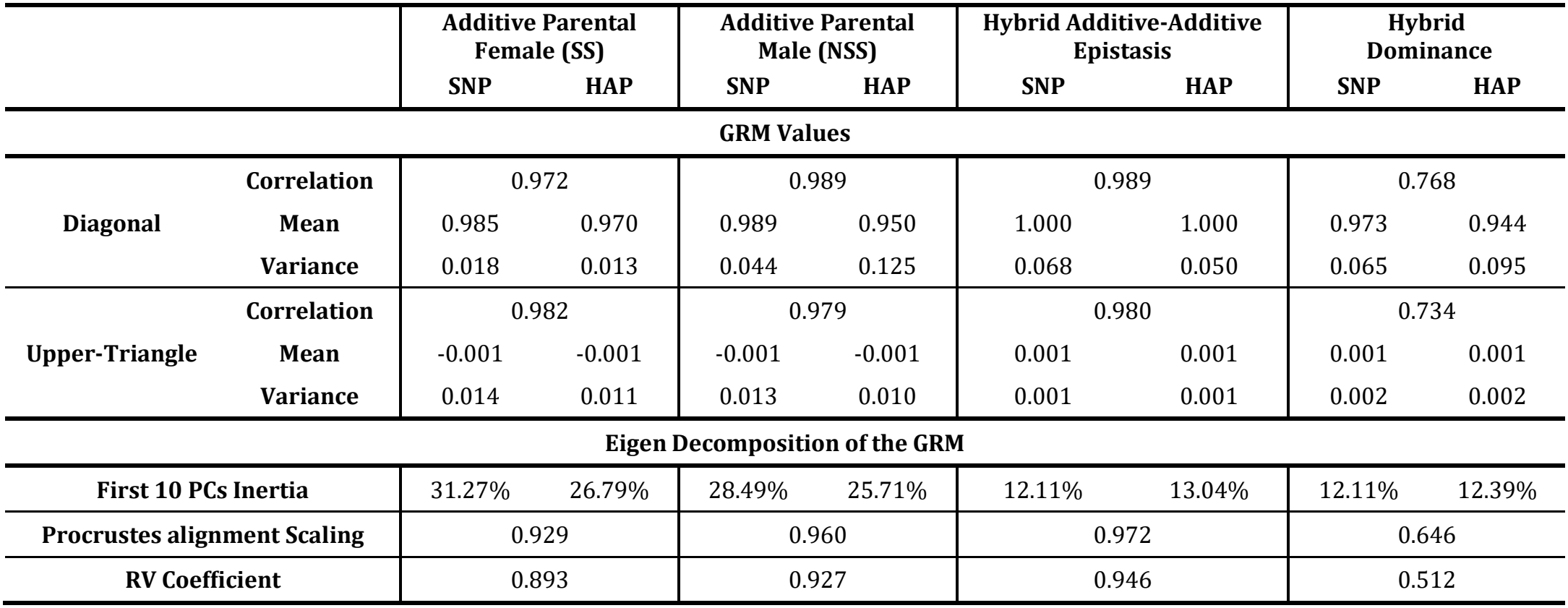
Comparison between SNP-based and haplotype-based GRMs for diagonal and upper-triangle values: correlation, means, variances, 10 first axes of the GRMs’ eigen decompositions, Procrustes superimposition alignment and RV coefficient.

### Impact of haplotype-informed GRMs on hybrid trait variances decomposition and genomic evaluations

Haplotype-based models had higher log-likelihoods and lower residual variance than SNP-based models (Supplementary Table 1). Across traits and under both GRM parameterizations, the sum of female and male GCAs represented the largest share of genetic variance, whereas non-additive variance, defined here as additive-by-additive epistasis plus dominance, was smaller. Male (i.e., NSS parent) GCA generally contributed more to genetic variance than female GCA, ranging from 22.32% of total genetic variance for GY to 53.95% for GM (Table 3). EHPH was the exception, with female and male GCA accounting for 30.8% and 25.4%, respectively, averaged across both GRM approaches. Within the non-additive component, additive-by-additive epistasis accounted for 83.45% (EHPH) to 99.75% (FLO), consistently exceeding dominance variance. Haplotype-based GRMs shifted this partition toward higher epistatic and lower dominance variance, with epistasis averaging between traits, 96.46% of non-additive variance compared with 87.81% for SNP-based GRMs. These differences describe model-dependent variance allocation and should not be interpreted directly as biological epistasis. Parental GCA variance estimates were lower under haplotype-based parameterization, except for GY.

**Table 3.** Use of SNP-based and haplotype-based GRMs in genomic mixed models for 6 key phenotypic traits. Summary results and variance decomposition of parental female additive GCA variance, parental male additive GCA variance, hybrid epistatic additive-additive variance, hybrid dominance SCA variance and error variance. For comparison purposes, as the GRMs do not have similar normalization, and different mean trace elements, variance components were corrected using the Legarra (2016) method to avoid deflation or inflation of the values. Genetic variance ratio was calculated using the corrected variance components

| **Trait** |  | **GRM Method** | **Log-Likelihood Difference** | **Genetic Variance Ratio** | **Decomposition of Variance Components with Legarra (2016) correction** |  |  |  |  |
|  |  |  |  |  | FEMALE GCA | MALE GCA | A-A EPISTASIS | DOMINANCE | ERROR |
|---|---|---|---|---|---|---|---|---|---|
| GY |  | SNP | -133.22 | 0.570 | 2.293 | 2.436 | 1.257 | 0.239 | 4.687 |
|  |  | HAPLOTYPE |  | 0.601 | 2.409 | 2.751 | 1.410 | 0.157 | 4.395 |
| GM |  | SNP | -326.72 | 0.932 | 1.019 | 1.618 | 0.147 | 0.010 | 0.205 |
|  |  | HAPLOTYPE |  | 0.943 | 0.871 | 1.285 | 0.658 | 0.003 | 0.170 |
| PH |  | SNP | -201.67 | 0.769 | 42.303 | 47.450 | 6.413 | 0.564 | 29.001 |
|  |  | HAPLOTYPE |  | 0.800 | 39.700 | 44.000 | 22.542 | 0.296 | 26.709 |
| EH |  | SNP | -96.07 | 0.762 | 24.202 | 24.235 | 2.505 | 0.472 | 16.102 |
|  |  | HAPLOTYPE |  | 0.749 | 20.826 | 21.311 | 3.130 | 0.125 | 15.196 |
| EHPH |  | SNP | -46.09 | 0.622 | 0.866 | 0.715 | 0.116 | 0.023 | 1.044 |
|  |  | HAPLOTYPE |  | 0.611 | 0.781 | 0.641 | 0.141 | 0.008 | 1.001 |
| FLO |  | SNP | -98.73 | 0.855 | 0.883 | 0.955 | 0.061 | 0.007 | 0.322 |
|  |  | HAPLOTYPE |  | 0.862 | 0.735 | 0.776 | 0.398 | 0.001 | 0.306 |

Pearson and Spearman correlations between GRMs exceeded 0.97 for predicted total hybrid values and parental GCA values (Supplementary Table 2). However, breeding consistency was lower at strict truncation thresholds (Fig. **1**). At a 10% truncation threshold, the proportion of hybrids selected by both approaches averaged 0.91, ranging from 0.95 for FLO to 0.87 for GY. For parental GCA values, the corresponding proportion averaged 0.85, ranging from 0.90 for FLO to 0.75 for GY. The lowest breeding consistency was for male GCA GY (0.75), indicating that 25% of the top 10% of NSS candidates differed between both GRM parameterization. (Fig. **1**). These results demonstrate reranking but do not show that either GRM provides more accurate predictions.

**Fig. 1.**
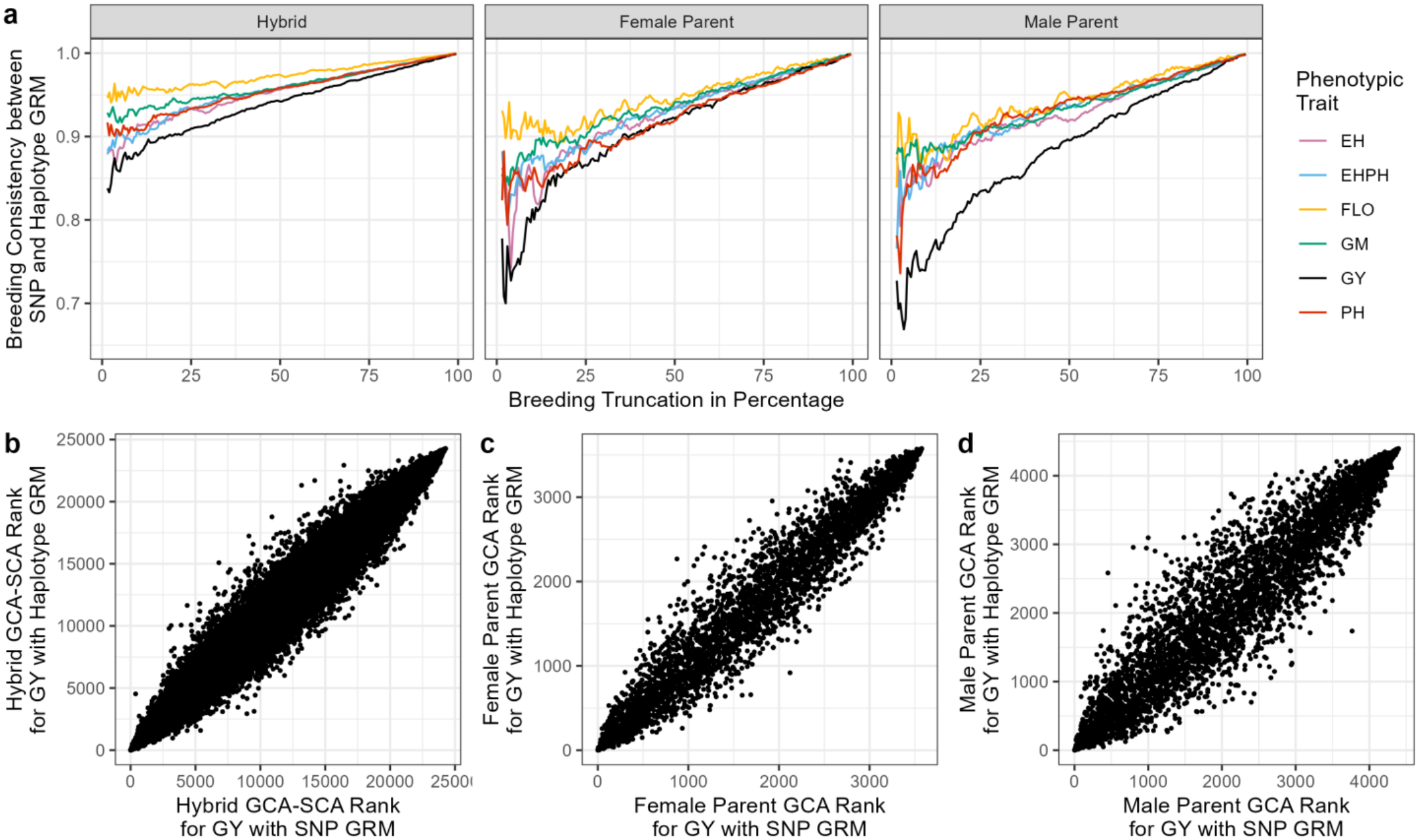
Consequences of the chosen GRM computation method on breeding consistency and genomic mixed model evaluations rankings. Subplot a) Breeding consistency between SNP and haplotype GRMs for the 6 phenotypic traits, based on the truncation percentage, according to either the total hybrid BLUP, the female parental GCA BLUP or the male parental GCA BLUP. Subplot b-d) Comparison of ranking for hybrid, female parental GCA and male parental GCA evaluations for GY.

### Marker-trait associations and estimated marker effects under SNP- and haplotype-based GRMs

GWAS results demonstrated more contrasting differences between SNP- and haplotype-based GRMs than genomic prediction models did. Correlations between marker *p*-values from the two approaches over the 16 models, averaged 0.81, ranging from 0.68 for GM to 0.87 for EHPH. Across the 6 phenotypic traits, the 2 GRM parameterizations, and the 16 fixed-effect models, Gao correction identified 752 significant fixed-effect model marker-trait associations, which correspond to 153 marker-trait associations, and involving overall, 121 unique markers. The haplotype-based GRM detected 459 fixed-effect model marker-trait associations, 108 associations and 84 markers, compared with 293 fixed-effect model marker-trait associations, 74 associations and 62 markers for the SNP-based GRM (Fig. **2**). 108 fixed-effect model marker-trait associations, 29 marker-trait associations, and 25 markers were detected by the two approaches (Supplementary Figure 2). The haplotype-based GRM yielded more detected markers for PH (haplotype: 21 vs. SNP: 4; 8 common), EH (17 vs. 11; 7 common), EHPH (9 vs. 1; 8 common), and GM (24 vs. 6; 4 common), an equal number for FLO (6 vs. 6; 1 common), and fewer for GY (2 vs. 17; 1 common) (Fig. **2**). Genomic inflation scores averaged 1.02 ± 0.055, with no value exceeding 1.22. Mean λ differed moderately but significantly between GRM methods at the 5% threshold: 1.007 ± 0.062 for SNP-based GRMs and 1.035 ± 0.042 for haplotype-based GRMs. Trait-specific differences were significant except for GY (*p* = 0.49). However, inflation was not consistently higher with the haplotype-based GRM; for GM, mean λ was 1.102 ± 0.069 with the SNP-based GRM and 1.060 ± 0.049 with the haplotype-based GRM. For PH, EH, FLO and EHPH, mean λ under the SNP-based GRM was below 1, with minimum between 0.881 and 0.944, potentially indicating overcorrection. Corresponding Q-Q plots are presented in Supplementary Figures 3 to 8.

**Fig. 2.**
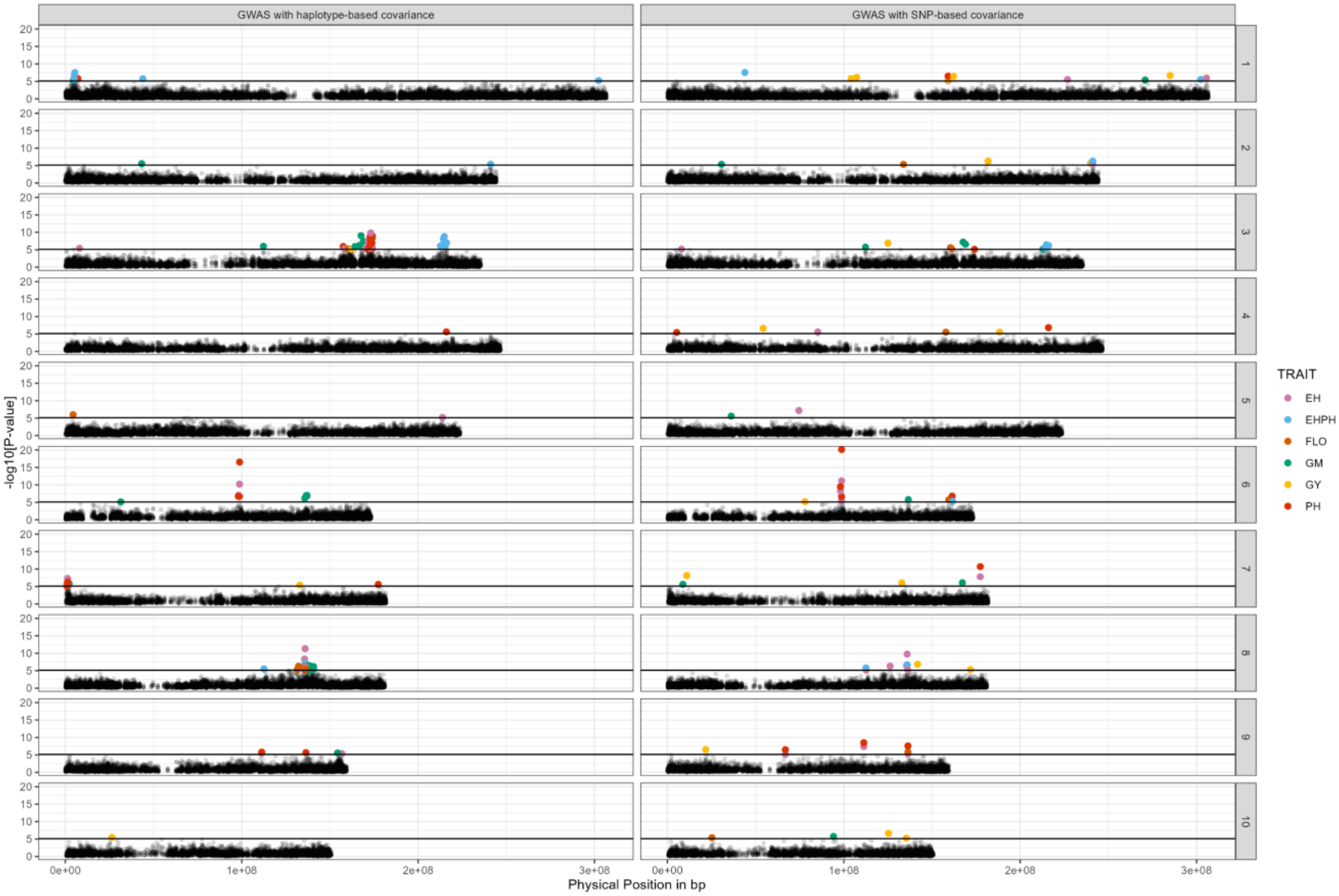
Genome-wide Association results for SNP-based (on the right) and haplotype-based GRMs (on the left) for the six traits. For each marker-trait combination, the lowest p-value of the 16 tested models is reported. X axis is the physical position in bp, and the Y axis is the -Log10 of the GWAS p-values. The black line at -Log10 = 5.12 is the Gao threshold. Markers-trait association tests below the threshold are black dots. Trait specific color palette is applied only for significant marker-trait associations above the Gao threshold.

Across all significant marker-trait associations, and both GRM approaches, single-parent associations were infrequent, with 4.8% of [F], and 6.0% of [M], relative to associations corresponding to both parental contributions ([A], 9.3%; [AD], 19.6%; [FM], 22.3%; [FMD], 38.0%). When only the association yielding the lowest *p*-value for each trait and GRM method was retained, lower-degree-of-freedom tests, particularly [A], were more frequent: 2.8% of [M], 4.8% of [F], 20.7% of [A], 22.1% of [FM], 22.8% of [FMD] and 26.9% of [AD] (Supplementary Table 3 and 4). The two GRM parameterizations produced similar proportions of single-parent associations but differed for joint models. [FMD] associations were more frequent with SNP-based than haplotype-based GRMs (31.3% vs. 19.0%), with almost no [FMD] associations retained for GY under the haplotype-based parameterization. Conversely, [AD] associations were more frequent with haplotype-based than SNP-based GRMs (33.0% vs. 20.9%). Regarding the nature of the detected associations and their corresponding codings, no clear tendencies could be observed between [A], [F], [M], or [D]. We can only highlight the low proportion of marker-trait associations showing significant dominance effects, which was detected in only 21% of marker-trait associations.

Obtained GWAS beta effect estimates were expressed relative to the reference allele, defined as the most frequent allele (coded 0), and then reoriented so that positive breeding-aligned values corresponded to the breeding objective: higher GY or lower GM, FLO, PH, EH, and EHPH. Thus, “favorable” and “unfavorable” refer to the reoriented estimated effect of the alternative allele. Overall, 47.6% of significant marker-trait associations had a favorable alternative-allele effect, ranging for trait-specific associations from 25.9% for PH, 26.7% for GY, 38.6% for EH, to 50% for FLO, 62.9% for EHPH, and 82.0% for GM (Fig. **3**). Beta effects were then reported as percentage of the trait mean, and ranged from - 3.15% to 3.19%, with mean favorable and unfavorable effects of the alternative allele of 1.20% and -1.43%, respectively. MAF averaged 28.2% for markers whose alternative allele was favorable and 22.9% for those whose alternative allele was unfavorable (Fig. **3**). This difference in beta effect depending on allelic frequencies was significant at 3.9×10^-3^. In addition, a trend between the frequency of the favorable allele and its beta effect could be observed: associations with large beta effects had frequencies closer to fixation.

**Fig. 3.**
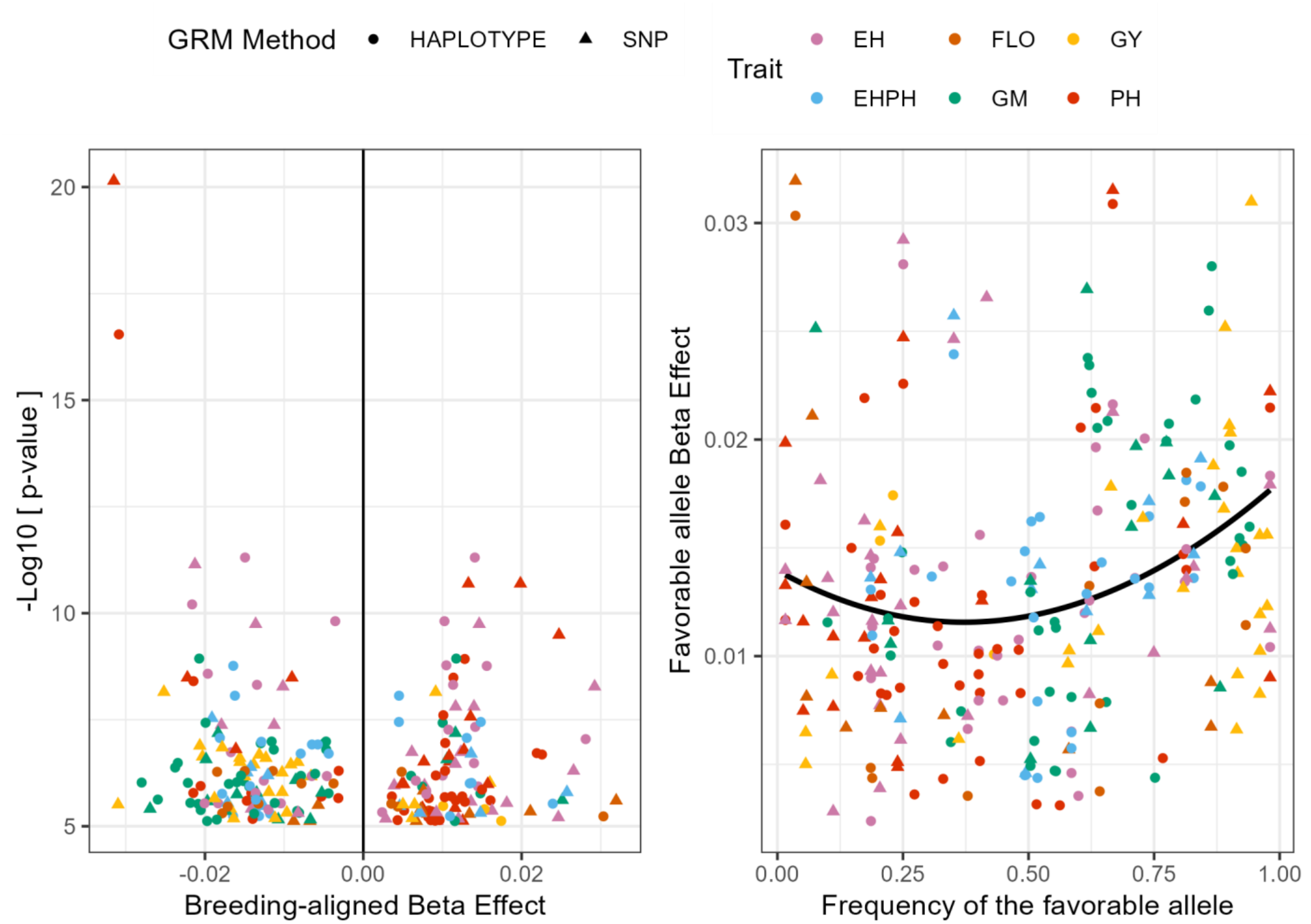
Beta effects of significant marker-trait associations and their frequency in elite germplasm. left) Scatter plot of the breeding-aligned beta effects relative to trait means according to its associated phenotypic trait and its p-value. right) Scatter plot of the favorable allele beta effects relative to the frequency of the favorable allele. In both plots, color separates the phenotypic traits, and the shape of the point separates between SNP-based and haplotype-based covariance. For the right plot, the smooth black curve was fitted using the package scam as a convex curve.

### Evolution of QTL frequencies, candidate genes and characterization of significant regions

Clustering significant markers identified 9 QTLs across the six traits: three were detected with both GRM methods, one only with the SNP-based GRM, and five with the haplotype-based GRM (Table 4). Four QTLs were trait specific, and six were associated with at least one height-related trait (EH, PH, or EHPH). Although 20 significant markers were associated with GY, none clustered within a haplotype block or colocalized with associations for another trait; therefore, no GY QTL was retained for further characterization. QTL6.1, which contained the most significant associations, is characterized below. Corresponding analyses of the remaining QTLs are provided in the Supplementary Material.

**Table 4.** Characterization of the discovered QTLs depending on the GRM method. Number of significant marker-associations per phenotypic trait in each QTL, and potential candidate genes. Overall, 9 QTLs were found across the six phenotypic traits and two GRM methods. No QTL for GY were found.

| **QTL** | **Physical Interval In Mb** | **GRM Method** | **SNP Count** | **Mean LD** | **Number of SNP** |  |  |  |  | **Possible Candidate Genes** |  |
|  |  |  |  |  | **EH** | **EHPH** | **PH** | **FLO** | **GM** | **Top** | **Other** |
|---|---|---|---|---|---|---|---|---|---|---|---|
| **Chromosome 1** |  |  |  |  |  |  |  |  |  |  |  |
| QTL1.1 | 4.54–5.41 | HAP | 4 | 0.22 | 2 | 3 |  |  | 2 | ZmTALE1 – ZmTALE2 | ZmMADS56 – ZmABI8 |
| **Chromosome 3** |  |  |  |  |  |  |  |  |  |  |  |
| QTL3.1 | 160.48–161.14 | SNP | 2 | 0.08 |  |  |  | 2 |  | ZmSPL6 | ZmHK2 – ZmMADS69 |
| QTL3.2 | 164.21–174.10 | HAP | 21 | 0.16 | 12 | 1 | 13 |  | 4 | ZmGA20ox3 | TE1 – VP1 – ZmABI31 |
| QTL3.3 | 212.69–216.12 | SNP | 5 | 0.14 |  | 4 |  |  | 1 | ZmWOX9B – ZmRUM1 | miR319a |
|  |  | HAP | 7 | 0.16 | 1 | 7 |  |  |  |  |  |
| **Chromosome 6** |  |  |  |  |  |  |  |  |  |  |  |
| QTL6.1 | 98.14–98.78 | SNP | 3 | 0.18 | 3 |  | 3 |  |  | ZmRUB1 (qPEH6) | ZmSPL14 - miR156k |
|  |  | HAP | 3 | 0.18 | 2 |  | 3 |  |  |  |  |
| QTL6.2 | 135.77–137.00 | HAP | 4 | 0.42 |  |  |  |  | 4 | ZmDGAT1.2 | ZmMADS37 |
| **Chromosome 7** |  |  |  |  |  |  |  |  |  |  |  |
| QTL7.1 | 0.84–1.30 | HAP | 6 | 0.33 | 2 |  | 6 |  |  | ZmGA2ox5 | ZmaKIN11 – ZmERF1B |
| **Chromosome 8** |  |  |  |  |  |  |  |  |  |  |  |
| QTL8.1 | 131.44–136.18 | SNP | 3 | 0.60 | 3 | 1 |  |  |  | ZmRAP2.7 | ZmTALE35 – ZmWOX2B |
|  |  | HAP | 5 | 0.41 | 3 | 2 | 1 | 5 |  |  |  |
| QTL8.2 | 138.00–140.76 | HAP | 13 | 0.45 |  |  |  |  | 13 | ZmOPR4 | AGO1 – ZmPHT4.9 – ZmGSTU12 |

QTL6.1 was detected with both GRM parameterizations and comprised 3 pleiotropic markers associated with additive dosage [A] for PH (*p*-value = 2.25 × 10^−7^ to 7.14 × 10^−21^) and EH (*p*-value = 4.32 × 10^−6^ to 7.16 × 10^−12^). This 0.64-Mb interval on chromosome 6 (98.14 – 98.78Mb) colocalized with qPEH6, also designated *Zm00001eb275020* (*ZmRUB1*). The three markers were not in LD in female parents (r2 < 0.10), whereas the latter two were in LD in male parents (r2 = 0.70). Combinations of these markers defined 18 haplotypes, of which the four most frequent (Q1 to Q4) represented 97.4% of parental genotypes. Haplotype-frequency trajectories over time differed between heterotic groups. In the NSS pool, Q1 and Q4 occurred at frequencies of 43.6% and 45.8%, respectively, in 2015. By 2024, Q1 had increased to 81.6%, whereas Q4 had decreased to 17.2%. Regarding their founder background, Q1 was represented among several founder inbreds, including WF9, B37, B73, OH43, PA91, and H93, whereas Q4 was represented by WH, VA60, and MBS847. In the SS pool, Q2 and Q3 remained at approximately 49% and 51% respectively, across years. Q2 was represented by B14, A632, A171, C103, OH40B, and MO17, and Q3 by B96, B64, MT42, H99. Hybrid frequencies reflected these parental trends. Q3-Q1 (SS-NSS) increased from 25.7% to 49.9%, whereas Q2-Q1 remained near 30%. In contrast, Q3-Q4 decreased from 19.1% to 12.8% and Q2-Q4 from 24.3% to 7.8%. These temporal frequency trends could reflect an alignment between overall breeding targets and the expected phenotypic effects of the haplotype combinations. Hybrids carrying Q3-Q1 had the highest GY, and Q2-Q1 had the second highest GY, while also having the lowest FLO. Q3-Q4 and Q2-Q4 were associated with lower GY, later FLO and higher PH (Supplementary Figure 19 to 22). Across QTLs, the hybrid haplotype combination with the highest frequency, or greatest increase over time also had the highest expected GY. In addition, although the two heterotic groups are divergent, hybrids could be homozygous at approximately one-quarter of QTLs because both parents could carry the same haplotype. These cases occurred primarily when one parental pool was monomorphic, which was also observed for approximately one-quarter of QTLs.

## DISCUSSION

In the present study, we addressed two linked questions: whether routine data from an active commercial hybrid maize program can support association mapping, and whether the conclusions depend on the genomic covariance used to control relatedness, notably using haplotype-based GRM. The dataset comprised 24,272 experimental hybrids, from the *Limagrain Field Seeds* mid-early/mid-late temperate breeding program, evaluated over ten years, a scale unusual for published maize GWAS, and closer to the operational material available to breeders than designed diversity panels. This panel provides substantial sample size, but the population also reflects the realities of selection: strong heterotic structure, unequal family sizes, repeated testers, changing allele frequencies, and prior pre-selection with GS. In our results, SNP- and haplotype-based GRMs produced different variance decomposition, notably for non-additive components, elite-candidate ranking, and marker-trait associations, thus demonstrating that covariance computation is not a neutral technical choice for both GS and GWAS. At the same time, the detection of associations in literature-supported flowering-, moisture-, and height-related regions may highlight that operational breeding material can reveal biologically coherent QTL despite these constraints.

### Germplasm relatedness and application of haplotypes for the construction of GRMs

Accurate characterization of genetic relatedness and population stratification is essential for breeding-program organization, diversity monitoring, as well as for the mixed models used for genomic prediction and marker-trait association studies (Yu et al. 2009). Additive parental GRMs and the resulting additive-by-additive epistatic kernels were highly concordant between SNP and haplotype parameterizations. LD-defined haploblocks therefore preserved most of the realized additive covariance, which was also captured by dense marker panels. This result is consistent with theoretical expectations that SNP-based GRMs are suitable approximate estimators of the realized genomic relationships, at high marker density (VanRaden 2008; Hayes et al. 2009; Yang et al. 2010). Haplotype-based additive GRMs values nevertheless showed lower variance and compressed extreme coefficients, suggesting that aggregation within LD blocks reduces redundancy among tightly linked SNPs, and attenuates local sampling noise from rare variants. Comparable eigenvalue spectra and inertia of the leading eigenvectors further indicated that broad population stratification was stable between methods.

In contrast, dominance GRMs were substantially less concordant as shown by lower correlation, weaker Procrustes alignment, lower RV coefficients, and altered eigenvalue distributions. This divergence is expected because covariance is sensitive to allele-frequency parameterization and genotype coding (Vitezica et al. 2013; Vitezica et al. 2017). In our study, we used the hybrid kinship matrices, developed by González-Diéguez et al. (2021). This approach decomposes SCA into orthogonal dominance and additive-additive across-groups epistasis, which were confounded in previous pedigree-based models. Extending this framework to multi-allelic haplotypes changes both scale and interpretation: haploblocks encode compound allelic states, may absorb short-range within-block interactions, and define heterozygosity at the block rather than individual-SNP level (Da 2015; Jiang et al. 2018). Haplotype-based dominance may therefore capture, within a block, jointly structured dominance relationships that SNP matrices miss. However, its greater variance and more extreme coefficients also indicate sensitivity to rare haplotype combinations, which may generate spurious extreme kinship values. The greater inertia of the first dominance eigenvector is compatible with increased sensitivity to local heterozygosity and fine-scale structure, but does not by itself demonstrate improved biological resolution. This could also imply that SNP-based dominance matrices fail to capture the complex interaction of alleles (Mackay 2014; Jiang et al. 2017). Altogether, haplotype aggregation preserved additive relatedness but substantially reshaped non-additive covariance and its interpretation.

### Dominance variance, hybrid breeding schemes and consequences of haplotype-informed GRMs on GS

Across phenotypic traits, additive parental components were highly comparable between SNP- and haplotype-based GRMs, indicating that the two parameterizations yielded similar estimates of additive relationships (VanRaden 2008; Hayes et al. 2009; Yang et al. 2010). Under haplotype encoding, parental GCA variances were slightly compressed, whereas model log-likelihood improved for most traits, consistent with LD blocks collapsing redundant marker information and reducing over-weighting from SNPs in strong LD, rather than introducing novel structural dimensions. Similar conclusions were drawn in livestock and crop studies, where haplotypes improved the correlation with true genetic values (Calus et al. 2008; Hickey et al. 2013; Cuyabano et al. 2014; Cuyabano et al. 2015a). On the other hand, the primary and most consistent effect of haplotype-informed GRMs was a systematic reduction of estimated dominance variance with a proportional increase in additive-by-additive epistatic variance, which accounted for 96.46% of interaction compared to 87.84% with SNPs. This supports the hypothesis that multi-allelic LD blocks absorb short-range intra-block interactions, re-parameterizing part of the dominance signal as higher-order local epistatic components, whereas SNP-based dominance may misattribute it to noisy dominance deviations (Jiang et al. 2018). In structured hybrid populations, where heterotic divergence organizes much of the covariance, single-SNP dominance may partly reflect multi-locus configurations segregating between groups. Haplotype-based GRMs may capture these configurations more explicitly and mitigate “phantom epistasis” arising from incomplete LD between markers and QTL (Wood et al. 2014; de los Campos et al. 2019; González-Diéguez et al. 2021; Weber et al. 2023).

Hybrid breeding schemes rely heavily on parental GCA for cross predictability, whereas SCA is harder to decompose and estimate. In our dataset, interaction variance was overwhelmingly dominated by additive-by-additive epistasis, with marginal or non-existent dominance. This result departs from classical expectations that attribute SCA largely to within-locus dominance deviations (Sprague and Tatum 1942). It is, however, consistent with theoretical expectations for the hybrid cross of heavily structured divergent inbred populations, in which, strong between-group differentiation and hybrid-level LD generate interactions among loci with different allele frequencies between groups (Technow et al. 2014; Vitezica et al. 2017; González-Diéguez et al. 2021). In a strongly structured heterotic population, inbreeding depression does not contribute and genomic regions involved in inbreeding depression can be close to fixation within each heterotic group while remaining highly differentiated between groups (Kadoumi et al. 2025). Under such conditions, the genetic value of an F1 hybrid then depends not only on the allelic state at individual loci (e.g. dominance), but also on allele combinations across multiple differentiated loci. When these loci act primarily additively within groups, their joint segregation generate systematic covariance among parental genotypes, represented in the genomic mixed model by the additive-by-additive GRM, constructed as the Hadamard cross-product of parental additive GRM (Vitezica et al. 2017; González-Diéguez et al. 2021).

Consequently, SCA (i.e., the deviation of expected hybrid performance from the sum of parental GCAs) may reflect the joint effect of allele-frequency divergence across interacting loci rather than simple heterozygous complementation. Additive-by-additive epistatic covariance can therefore contribute substantially to SCA variation. Haplotype encoding further shifted variance toward additive-by-additive epistasis, possibly because multi-allelic haplotypes reduce dominance-like noise within blocks, and re-parameterize it as additive-by-additive interactions between heterotic groups.

From a breeding perspective, the main observed consequence was elite candidate reranking. Although correlations between predicted values were high, breeding consistency among the top 10% of parental candidates averaged 0.84, and nearly 25% of top male GCA candidates for GY differed between GRMs methods. Under strict truncation selection, such reranking could alter selection decisions, and consequently may impact genetic gain and diversity trajectories. While empirical maize studies have reported improved selection coincidence with haplotype-based models, particularly for traits influenced by dominance and local epistasis, the present study did not evaluate prediction accuracy (Schrag et al. 2007; Matias et al. 2017). Therefore, higher likelihood or lower residual variance should not be taken as evidence that haplotype-based GRMs are superior for prediction; independent or forward-in-time cross-validations are needed to confirm observed literature results. The unbalanced mating design, strong family effects, limited numbers of hybrids per parent, reliance on few testers, and a low effective population size may also warrant caution, as it could confound GCA and SCA. These features can reduce model orthogonality, make GCA reference-dependent, and skew allele frequencies with non-independence among loci. Consequently, as additive-by-additive epistasis contributes to family-level covariance in our dataset, it may absorb GCA information, and confound parental and epistatic effects, potentially inflating the estimated epistatic variance. Haplotype-informed GRMs thus did not clearly redefine additive relatedness but reshaped the geometry of non-additive covariance. By providing an alternative representation of genomic variance, which may capture local epistatic interactions and be closer to identity-by-descent, they appear to modify the granularity of heterotic grouping and modify elite-candidates ranking. Their value therefore lies more in providing a complementary representation of dominance and epistasis that can change candidate rankings, with tangible consequences for hybrids breeding decisions. Computational load, sensitivity to rare haplotypes, risk of phasing errors, and hyperparameter choices in haploblock construction remain challenges, but the potential to unlock “hidden” genetic signals and refine selection rankings makes haplotype-informed models a relevant tool for modern hybrid breeding (Lorenz et al. 2010; Hickey et al. 2013; Cuyabano et al. 2014; Matias et al. 2017; Weber et al. 2023). These results reinforce that haplotypes should be viewed as a complementary covariance representation and sensitivity analysis, rather than a replacement for routine SNP-based GRMs in genomic mixed models

### Marker-trait associations and consequence of population stratification correction on marker detection

Differences between covariance parameterizations were most pronounced in GWAS. This is expected because a focal SNP is tested against the residual variation left after the GRM has absorbed genome-wide relatedness, family structure, and heterotic-group differentiation. Even modest changes in that covariance can therefore move a locus above or below the significance threshold. Haplotype-based GRMs detected more significant markers overall (84 unique markers against 62 with SNP-based GRM), particularly for PH, EH and GM, whereas GY showed the opposite pattern. This difference in detected markers is consistent with previous reports that haplotypes can increase power when multiple causal variants reside within LD blocks or when rare variants contributing to trait architecture are embedded within multi-allelic segments (Zondervan and Cardon 2004). By aggregating marker dependence and better tracking potential identity-by-descent segments, haplotypes modify the background covariance in mixed models and thereby the landscape of association signals. These modifications could happen through better consideration of residual population structure, local kinship, and strong family structure (e.g., full-sib families) (Liu et al. 2020). They may also enhance signal detection and reduce type I error by reducing dimensionality and accounting for marker dependence (Lorenz et al. 2010), although performance remains trait- and architecture-dependent, as also emphasized by Hess et al. (2017) and Weber et al. (2023). In our study, GY was an outlier. These contrasting results may be consistent with its highly polygenic and complex nature, which integrates numerous components traits (e.g., thousands kernel weight, number of kernels per cob, number of cobs per plant, early vigor, biotic and abiotic stress resistance).However, the lack of significant markers could also reflect a statistical attenuation due to covariance over-correction of population structure, as suggested by the Q-Q plots.

Regarding genotypic coding and joint modelling of marker effects, no single genotypic coding was uniformly optimal as each targets a different component of the genetic signal, with a different trade-off between statistical power and model complexity. Effects associated with one-degree-of-freedom offered parsimonious single-regression coefficients: parental codings [F] and [M] assess heterotic group-specific allele substitution effects, and [A] tests the average additive effect in the reconstructed hybrid profiles. In contrast, tests of joint effects such as [AD], [FM] and [FMD] make it possible to account for parental pool differentiation and non-additive effects, but at the cost of extra degrees of freedom and reduced power when the true signal is primarily additive, and similar in both parental pools. This trade-off was apparent in our results and consistent with heterogeneous quantitative genetic architecture across the traits studied. Among all significant tests, joint models were predominant, with [FMD], [FM], and [AD] accounting for 38.0%, 22.3%, and 19.6%, respectively. However, when only the lowest *p*-value per marker-trait-GRM combination was retained, the contribution of the additive [A] coding rose from 9.3% to 20.7%, [AD] and [FM] remained similarly represented, and [FMD] decreased to 22.8%. Complex codings can thus reveal additional components of marker effects without systematically yielding stronger statistical evidence than simpler tests. Additive effects thus remain statistically competitive, even under a high-drift high-selection regime, in which loci with large or moderate-effect, mostly additive, are expected to be fixed in the breeding program (Kadoumi et al. 2025). In addition, the most significant effect should not be equated with the underlying mode of action, as it reflects both the genetic architecture and the penalty for the number of fitted parameters, and is affected by genetic structure, LD, phenotyping method, and allele frequencies per coding. Nevertheless, the high proportion of [AD] and [FMD] among the lowest *p*-values (26.9% and 22.8%, respectively) may be interpreted as evidence of dominance at specific loci in temperate hybrid maize. Importantly, the preferred coding also depended on the GRM used for population-structure correction. Relative to SNP-based GRMs, haplotype-based GRMs increased [AD] associations from 20.9% to 33.0%, and decreased [FMD] associations from 31.3% to 19.0%, with the strongest contrast for GY. One possible interpretation is that haplotype-informed covariances captured a greater proportion of heterotic-group and fine-scale family structure, leaving less of it in the focal-marker test, notably in a dataset with strong LD and tester effects. This would reduce parental group-specific effects, and favor hybrid-level additive-dominance joint modelling. The parental group-specific effects detected with the SNP-based correction may therefore partly reflect an incomplete population-structure correction rather than true biological asymmetry of QTL effects between the parental groups.

Beyond these results, and despite its utility for identifying major-effect associations, single-locus GWAS provides an incomplete characterization of polygenic architecture, such as GY, because individually tested markers may explain too little variance to reach genome-wide significance, even when their aggregate contribution is substantial (Nagamine et al. 2012; Caballero et al. 2015). Standard main-effect scans estimate marginal marker associations without explicitly resolving epistatic or marker-by-environment interactions, while testing markers individually can miss regional signals contributed by multiple variants (Mackay et al. 2009; Nagamine et al. 2012; Saïdou et al. 2014; Jiang et al. 2017). Conservative multiple-testing correction thresholds can further reduce power, although the magnitude of this loss depends on the association model and trait architecture (Kaler and Purcell 2019; Kaler et al. 2020). It is additionally constrained by sample size, allele frequency, effect size, marker coverage, marker-QTL local LD, which jointly determines power and mapping resolution (Lorenz et al. 2010; Saïdou et al. 2014). In this regard, multi-locus alternatives, including MLMM and FarmCPU, may improve sensitivity for polygenic architecture by conditioning marker tests on other associated loci, although their performance is context-dependent (Segura et al. 2012; Liu et al. 2016). Regional heritability mapping offers a complementary approach: it fits a regional genomic relationship matrix alongside a genome-wide relationship matrix and tests the regional variance component, potentially detecting regions containing multiple variants whose individual associations remain below the significance threshold (Nagamine et al. 2012). Its implementation using haplotype-based regional relationship matrices provides a methodological precedent for extending the haplotype-based GRM analysis used here to regional mapping (Oppong et al. 2022).

### Grain yield as primary selection target and aftermaths of widespread GS application

Grain yield remains the main selection target of commercial maize hybrid breeding. It integrates the cumulative effects of many physiological, developmental, and interactional (e.g., environmental-response) components. In U.S. elite germplasm, historical estimates of annual genetic gain, since the 1920s has remained approximately linear, averaging 70 to 110 kg/ha/year, with stronger responses under high planting density, and with the development of modern GS (Duvick et al. 2003; DeBruin et al. 2017). North American and European studies reported comparable trajectories, with positive genetic gain for grain yield, yield per plant, and kernel number per m^2^, along reduced lodging, shorter anthesis-silking interval, improved stay-green, and stable grain composition (Tollenaar 1989; Duvick et al. 2003; Assefa et al. 2017; Mueller et al. 2019; Cooper et al. 2020; Welcker et al. 2022; King et al. 2024). Corporate breeding analyses likewise confirm yield as the dominant economic and biological selection axis, with consistent positive genetic gain, despite reductions in PH, and stabilization of GM (Brandariz and Butruille 2024). Despite this collective prioritization and the detection of 20 significant marker-trait associations for GY, marker clustering failed to define robust QTL for GY. This lack of exploitable clustered genetic signal, within elite breeding germplasm, contrasts with the abundance of significant literature-supported signals for the other traits. Several detected QTL colocalized (e.g., QTL6.1 with qPEH6, QTL8.1 with ZmRAP2.7) with previously reported loci or candidate genes associated with plant architecture, flowering, and grain moisture, lending biological plausibility to these associations. Detailed candidate-gene interpretations are provided in Supplementary Material. The diffuse GY signal and absence of robust QTL clusters is compatible with an expected strong polygenic architecture involving numerous contributing loci and shared genetic determinants among yield components. However, limited detection power and loss of sensitivity associated with population-structure and kinship adjustment remain alternative explanations. Importantly, candidates entering field trials have already undergone genomic-selection preselection. This truncation may restrict the genetic variation represented among evaluated candidates, while repeated genomic truncation selection can cause loss or fixation of large-effect QTL alleles (Jannink 2010; Vanavermaete et al. 2020). Truncation-selection theory further shows that preselection can alter allele frequencies and reduce marker contrasts, potentially limiting QTL-detection power (Melchinger et al. 2012).Nevertheless, at the detected QTL, hybrid haplotype combinations that increased in frequency or predominated in 2024 generally had the highest average GY, a pattern consistent with strong directional selection. Although QTLs were not directly used as fixed selection targets, these trajectories are consistent with genomic selection shifting allele combinations toward higher-yielding backgrounds, putting yield as the ultimate integrative phenotype. However, they remain observational and do not establish causal effects of the haplotypes on yield.

## CONCLUSION

We provide a large-scale demonstration that GWAS can recover biologically coherent associations directly from material used in an elite commercial maize breeding program. Across 24,272 hybrids, associations for plant architecture, flowering time, and grain moisture were relevant to modern breeding objectives, whereas more diffuse grain-yield signals were consistent with a highly polygenic architecture. Prior genomic selection may also have contributed to this pattern, although its contribution was not established. Comparing SNP- and haplotype-based GRMs showed that the representation of genetic covariance affected both genomic prediction and association inference. Relative to conventional biallelic SNP-based GRMs, haplotype-informed GRMs improved model likelihood, shifted the estimated partitioning of non-additive variance from dominance toward additive-by-additive epistasis, altered elite-candidate rankings, and identified additional marker-trait associations for several traits. With the same focal SNPs and testing procedure, the GWAS differences isolate the effects of modelling background relatedness using haplotypes. Haplotype-informed GRMs should therefore be considered as complementary sensitivity analysis for GS and GWAS, rather than an automatically superior replacement for SNP-based GRMs. Agreement across parameterizations identifies conclusions that are robust to the covariances models evaluated here, whereas discrepancies highlight associations and candidate-selection decisions that require further scrutiny and warrant independent validations.

## Abbreviations

(BLUP): best linear unbiased prediction
(EH): ear height
(EHPH): ear heigh-plant height ratio
(FLO): female flowering
(GCA): general combining ability
(GM): grain moisture
(GRM): genomic relationship matrix
(GS): genomic selection
(GWAS): genome-wide association study
(GY): grain yield
(LD): linkage disequilibrium
(NSS): non-Stiff Stalk
(PH): plant height
(QTL): quantitative trait locus
(SCA): specific combining ability
(SNP): single nucleotide polymorphism
(SS): Stiff Stalk

## ACKNOWLEDGEMENTS

This study and the global research project were funded by *Limagrain Europe* and the *Agence Nationale de la Recherche et de la Technologie* (ANRT) [CIFRE Grant N°2023/1777] for **Romain Kadoumi**. The authors would like to thank *Limagrain Field Seeds* for providing phenotypic and molecular data, as well as the computation infrastructure. The author **Romain Kadoumi** thanks everyone involved in the proofreading of this manuscript and the discussions around this project. We thank the members of the French INRAE-CIRAD “R2D2” network for helpful discussions on innovative genomic selection methods and their applications for breeding programs.

## CONFLICT OF INTEREST

Authors **Alain Charcosset** and **Laurence Moreau** declare no conflict of interests. Authors **Romain Kadoumi, Nicolas Heslot, Fabienne Henriot, Mathilde Berton, Alain Murigneux** are employed by *Limagrain Europe*. This research was funded by *Limagrain Field Seeds* and the ANRT [CIFRE Grant N°2023/1777] for **Romain Kadoumi**.

## SUPPLEMENTARY MATERIAL

Supplementary Methods (Fixed-effect parameterization of GWAS models), Supplementary Information (Results – QTLs Descriptions), Supplementary Information (Discussion – Biological interpretation of detected QTLs), Supplementary Tables S1-S4, and Supplementary Figures S1-S32 are available online.

## AI DECLARATION STATEMENT

During the preparation, we disclose the usage of OpenAI ChatGPT (GPT-5.6 and GPT-6.1) and Anthropic Claude (Sonnet 5.5) models to assist with code development and English editing. All AI-generated code and text were manually verified and edited, and the authors take full responsibility for the accuracy and integrity of the contents.

## AUTHOR CONTRIBUTION STATEMENT

**Romain Kadoumi**: Conceptualization; Data curation; Formal analysis; Investigation; Methodology; Software; Validation; Visualization; Writing – original draft; Writing – review & editing; **Nicolas Heslot**: Conceptualization; Resources; Methodology; Project administration; Funding acquisition; Supervision; Validation; Writing – review & editing; **Fabienne Henriot**: Conceptualization; Methodology; Funding acquisition; Supervision; Validation; Writing – review & editing; **Alain Murigneux**: Conceptualization; Supervision; Writing – review & editing; **Mathilde Berton**: Conceptualization; Methodology; Funding acquisition; Supervision; Validation; Writing – review & editing; **Laurence Moreau**: Conceptualization; Methodology; Funding acquisition; Supervision; Validation; Writing – review & editing; A**lain Charcosset**: Conceptualization; Methodology; Funding acquisition; Project administration; Supervision; Validation; Writing – review & editing

## DATA AVAILABILITY STATEMENT

The data analyzed in this study is the core of an active private maize breeding program of *Limagrain Field Seeds* and is composed of elite inbreds, testers, experimental selection lines, and potential new commercial hybrids for its temperate mid-early to mid-late maturity. As such, phenotypic and genotypic information are confidential and protected as intellectual property or as trade secrets. Consequently, all datasets are not publicly available. R code can be made available upon reasonable request.

