## Supplementary Material for "Haplotype-based relationships for genomic selection and association mapping: a case study in a commercial hybrid maize breeding program"

**This file contains:**

Supplementary Methods – Fixed-effect parameterization of GWAS models
Supplementary Information – QTLs Descriptions
Supplementary Information – Biological interpretation of detected QTLs
Supplementary Table Legends
Supplementary Table
Supplementary Figure Legends
Supplementary Figures

### SUPPLEMENTARY METHODS – FIXED-EFFECT PARAMETERIZATION OF GWAS MODELS

For each marker, the reference allele was designated as the most frequent one in the global inbred population. Changing the reference allele changes the sign of some estimated effects but does not affect the corresponding joint Wald tests. At the parental level, the alleles transmitted by the female and male parents were modelled separately. For hybrid $i$, parental covariates were defined as:

$$x_{F,i} = g_{F,i} \text{ and } x_{M,i} = g_{M,i},$$

where $g_{F,i}, g_{M,i} \in \{0, 1\}$ indicate the alternative allele carried by the female and male parent, respectively. At the hybrid level, the marker genotype was decomposed into additive and dominance components. For hybrid $i$, the additive covariate was defined as:

$$x_{A,i} = g_{F,i} + g_{M,i},$$

where $g_{F,i}$ and $g_{M,i}$ indicate the alternative allele inherited from the female and male parent, respectively, and take values 0 or 1. Thus, $x_{A,i} \in \{0, 1, 2\}$ corresponds to the number of alternative alleles carried by the hybrid. The dominance covariate was defined as:

$$x_{D,i} = \mathbb{1}\left(g_{F,i} \neq g_{M,i}\right),$$

where $\mathbb{1}(\cdot)$ is the indicator function. Consequently, $x_{D,i} = 1$ for heterozygous hybrids and $x_{D,i} = 0$ for homozygous hybrids.

***Supplementary Methods Table Fixed-effect parameterizations and Wald tests used for single-marker analyses.*** *The table summarizes the marker terms included in each model, the null hypotheses tested, and the corresponding degrees of freedom (df). At the hybrid level, $x_A$ and $x_D$ denote the additive and dominance covariates, respectively. At the parental level, $x_F$ and $x_M$ denote the allele codings of the female and male parents, respectively, while $x_D$ represents the hybrid-specific deviation. In the test notation, terms preceding brackets indicate the genetic effect or combination of effects being tested, whereas terms within brackets indicate the full model in which the test is performed. For example, $A[AD]$ tests the additive effect while accounting for dominance. Conditional effects are indicated after the vertical bar in the null hypothesis. The parameters $\beta_A$, $\beta_D$, $\beta_F$, and $\beta_M$ denote the regression coefficients associated with $x_A$, $x_D$, $x_F$, and $x_M$, respectively. All hypotheses were evaluated using Wald $F$-tests.*

| Parameterization | Test | Marker terms fitted | Null hypothesis | Degree-of-freedom |
| --- | --- | --- | --- | --- |
| Hybrid | A | $x_A$ | $\beta_A = 0$ | 1 |
| | AD | $x_A, x_D$ | $\beta_A = \beta_D = 0$ | 2 |
| | A [AD] | $x_A, x_D$ | $\beta_A = 0 \mid \beta_D$ | 1 |
| | D [AD] | $x_A, x_D$ | $\beta_D = 0 \mid \beta_A$ | 1 |
| Parental | F | $x_F$ | $\beta_F = 0$ | 1 |
| | M | $x_M$ | $\beta_M = 0$ | 1 |
| | FM | $x_F, x_M$ | $\beta_F = \beta_M = 0$ | 2 |
| | F [FM] | $x_F, x_M$ | $\beta_F = 0 \mid \beta_M$ | 1 |
| | M [FM] | $x_F, x_M$ | $\beta_M = 0 \mid \beta_F$ | 1 |
| | FMD | $x_F, x_M, x_D$ | $\beta_F = \beta_M = \beta_D = 0$ | 3 |
| | F [FMD] | $x_F, x_M, x_D$ | $\beta_F = 0 \mid \beta_M, \beta_D$ | 1 |
| | M [FMD] | $x_F, x_M, x_D$ | $\beta_M = 0 \mid \beta_F, \beta_D$ | 1 |
| | D [FMD] | $x_F, x_M, x_D$ | $\beta_D = 0 \mid \beta_F, \beta_M$ | 1 |
| | FM [FMD] | $x_F, x_M, x_D$ | $\beta_F = \beta_M = 0 \mid \beta_D$ | 2 |
| | FD [FMD] | $x_F, x_M, x_D$ | $\beta_F = \beta_D = 0 \mid \beta_M$ | 2 |
| | MD [FMD] | $x_F, x_M, x_D$ | $\beta_M = \beta_D = 0 \mid \beta_F$ | 2 |

### SUPPLEMENTARY INFORMATION – QTLS DESCRIPTIONS

Below, we present a deep characterization of the available haplotypes within each QTL, the genetic backgrounds and key public inbred lines carrying them, their evolution in the hybrid breeding program from 2018 to 2024, and their recorded effects on all 6 phenotypic traits. Graphical representations of these results can be found in Supplementary Figures 9 to 32.

Regarding QTL1.1, it encompasses 4 unique SNPs on chromosome 1, including 2 pleiotropic markers for EH, EHPH and GM. According to the literature, the most concurring candidate genes are Zm00001eb001720- Zm00001eb001770 *(ZmTALE1-ZmTALE2)*, with also Zm00001eb001670 (*ZmMADS56)* and Zm00001eb001550 (*ZmABI8)* as additional potential candidates. Characterization of available haplotypes for this 4-marker long QTL highlighted clear separation between male and female heterotic groups. In the SS pool, the most frequent haplotype Q2, carried by B37, B73 or LH1, increased from 44.4% to 83.3% in 10 years, while Q5 (CMV3, CM105, LH145) decreased from 47.6% to 8%. An additional rare haplotype, Q4 (OH43, MT42, PA91), remained relatively stable, ranging around 8%. In the NSS pool, two haplotypes, Q1 (LH82, MBS847) and Q3 (WF9, A171), are available, with similar frequency in 2024. Consequently, two major combinations can be found Q2-Q1, which increased from 9.1% to 44.6%, and Q2-Q3, which increased from 13.6% to 29.5%. Boxplots analysis and Tukey HSD test for each haplotype and combination demonstrated that carrying the female Q2 had the significantly highest GY, GM and FLO, while also having the significantly lowest EH, EHPH and PH. On the NSS side, phenotypic differences between Q3 and Q1 were only significant for plant architecture traits (i.e., EH, EHPH, PH). As such, Q2-Q1 and Q2-Q3 had the highest GY and GM of the 6 potential combinations (Supplementary Figure 9 and 10).

QTL3.1, the smallest QTL and only found solely with SNP-based GRMs, was only found significant for FLO. This region on chromosome 3 involves a known flowering gene: Zm00001eb143080 (i.e., *ZmMADS69*, *VGT3*). Yet, as the closest markers surrounding this gene were either not found significant, or monomorphic, it appears that Zm00001eb143110 (*ZmSPL6)*, and Zm00001eb143050 (*ZmHK2)* could be potential candidate genes. Analysis of the bi-loci haplotype in both heterotic groups demonstrated no available diversity in SS, with only Q1 found present, and very low diversity in NSS, with Q1 ranging between 92.1% to 93.6%, and Q2, carried by B96, MT42 and VA60, remaining between 7.9% and 6.4%. Therefore, the “inbred combination” Q1-Q1 is the most present in the hybrid population, even though it has the significantly lowest average value for all phenotypic traits, including yield (Supplementary Figure 11 and 12).

On the contrary, QLT3.2 was the largest QTL, with 21 unique markers, ranging close to 10Mb on chromosome 3. It was mainly discovered thanks to PH and EH association results, with 13 and 12 significant associations respectively. The top candidate gene is Zm00001eb145600 *(ZmGA20ox3),* a gibberellin oxidase gene, known to produce semidwarf phenotypes, with also Zm00001eb144270 (*ZmABI31)*, Zm00001eb143690 (VP1) and Zm00001eb144140 (TE1), as potential additional candidates. While the expected available haplotype diversity would appear large, related to the high number of markers, NSS inbreds carried a single monomorphic haplotype (Q1). SS inbreds were characterized by 3 available haplotypes: Q2 (B14, B64, A632, CM105), which decreased in frequency from 52.5% to 33.9%, Q3 which went from 20.8% to 45.1%, and Q7, which remained relatively stable from 26.7% to 21.1%. At the hybrid level, two main combinations can be found Q2-Q1 at 37% and Q3-Q1 at 51%. Regarding phenotypic values, Q3-Q1 was the optimal cross with significantly higher GY, lower GM, FLO and PH (Supplementary Figure 13 and 14).

For QTL3.3, while both GRM methods had a different number of unique markers, it kept a similar origin, with a main association to EHPH, and similar potential candidate genes: zma-MIR319a, Zm00001eb156910 (*ZmRUM1*) and Zm00001eb157360 (*ZmWOX9B*). In both methods, NSS inbreds are monomorphic for Q1(B37, B73, MBS847), and SS inbreds are divided between 3 haplotypes: Q3 (B14, A632, B84, B64, OH07B), Q2 (OH51A) and Q4 (noted in the previous paragraph as Q7), which is not found in public germplasm. Regarding hybrid profiles, analysis of their phenotypic effects does not highlight a selection toward high-yielding combination, but toward lower flowering and lower moisture (Supplementary Figure 15 to 18)

Regarding QTL6.1, which was discovered with both GRM methods in a similar manner, with 3 unique pleiotropic markers, associated with both PH and EH. This segment of 0.6Mb on chromosome 6 had the SNPs with the lowest p-values in the dataset and co-localize with Zm00001eb275020 (*ZmRUB1*). In the NSS pool, a clear shift in haplotype frequency can be demonstrated with a sharp increase in Q1 (B37, B73, OH43, PA91), from 48.8% to 81.6%, and a sharp proportional decrease of Q4 (MBS847) from 51.2% to 18.4%. For SS inbreds, no clear majority can be determined with Q2 (OH40B, A632, B14, C103, MO17, A171) and Q3 (B96, MT42, B64) both sharing 49% and 51% respectively. In hybrid population, three trends can be found, which could be correlated with their expected phenotypic effects. An increase in frequency, from 25.7% to 49.4%, for Q3-Q1, which has significantly the highest grain yield. A stable evolution around 30% for Q2-Q1, with the second-best GY and a significant smaller plant architecture. Lastly, an elimination of Q3-Q4 (19.1% to 12.8%) and Q2-Q4 (24.3% to 7.8%), which encode for lower GY, and high FLO and plant architecture (Supplementary Figure 19 to 22).

Associated only with grain moisture, QTL6.2 is a 4-marker long QTL that co-localizes with Zm00001eb284200 (*ZmDGAT1-2*). Compared to other QTLs, it displayed relatively high haplotypic diversity. For SS inbreds, four haplotypes were available, with a recent majority of Q4 (B14, B96, OH51A), which went from 29.7% to 51.1%, and replaced Q2 (A171, A632, MBS847, CM105), that decreased from 50.0% to 36.8% in 10 years. Two additional rare haplotypes, with decreasing frequencies, can be found: Q3 (B37, B73, WF9, MO17, PA91) and Q5 (C102, VA35). On the NSS side, inbreds carry in the high majority the haplotype Q1 (OH43, C103, VA59, B84) that increased from 49% to 69.3%. Proportionally to this increase, the haplotype Q2, which can also be found in the SS inbreds, decreased from 44.4% to 16.2%. On the hybrid level, two combinations demonstrated increased frequency: Q4-Q1, from 15% to 43.3%, and Q2-Q1, from 20.8% to 32.1%. In this dataset, Q4-Q1 has the significantly highest yield with a small, not maximal, decrease in plant architecture. It has, however, higher flowering and moisture (Supplementary Figure 23 and 24).

QTL7.1 is a segment of 0.4Mb on the starting telomere of chromosome 7, with 6 unique significant SNPs for mainly PH, with 2 markers being pleiotropic for EH. The top candidate gene is, similar to QTL3.2, a gibberellin oxidase: Zm00001eb298190 (*ZmGA2ox5*). Compared to other QTLs, it exhibits large overlap between SS and NSS, with both carrying Q1 and Q2. In SS, Q1 (B37, MO17, MBS847) reached the highest frequency with 75.8% of inbreds in 2024, from 42.1% in 2015. This increase in Q1 was proportional to the decrease of Q2 (B73, A171), which went from 49.6% to 7.8% in 10 years. A rarer haplotype can also be noted in the SS: Q3 which increased from 8.3% to 16.5%. For the NSS pool, inbreds are almost equivalently split between Q1 and Q2. Consequently, 6 hybrid combinations can be recorded, with the two frequent being Q1-Q1 (21.5% to 45.7%), followed by Q1-Q2 (15.4% to 20.5%). These two combinations are both significantly linked with superior GY and lower overall plant architecture (Supplementary Figure 25 and 26).

Similarly to QTL3.3, QTL8.1, was discovered with both GRM methods. However, their main association differs. For the haplotype-based method, the main trait is FLO, followed by EH, while for the SNP one, the main trait is EH, without any association to FLO. Yet, they have the same potential candidate gene: Zm00001eb355240 (*ZmRAP2.7*). Regarding the haplotype frequencies, NSS inbreds displayed three available haplotypes, with the main one, Q1 (B14, B37, B73, OH43, MBS847), ranging between 45.8% to 59.2%. This increase in Q1 is linked to the equivalent decrease of Q2 (WF9, A171, A116, A619), from 53% to 24.8%. In addition, in recent years, a haplotype rose from 1.2% to 16%: Q5 (AIR24, PA91). In the SS pool, and for the method with the longest haplotype length (i.e., haplotype GRM), Q1 can also be overwhelmingly observed, ranging from 73.1% to 82.5%. Two additional haplotypes can be found: Q3 (OH40B, A632, W9), ranging from 6% to 1.4%, and Q4 (C103, W401, CMV3, LH145), ranging from 20.9% to 16.2%. Regarding hybrid profiles, current highest frequency haplotype combination (Q1-Q1) is found to have the tallest plant architecture, high FLO and GM, while having average GY. On the other hand, the combination with the sharpest increase, from 1.3% to 18.9% (Q1-Q5), has the highest yield, while also producing shorter stature plants (Supplementary Figure 27 and 30).

Finally, QTL8.2 was the second largest QTL and the largest non-pleiotropic QTL, with 13 significant SNPs, all significant for GM. Candidate genes for this 2.76Mb region are the following: Zm00001eb356160 (*ZmOPR4*), Zm00001eb356140 (*ZmAGO1*),

Zm00001eb356600 (*ZmGSTU12*), and Zm00001eb356550 (*ZmPHT4-9*). Evolution of haplotype frequencies in both parental and hybrid combination for this segment revealed a unique haplotype in SS inbreds (Q1), and three in NSS inbreds. For the NSS pool, it is highlighted by a sharp decrease of Q1 (WF9, OH43, B14, B37, B73) from 75.9% to 29.9%, replaced by both Q2 (OH07B, MBS847) and Q4, which is not found in public germplasm, is supposedly proprietary germplasm, and increased from 22.6% to 54.2% and 1.5% to 15.9%, respectively. This parental haplotypic trend matches with the hybrid one, where Q1-Q4, which increased from 1.5% to 18.3%, is the optimal combination for all phenotypic traits, and is replacing Q1-Q1 (73.7% to 46.2%). Yet Q1-Q2 (24.8% to 39.5%), while being a quite unfavorable combination, with higher plant architecture, higher moisture and flowering, and lower yield, it remains the second most frequent in 2024 (Supplementary Figure 31 and 32).

### SUPPLEMENTARY INFORMATION – BIOLOGICAL INTERPRETATION OF DETECTED QTLS

#### Short stature temperate maize and impact of novel commercial goals on ongoing breeding programs

In this study, plant height and height-related phenotypic traits emerged as key determinants of our results. Despite the absence of contrasting outcome in GS, these traits showed the strongest genetic marker-trait associations, with the highest number of significant markers and QTLs detected in the GWAS analysis. Importantly, several of these QTLs colocalized with known genes involved in gibberellin (GA) metabolism and meristem regulation. It indicates that this breeding program contemporary elite germplasm harbors naturally segregating moderate to high-effect alleles aligned with the genetic control of plant-stature ideotypes. The most significant association for both PH and EH was detected at QTL6.1, which colocalizes with *ZmRUB1* (*qPEH6 – Zm00001eb275020),* and encodes for ubiquitin *ubi3.* In the literature, *qPEH6* was also significantly associated for both plant and ear height, discovered in a variety of genetic backgrounds, like American dent germplasm (e.g., B73, B84, LH145, PHJ40, 3IIH6) , and Chinese inbreds (e.g., Tzi8, Y32, Ye107), and verified with both near isogenic line and recombinant inbred line experiments (Ding et al. 2017; Michel et al. 2022; Yin et al. 2022). It was notably found in F1 hybrid populations, where it was hypothesized that an epistatic interaction occurs between *ubi3* and *BR2*, with a repression of the unfavorable recessive deleterious *BR2*, and the expression of a superior heterotic response, leading to an extensive increase in plant height (Xiao et al. 2021). The lack of significant signals for *BR2* in our dataset might reveal that it was purged from the breeding germplasm, due to its possibility to create ideotypes with extreme stature.

In addition, the largest QTL (i.e., QTL3.2) overlaps with ZmGA20ox3,which is a key enzyme in the GA biosynthetic pathway, and was previously shown modulate internode elongation and plant height in maize (Paciorek et al. 2022). This locus, predominantly associated with PH and EH, exhibited directional haplotype frequency shifts consistent with selection for reduced stature, while maintaining favorable yield performance in hybrid combinations. A similar pattern was observed for QTL7.1, whose top candidate gene, ZmGA2ox5, encodes a GA catabolic enzyme, whose functional homologs and orthologs in Arabidopsis, are known to attenuate bioactive GA levels, including *ZmGA20ox* genes, and thereby limit stem elongation (Rieu et al. 2008; Huang et al. 2015; Li et al. 2021). It exhibits similar haplotype frequencies’ evolution, directing toward higher yielding shorter stature plants. Beyond GA metabolism, additional loci were related to the broader developmental network of plant stature. QTL1.1 contains the TALE (i.e., Three Amino Acid Loop Extension) homeobox genes, *ZmTALE1* and *ZmTALE2,* which regulate and signal the functions of the SAM (Shoot Apical Meristems) and modulate phytohormones pathways, including negative regulations of gibberellin, through the activation of GA catabolism genes, including the *ZmGA2ox* family (Hamant and Pautot 2010; Qian et al. 2024; Guan et al. 2025).

Furthermore, QTL3.3 implicates potential regulators such as *ZmRUM1* and *ZmWOX9B*. Theses candidate genes are also expressed in the establishment of the SAM and the receptors of phytohormones, such as auxins and cytokinins (Chen et al. 2023; Miao et al. 2024; Dresselhaus et al. 2025). Together, these significant associations, their candidate genes and the rapid observed temporal haplotype frequency turnover are consistent with implicit incremental directional selection toward shorter plant architecture. These findings directly support the evolving context around the use of semi-dwarf ideotypes and short-stature maize (SSM) in elite commercial maize breeding programs. It also aligns with a growing body of literature and patents, with notably the studies of Barten et al. (2022), Paciorek et al. (2022), and Allen et al. (2022), which demonstrates that moderate reductions in height can improve lodging resistance, green snap resistance, and yield stability, including extreme weather events (e.g., *derecho storm complex)*, without detrimental effects.

#### Management of flowering time through both direct and indirect selection and consequences on market outlining

The architectural QTLs identified in this study overlap with identified and verified direct pathways to flowering time in maize. QTL3.1 falls within the recognized regions of *ZmMADS69/VGT3*. Yet, analysis of the underlying markers found that SNPs tagging the genes were monomorphic. In this segment, the gene *ZmSPL6* (*sbp22*) co-localizes and is a critical component of the miR165-SPL aging pathway. *ZmSPL6* encompasses a squamosa-promoter biding-like protein-like (SPL) transcription factor, which regulates the phase transition between vegetative to reproductive development, with a promotion of floral transition, through activation of FT-like genes such as *ZCN8* (Wang and Wang 2015). It was notably verified in a high-throughput CRISPR/Cas9 mutagenesis experiment, where it was hypothesized that a potential interaction occurs with *ZmMADS69* (Liu et al. 2020b). Furthermore, knockout lines of *ZmSPL6* exhibited earlier female flowering, with a different expression between long-day and short-day conditions, identifying a potential genetic basis for the phenotypic plasticity in flowering time (Jin et al. 2023). Lastly, the additional architectural QTL identified in this study did not operate independently from other phenotypic traits, and more explicitly were linked with plant architecture. QTL8.1 was identified with significant marker associations with flowering time, plant height, ear height and the ear height-plant height ratio. This region encodes for one of the most known flowering genes in maize *VGT1,* and its transcription factor *ZmRAP2.7* (Salvi et al. 2007; Ducrocq et al. 2008; Buckler et al. 2009). These QTLs are implicated in meristem identity and developmental timing (Peiffer et al. 2014).

These transversal pleiotropic associations reinforce the polygenic and interacting nature of stature determination and maize flowering, and demonstrate that they are partially governed by shared quantitative variation within conserved developmental pathways. In commercial private hybrid breeding, flowering time is a structuring parameter of market segmentation and hybrid placement. Maturity classes define geographic deployment, planting windows, expected harvest moisture and risk exposure to drought or frost (Salvi et al. 2007; Michel et al. 2022). Historically, studies on historical breeding trends on maize inbreds, synthetics and hybrids indicated a push toward earlier flowering to accommodate for extreme abiotic conditions adaptation or avoidance, and market expansion, notably the transfer of dent material to European Flints maturity (Troyer and Brown 1976; Troyer and Larkins 1985; Jafari et al. 2024; Wang et al. 2026). Modern breeding objectives are now constrained under stabilizing selection centered on market-defined maturity optima, in order to balance biomass accumulation grain filling and stress avoidance. Excessive lateness risks incomplete maturation and grain filling, whereas excessive earliness can reduce yield potential and may compromise anthesis-silking synchrony. This stabilizing regime is reinforced by heterotic pattern population management, where hybrids often flower earlier and grow taller than their inbred parents, necessitating precise parental calibration within heterotic groups, such as the mainly assigned “female” Stiff Stalk germplasm (Flint-Garcia et al. 2009; Michel et al. 2022). Consequently, the management of flowering-time alleles in commercial breeding programs, while able to be manipulated for fine-scale modulation, must be interpreted not only as direct selection on maturity per se, but also as indirect selection on interconnected architecture determinants, which while deeply impact crop ideotype. Yet this integrated genetic framework arises complications on the management and selection of flowering-time loci, especially when breeding objectives are conflicting.

#### Impact of grain moisture and composition in a grain yield-centered paradigm

Within this yield-centered breeding paradigm, grain moisture at harvest and grain composition represents secondary subjects in the selection process, but also critical commercial criterion. According to the literature, GM levels are subject to stabilizing selection, centered on market-defined thresholds (King et al. 2024; Brandariz and Butruille 2024). They must remain low enough to ensure grain quality during storage, avoid harsh harvesting penalties, prevent the development of fungal infection and mycotoxin contamination, and limit post-harvest losses, whereas excessively low moisture can compromise kernel integrity and processing quality. Empirical analyses from major seed companies indicate that, over the last decades, GM has either decreased and then plateaued, or remained broadly stable (King et al. 2024; Brandariz and Butruille 2024; Jines et al. 2025). However, as described for flowering time in the preceding section, GM is deeply biologically linked to maturity, grain yield and kernel composition, through shared developmental pathways and hormonal cascades. QTL6.2 illustrates this regulatory balance. Its top candidate, *ZmDGAT1-2* (*diacylglycerol acyltransferase-type I 1-2 – qHO6*), encodes the rate-limiting enzyme, which catabolizes the terminal step in the Kennedy pathway for triacylglycerol (TAG) biosynthesis (Zheng et al. 2008; Cook et al. 2012; Yan et al. 2018; Zhang et al. 2023). This locus constitutes a well-characterized locus for oil concentration in maize kernel, confirmed across independent mapping populations, including the maize NAM population, and explains approximately 10% of oil variation in biparental populations (Zheng et al. 2008; Cook et al. 2012). It was also demonstrated in historical breeding programs, such as the Illinois High Oil (IHO) population and the Alexho Single-Kernel (ASK) synthetic lines, and more recent transgenic approaches targeting endosperm oil (Moose et al. 2004; Dudley 2008; Oakes et al. 2011). While less polygenic than other kernel composition traits like protein and starch, it still exhibits pleiotropic, often antagonistic, effects, including a negative correlation with starch of -0.59 (Oakes et al. 2011; Cook et al. 2012; Li et al. 2013). Moreover, high-oil hybrids have been linked with longer grain moisture retention and altered physical properties, though the hydrophobic, TAG-rich fraction of the kernel, without consequences on flowering time (Mišević et al. 1988; Schaefer and Bernardo 2013). It has also been associated with changes in kernel thickness and cold response (Olmos et al. 2018). This distinctive behavior likely reflects that grain moisture is partly a surrogate for more complex kernel quality attributes including oil concentration and composition, starch-oil balance. Thus, haplotypes at *ZmDGAT1-2* may indirectly influence harvest moisture through embryo lipid content and compositional shifts.

Previous analysis of the underlying genetic diversity and backgrounds carrying these alleles highlighted the loss of high-oil types from genetic drift in the early $20^{th}$ century in pure dent populations from the Corn Belt Dent, including Reid Yellow Dents and Lancaster Surecrop inbreds (Chai et al. 2012; Olmos et al. 2018). Yet it remained found in Northern Flints and Southern Dent. As such, most modern temperate corn inbred lines rely on a narrow genetic base of US corn, without the high-oil polymorphism, as highlighted by the study of Schaefer and Bernardo (2013), which found only 3% of inbreds with the high-oil polymorphism in B73-derived germplasm, and none in the Iodent types. Discovery of this signal in this study may thus originate from the transfer of flint types (e.g., F2, F7) and flint-assigned regions in the modern elite program of *Limagrain Field Seeds* from their earlier maturity programs, including their silage corn programs. Taken together, these results may indicate that, in the aftermath of widespread GS, grain yield continues to function as the dominant filter of selection decisions, shaping haplotype trajectories across the genome. However, grain quality and moisture impose stabilizing selection boundaries, preventing extreme directional shifts. Understanding these dynamics remains a central challenge and opportunity for integrating haplotype-based genomic tools into the ongoing optimization of modern hybrid maize breeding programs.

### SUPPLEMENTARY TABLE LEGENDS

**Supplementary Table 1** Consequences of the incorporation of fixed parental similarity effects on genomic evaluation models. Summary results for the sixteen models and variance decomposition for the hybrid grain yield adjusted means. Variance components are decomposed between the parental female additive GCA variance (A-F), the parental male additive GCA variance (A-M), the hybrid epistatic additive-additive variance (AA), the hybrid dominance SCA variance (D) and the error variance (E). For each fixed effect (FE) applied, four mixed models were used: a model with only parental additive GCA variance (A), the parental additive GCA and dominance SCA model (AD), the parental additive GCA and epistatic additive-additive model (A(AA)) and the complete model (AD(AA)) with the parental additive GCA, the dominance SCA and the interaction additive-additive variances ... 11

**Supplementary Table 2** Pearson and Spearman correlations between observed phenotypic values and the obtained BLUPs from the two GRMs methods for each phenotypic trait. Percentage of missing individuals when realizing a 10% truncation selection from the top or the bottom ranking. ... 12

**Supplementary Table 3** Number of significant marker-trait associations per phenotypic trait and per tested model for the SNP-based GRM GWAS. The “All significant marker-trait association” counts all cases where the p-value for the marker-trait association of specific tested model is below the Gao multiple testing correction threshold. The “Top p-value marker-trait association” only counts for the lowest marker-trait association p-value. ... 13

**Supplementary Table 4** Number of significant marker-trait associations per phenotypic trait and per tested model for the haplotype-based GRM GWAS. The “All significant marker-trait association” counts all cases where the p-value for the marker-trait association of specific tested model is below the Gao multiple testing correction threshold. The “Top p-value marker-trait association” only counts for the lowest marker-trait association p-value. ... 14

### SUPPLEMENTARY FIGURE LEGENDS

**Supplementary Figure 1** Eigen decomposition of the 6 genomic relationship covariances matrices and visualization of the first two PCs axes which explained the most variance. First line of plots (a-d) corresponds to the haplotype-based GRMs, while the second line of plots (e-h) are the SNP-based GRMs. First column (a and e) are the female additive GRMs. Second column (b and f) are the male additive GRMs. Third column (c and g) are the additive-additive epistasis GRMs. The last and fourth column (d and h) are the dominance GRMs. ... 15

**Supplementary Figure 2** Difference in p-values for the significant markers found in the GWAS between SNP-based and haplotype-based GRMs, segmented by each phenotypic trait. Red dots represent haplotype-based values. Blue squares represent SNP-based values. The dotted line is the threshold for multiple testing using the Gao method. The continuous line is the threshold for multiple testing using the Bonferroni method. ... 16

**Supplementary Figure 3** Q-Q plots for the GWAS marker association of the phenotypic trait Ear Height EH. Subplots a to e are for the GWAS realized with SNP-based GRM and Subplots f to j for the GWAS realized with haplotype-based GRM. Subplots a and f are for the dosage [A]. Subplots b and g are for the dosage [F]. Subplots c and h are for the dosage [M]. Subplots d and i are for the dosage [FM]. Subplots e and j are for the dosage [AD]. ... 17

**Supplementary Figure 4** Q-Q plots for the GWAS marker association of the phenotypic trait Ear Height Plant Height Ratio EHPH. Subplots a to e are for the GWAS realized with SNP-based GRM and Subplots f to j for the GWAS realized with haplotype-based GRM. Subplots a and f are for the dosage [A]. Subplots b and g are for the dosage [F]. Subplots c and h are for the dosage [M]. Subplots d and i are for the dosage [FM]. Subplots e and j are for the dosage [AD]. ... 18

### SUPPLEMENTARY TABLES

***Supplementary Table 1*** *Consequences of the incorporation of fixed parental similarity effects on genomic evaluation models. Summary results for the sixteen models and variance decomposition for the hybrid grain yield adjusted means. Variance components are decomposed between the parental female additive GCA variance (A-F), the parental male additive GCA variance (A-M), the hybrid epistatic additive-additive variance (AA), the hybrid dominance SCA variance (D) and the error variance (E). For each fixed effect (FE) applied, four mixed models were used: a model with only parental additive GCA variance (A), the parental additive GCA and dominance SCA model (AD), the parental additive GCA and epistatic additive-additive model (A(AA)) and the complete model (AD(AA)) with the parental additive GCA, the dominance SCA and the interaction additive-additive variances*

| Trait | Kinship Method | Mixed Model Type | Log Likelihood | Decomposition of Variance Components with Legarra (2016) correction | | | | |
|---|---|---|---|---|---|---|---|---|
| | | | | FEMALE GCA | MALE GCA | ADDITIVE-ADDITIVE EPISTASIS | SCA DOMINANCE | ERROR |
| GY | SNP | A | -34983.16 | 2.500 | 2.698 | | | 5.930 |
| | | AD | -34382.17 | 2.368 | 2.599 | | 0.708 | 5.244 |
| | | A(AA) | -34202.33 | 2.339 | 2.495 | 1.532 | | 4.676 |
| | | AD(AA) | -34176.45 | 2.293 | 2.435 | 1.256 | 0.239 | 4.687 |
| | HAPLOTYPE | A | -34872.63 | 2.550 | 2.818 | | | 5.745 |
| | | AD | -34361.04 | 2.535 | 2.960 | | 0.521 | 5.229 |
| | | A(AA) | -34074.85 | 2.405 | 2.720 | 1.621 | | 4.372 |
| | | AD(AA) | -34043.23 | 2.408 | 2.752 | 1.411 | 0.158 | 4.395 |
| GM | SNP | A | -2317.39 | 1.025 | 1.417 | | | 0.328 |
| | | AD | -1476.90 | 1.012 | 1.492 | | 0.083 | 0.266 |
| | | A(AA) | -920.72 | 1.021 | 1.623 | 0.156 | | 0.205 |
| | | AD(AA) | -915.18 | 1.018 | 1.617 | 0.147 | 0.009 | 0.205 |
| | HAPLOTYPE | A | -2076.59 | 0.857 | 1.110 | | | 0.307 |
| | | AD | -1491.06 | 0.859 | 1.153 | | 0.053 | 0.268 |
| | | A(AA) | -590.79 | 0.871 | 1.285 | 0.167 | | 0.170 |
| | | AD(AA) | -588.46 | 0.871 | 1.284 | 0.163 | 0.003 | 0.170 |
| PH | SNP | A | -55228.27 | 42.798 | 51.071 | | | 35.004 |
| | | AD | -54823.55 | 42.583 | 48.985 | | 3.639 | 31.688 |
| | | A(AA) | -54651.56 | 42.357 | 47.484 | 7.031 | | 28.986 |
| | | AD(AA) | -54647.85 | 42.303 | 47.450 | 6.413 | 0.563 | 29.002 |
| | HAPLOTYPE | A | -55031.19 | 40.317 | 46.050 | | | 33.213 |
| | | AD | -54749.90 | 40.151 | 45.376 | | 2.504 | 31.062 |
| | | A(AA) | -54449.37 | 39.698 | 44.028 | 7.442 | | 26.692 |
| | | AD(AA) | -54446.18 | 39.699 | 44.000 | 7.128 | 0.296 | 26.709 |
| EH | SNP | A | -47901.04 | 24.893 | 24.998 | | | 18.832 |
| | | AD | -47502.56 | 24.399 | 23.927 | | 1.789 | 17.144 |
| | | A(AA) | -47404.43 | 24.273 | 24.454 | 3.024 | | 16.078 |
| | | AD(AA) | -47394.67 | 24.202 | 24.235 | 2.505 | 0.472 | 16.102 |
| | HAPLOTYPE | A | -47800.20 | 21.301 | 21.542 | | | 18.206 |
| | | AD | -47534.32 | 21.410 | 21.443 | | 1.176 | 17.106 |
| | | A(AA) | -47301.20 | 20.792 | 21.291 | 3.273 | | 15.188 |
| | | AD(AA) | -47298.60 | 20.826 | 21.311 | 3.130 | 0.125 | 15.196 |
| EHPH | SNP | A | -14904.61 | 0.910 | 0.724 | | | 1.169 |
| | | AD | -14666.19 | 0.873 | 0.704 | | 0.085 | 1.092 |
| | | A(AA) | -14598.35 | 0.870 | 0.722 | 0.140 | | 1.044 |
| | | AD(AA) | -14591.97 | 0.866 | 0.715 | 0.116 | 0.023 | 1.044 |
| | HAPLOTYPE | A | -14861.54 | 0.810 | 0.640 | | | 1.146 |
| | | AD | -14697.00 | 0.796 | 0.648 | | 0.058 | 1.095 |
| | | A(AA) | -14548.35 | 0.781 | 0.640 | 0.151 | | 1.008 |
| | | AD(AA) | -14545.88 | 0.781 | 0.641 | 0.141 | 0.008 | 1.009 |
| FLO | SNP | A | -2346.44 | 0.935 | 0.993 | | | 0.378 |
| | | AD | -2229.27 | 0.890 | 0.971 | | 0.035 | 0.349 |
| | | A(AA) | -2162.09 | 0.885 | 0.956 | 0.067 | | 0.323 |
| | | AD(AA) | -2160.00 | 0.883 | 0.956 | 0.061 | 0.006 | 0.322 |
| | HAPLOTYPE | A | -2240.58 | 0.761 | 0.797 | | | 0.366 |
| | | AD | -2182.65 | 0.750 | 0.796 | | 0.017 | 0.351 |
| | | A(AA) | -2061.44 | 0.735 | 0.776 | 0.070 | | 0.306 |
| | | AD(AA) | -2061.27 | 0.735 | 0.776 | 0.069 | 0.001 | 0.306 |

***Supplementary Table 2** Pearson and Spearman correlations between observed phenotypic values and the obtained BLUPs from the two GRMs methods for each phenotypic trait. Percentage of missing individuals when realizing a 10% truncation selection from the top or the bottom ranking.*

| **Comparison** | | **Phenotypic value – K(SNP) model BLUP** | | | **Phenotypic value – K(HAP) model BLUP** | | | **BLUP: K(SNP) model - K(HAP) model** | | | **GCA1: K(SNP) model – K(HAP) model** | | | **GCA2: K(SNP) model - K(HAP) model** | | |
|---|---|---|---|---|---|---|---|---|---|---|---|---|---|---|---|---|
| Method | | All | T10% | B10% | All | T10% | B10% | All | T10% | B10% | All | T10% | B10% | All | T10% | B10% |
| EH | PCOR | 0.80 | 0.53 | 0.54 | 0.82 | 0.55 | 0.57 | 0.99 | 0.98 | 0.99 | 0.99 | 0.87 | 0.895 | 0.99 | 0.92 | 0.93 |
| | SCOR | 0.78 | 0.45 | 0.49 | 0.80 | 0.47 | 0.52 | 0.99 | 0.98 | 0.98 | 0.99 | 0.81 | 0.848 | 0.99 | 0.86 | 0.88 |
| | %MISS | | 41.2% | 41.4% | | 38.7% | 39.1% | | 8.5% | 8.1% | | 14.7% | 13.0% | | 15.6% | 14.7% |
| EHPH | PCOR | 0.73 | 0.38 | 0.47 | 0.76 | 0.41 | 0.49 | 0.99 | 0.99 | 0.99 | 0.99 | 0.91 | 0.922 | 0.99 | 0.89 | 0.92 |
| | SCOR | 0.71 | 0.35 | 0.40 | 0.73 | 0.38 | 0.42 | 0.99 | 0.98 | 0.99 | 0.98 | 0.86 | 0.870 | 0.99 | 0.83 | 0.87 |
| | %MISS | | 50.4% | 46.7% | | 47.8% | 44.9% | | 9.3% | 7.9% | | 13.0% | 12.7% | | 13.5% | 13.8% |
| PH | PCOR | 0.83 | 0.61 | 0.53 | 0.85 | 0.65 | 0.57 | 0.99 | 0.98 | 0.99 | 0.99 | 0.89 | 0.874 | 0.99 | 0.90 | 0.90 |
| | SCOR | 0.81 | 0.51 | 0.50 | 0.83 | 0.55 | 0.53 | 0.99 | 0.98 | 0.98 | 0.98 | 0.86 | 0.838 | 0.99 | 0.86 | 0.87 |
| | %MISS | | 39.2% | 37.3% | | 36.1% | 34.9% | | 9.2% | 7.9% | | 14.5% | 13.9% | | 14.4% | 10.4% |
| FLO | PCOR | 0.89 | 0.71 | 0.67 | 0.90 | 0.72 | 0.69 | 1.00 | 0.99 | 0.99 | 1.00 | 0.97 | 0.958 | 1.00 | 0.95 | 0.97 |
| | SCOR | 0.87 | 0.61 | 0.62 | 0.88 | 0.62 | 0.64 | 1.00 | 0.99 | 0.99 | 0.99 | 0.92 | 0.913 | 0.99 | 0.91 | 0.93 |
| | %MISS | | 31.1% | 30.9% | | 30.2% | 29.1% | | 5.1% | 4.8% | | 8.3% | 7.3% | | 12.2% | 9.3% |
| GM | PCOR | 0.93 | 0.80 | 0.71 | 0.95 | 0.85 | 0.77 | 0.99 | 0.99 | 0.98 | 0.99 | 0.94 | 0.942 | 0.99 | 0.95 | 0.91 |
| | SCOR | 0.91 | 0.70 | 0.65 | 0.94 | 0.76 | 0.71 | 0.99 | 0.98 | 0.98 | 0.99 | 0.88 | 0.898 | 0.99 | 0.89 | 0.86 |
| | %MISS | | 23.8% | 27.7% | | 19.3% | 23.4% | | 7.1% | 7.6% | | 11.7% | 10.6% | | 11.8% | 11.8% |
| GY | PCOR | 0.74 | 0.45 | 0.45 | 0.78 | 0.50 | 0.49 | 0.99 | 0.98 | 0.98 | 0.98 | 0.81 | 0.895 | 0.97 | 0.79 | 0.92 |
| | SCOR | 0.71 | 0.37 | 0.39 | 0.75 | 0.40 | 0.43 | 0.98 | 0.97 | 0.98 | 0.97 | 0.70 | 0.809 | 0.96 | 0.68 | 0.86 |
| | %MISS | | 49.8% | 46.9% | | 47.1% | 43.7% | | 12.3% | 10.1% | | 19.0% | 14.0% | | 24.8% | 19.8% |

* T10%: Top 10% of hybrids BLUPs / B10%: Bottom 10% of hybrids BLUPs / PCOR: Pearson correlation / SCOR: Spearman rank correlation / %MISS: Percentage of missing components

***Supplementary Table 3** Number of significant marker-trait associations per phenotypic trait and per tested model for the SNP-based GRM GWAS. The “All significant marker-trait association” counts all cases where the p-value for the marker-trait association of specific tested model is below the Gao multiple testing correction threshold. The “Top p-value marker-trait association” only counts for the lowest marker-trait association p-value.*

| Allelic Coding | Model Tested | DF | All significant marker-trait association | | | | | | Top p-value marker-trait association | | | | | |
|---|---|---|---|---|---|---|---|---|---|---|---|---|---|---|
| | | | **EH** | **EHPH** | **PH** | **FLO** | **GM** | **GY** | **EH** | **EHPH** | **PH** | **FLO** | **GM** | **GY** |
| **[A]** | | 1 | 8 | 2 | 5 | 3 | 1 | 7 | 3 | 1 | 1 | 3 | 1 | 4 |
| **[F]** | | 1 | 4 | 1 | 3 | | 1 | 4 | | 1 | 3 | | 1 | 2 |
| **[M]** | | 1 | 2 | 1 | 9 | 1 | 2 | 4 | | | | | 1 | 1 |
| **[AD]** | Sum of Joint [AD] | | 14 | 8 | 8 | 3 | 6 | 13 | 3 | 3 | 2 | | 3 | 4 |
| | A [AD] | 1 | 3 | 1 | 3 | 2 | 1 | 6 | 1 | 1 | 2 | | 1 | 2 |
| | D [AD] | 1 | 2 | 2 | | | 2 | | | 1 | | | | |
| | [AD] | 2 | 9 | 5 | 5 | 1 | 3 | 7 | 2 | 1 | | | 2 | 2 |
| **[FM]** | Sum of Joint [FM] | | 12 | 4 | 23 | 3 | 5 | 21 | 4 | | 5 | 1 | 2 | 6 |
| | F [FM] | 1 | 4 | 1 | 3 | | 1 | 4 | 1 | | 2 | | 1 | |
| | M [FM] | 1 | 2 | 1 | 9 | 1 | 2 | 5 | 1 | | | | 1 | 1 |
| | [FM] | 2 | 6 | 2 | 11 | 2 | 2 | 13 | 2 | | 3 | 1 | | 5 |
| **[FMD]** | Sum of Joint [FMD] | | 30 | 13 | 27 | 4 | 16 | 24 | 8 | 4 | 4 | 3 | 3 | 1 |
| | F [FMD] | 1 | 3 | 1 | 1 | 1 | 1 | | 1 | | | 1 | 1 | |
| | M [FMD] | 1 | 3 | 1 | 4 | 1 | 1 | 3 | 1 | 1 | 2 | 1 | | |
| | D [FMD] | 1 | 3 | 1 | | | 2 | | 2 | 1 | | | | |
| | FM [FMD] | 2 | 3 | 1 | 5 | | | 4 | 1 | | | | | |
| | FD [FMD] | 2 | 4 | 4 | 2 | | 4 | 3 | 1 | 1 | | | 1 | |
| | MD [FMD] | 2 | 6 | 2 | 7 | | 4 | 4 | 2 | 1 | 1 | | 1 | |
| | [FMD] | 3 | 8 | 3 | 8 | 2 | 4 | 10 | | | 1 | 1 | | 1 |

***Supplementary Table 4** Number of significant marker-trait associations per phenotypic trait and per tested model for the haplotype-based GRM GWAS. The “All significant marker-trait association” counts all cases where the p-value for the marker-trait association of specific tested model is below the Gao multiple testing correction threshold. The “Top p-value marker-trait association” only counts for the lowest marker-trait association p-value.*

| Allelic Coding | Model Tested | DF | All significant marker-trait association | | | | | | Top p-value marker-trait association | | | | | |
|---|---|---|---|---|---|---|---|---|---|---|---|---|---|---|
| | | | **EH** | **EHPH** | **PH** | **FLO** | **GM** | **GY** | **EH** | **EHPH** | **PH** | **FLO** | **GM** | **GY** |
| **[A]** | | 1 | 14 | 8 | 12 | 1 | 9 | | 8 | 2 | 5 | 1 | 7 | |
| **[F]** | | 1 | 1 | 4 | 5 | | 8 | | | | 2 | | 2 | |
| **[M]** | | 1 | 12 | 2 | 13 | | | 1 | 2 | | 1 | | | 1 |
| **[AD]** | Sum of Joint [AD] | | 29 | 17 | 18 | 6 | 30 | 2 | 7 | 9 | 7 | 4 | 8 | 2 |
| | A [AD] | 1 | 11 | 8 | 7 | 2 | 13 | 1 | 6 | 5 | 4 | | 3 | 1 |
| | D [AD] | 1 | 3 | 2 | | | 4 | 1 | | 1 | | | 1 | 1 |
| | [AD] | 2 | 15 | 7 | 11 | 4 | 13 | | 1 | 3 | 3 | 4 | 4 | |
| **[FM]** | Sum of Joint [FM] | | 29 | 13 | 32 | 1 | 15 | 1 | 3 | 3 | 10 | 1 | 4 | |
| | F [FM] | 1 | 1 | 4 | 5 | | 8 | | | 1 | 2 | | 4 | |
| | M [FM] | 1 | 12 | 2 | 13 | | | 1 | 1 | | 6 | | | |
| | [FM] | 2 | 16 | 7 | 14 | 1 | 7 | | 2 | 2 | 2 | 1 | | |
| **[FMD]** | Sum of Joint [FMD] | | 55 | 31 | 38 | 8 | 42 | 2 | 4 | 3 | 4 | 1 | 7 | |
| | F [FMD] | 1 | 3 | 2 | 2 | | 4 | | | | 1 | | 2 | |
| | M [FMD] | 1 | 7 | 3 | 6 | 1 | 1 | 1 | | 1 | 1 | 1 | | |
| | D [FMD] | 1 | 3 | 2 | | | 5 | 1 | | 1 | | | 1 | |
| | FM [FMD] | 2 | 12 | 10 | 5 | 1 | 6 | | | | | | | |
| | FD [FMD] | 2 | 4 | 5 | 1 | 1 | 11 | | 3 | | | | 4 | |
| | MD [FMD] | 2 | 10 | 2 | 11 | 1 | 5 | | 1 | 1 | 2 | | | |
| | [FMD] | 3 | 16 | 7 | 13 | 4 | 10 | | | | | | | |

### SUPPLEMENTARY FIGURES

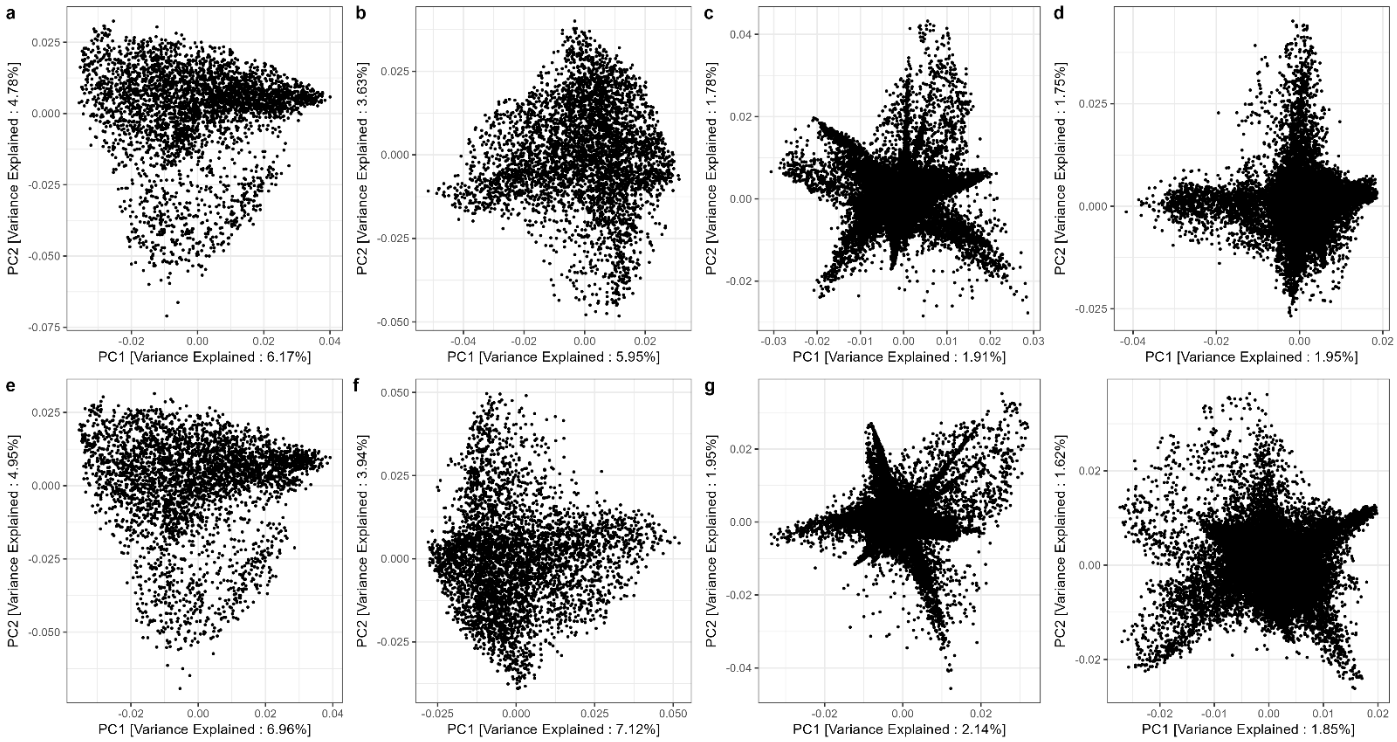

***Supplementary Figure 1*** *Eigen decomposition of the 6 genomic relationship covariances matrices and visualization of the first two PCs axes which explained the most variance. First line of plots (a-d) corresponds to the haplotype-based GRMs, while the second line of plots (e-h) are the SNP-based GRMs. First column (a and e) are the female additive GRMs. Second column (b and f) are the male additive GRMs. Third column (c and g) are the additive-additive epistasis GRMs. The last and fourth column (d and h) are the dominance GRMs.*

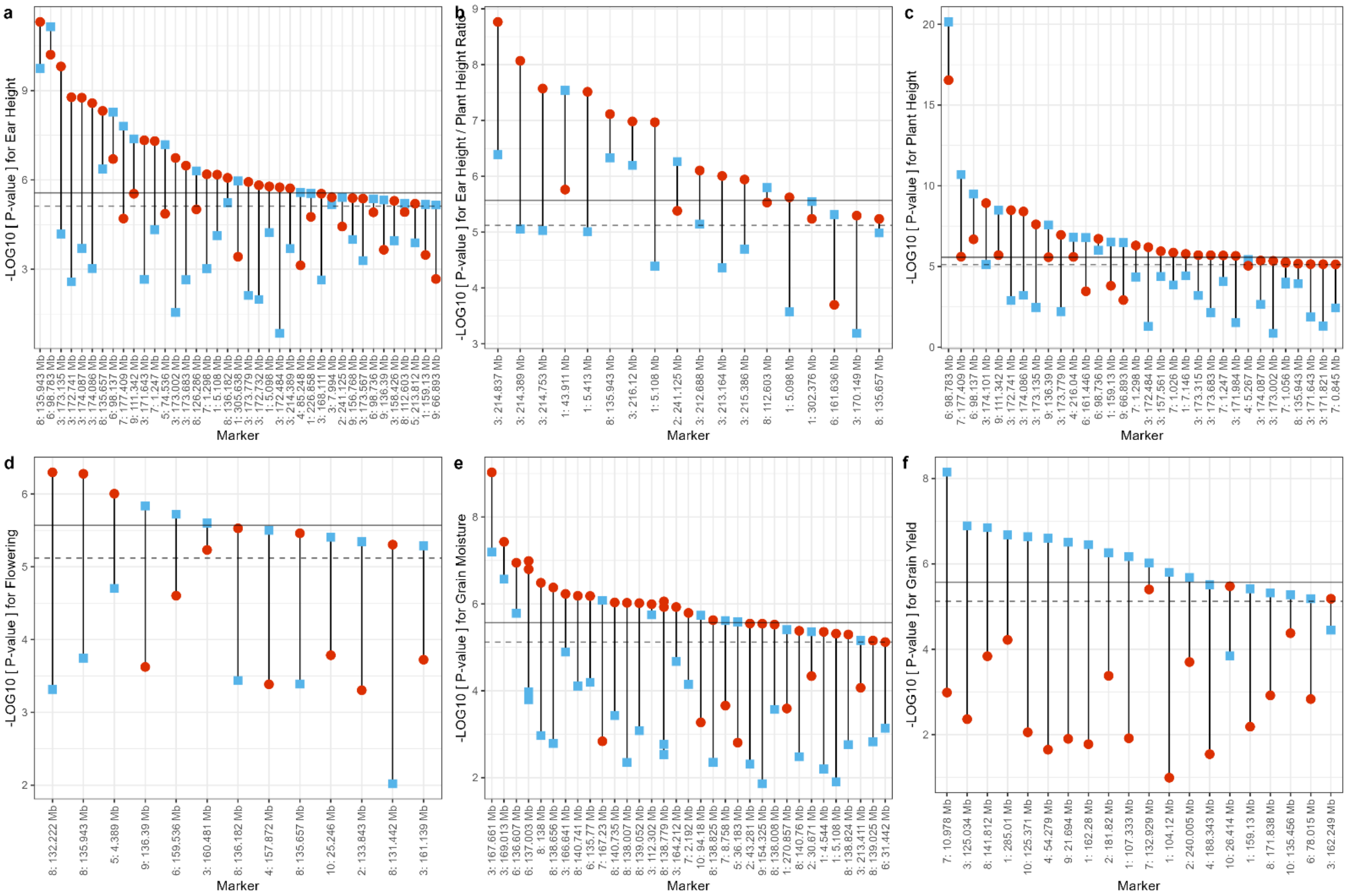

***Supplementary Figure 2*** *Difference in p-values for the significant markers found in the GWAS between SNP-based and haplotype-based GRMs, segmented by each phenotypic trait. Red dots represent haplotype-based values. Blue squares represent SNP-based values. The dotted line is the threshold for multiple testing using the Gao method. The continuous line is the threshold for multiple testing using the Bonferroni method.*

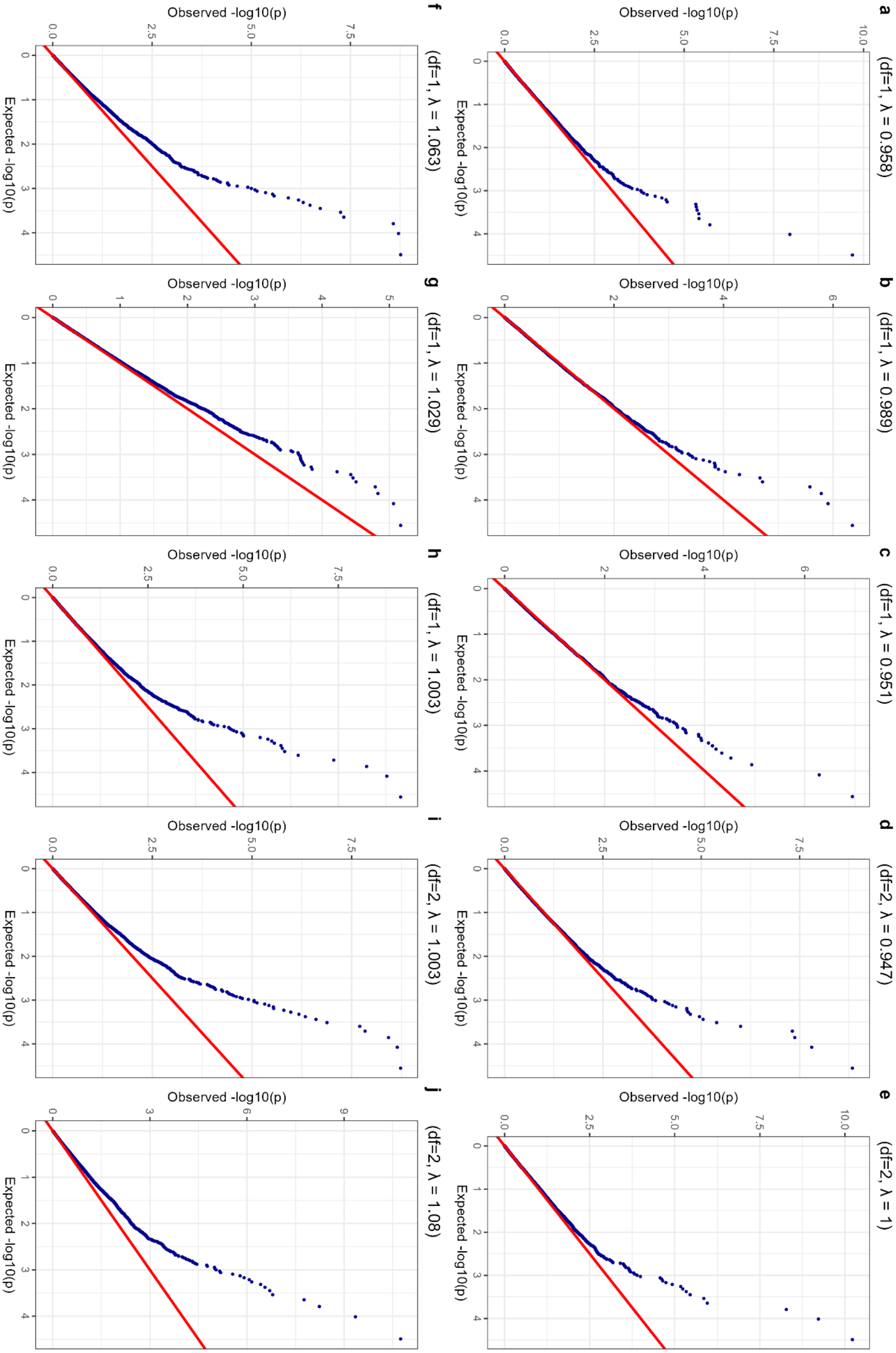

***Supplementary Figure 3** Q-Q plots for the GWAS marker association of the phenotypic trait Ear Height EH. Subplots a to e are for the GWAS realized with SNP-based GRM and Subplots f to j for the GWAS realized with haplotype-based GRM. Subplots a and f are for the dosage [A]. Subplots b and g are for the dosage [F]. Subplots c and h are for the dosage [M]. Subplots d and i are for the dosage [FM]. Subplots e and j are for the dosage [AD].*

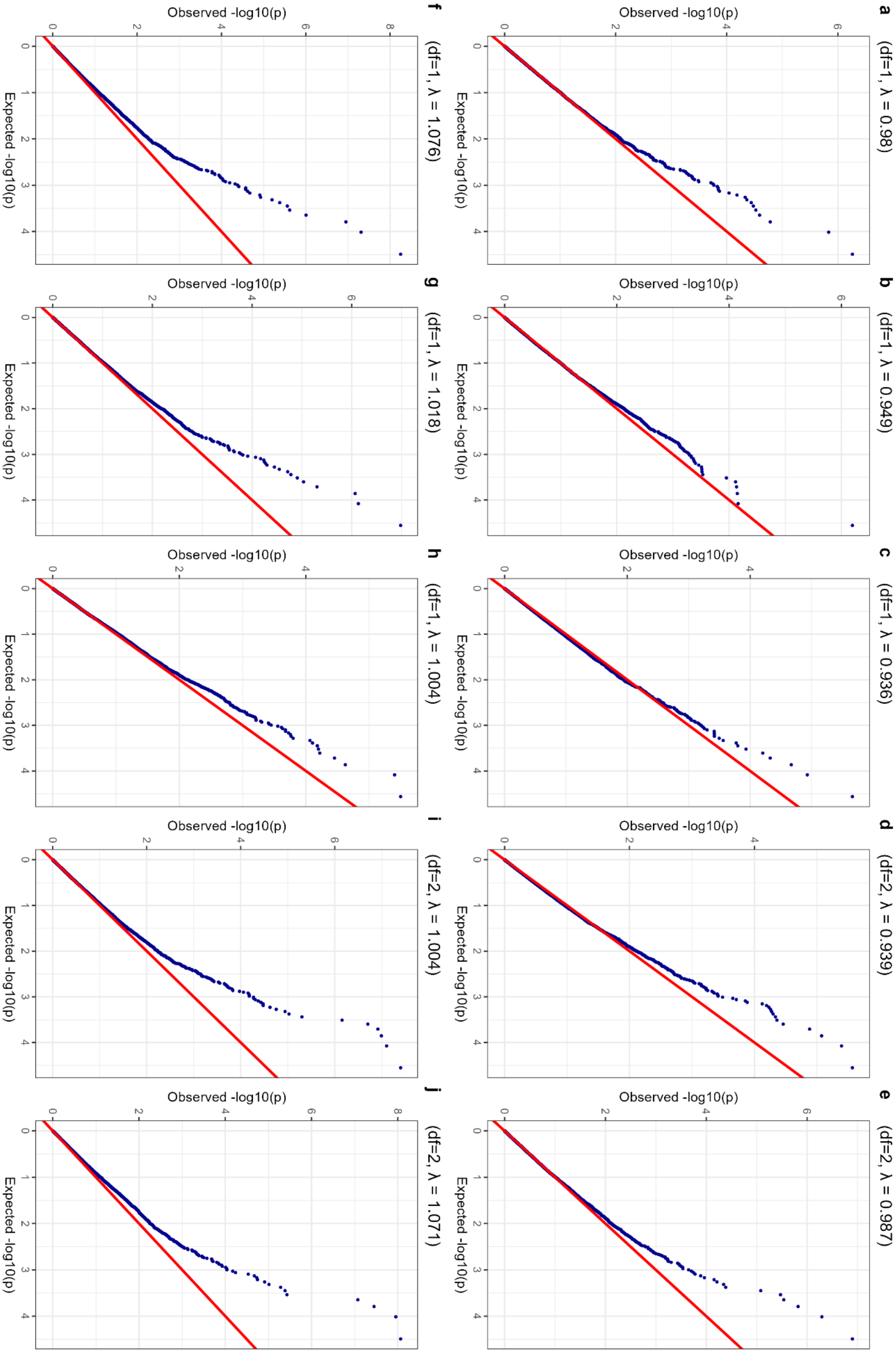

***Supplementary Figure 4** Q-Q plots for the GWAS marker association of the phenotypic trait Ear Height Plant Height Ratio EHPH. Subplots a to e are for the GWAS realized with SNP-based GRM and Subplots f to j for the GWAS realized with haplotype-based GRM. Subplots a and f are for the dosage [A]. Subplots b and g are for the dosage [F]. Subplots c and h are for the dosage [M]. Subplots d and i are for the dosage [FM]. Subplots e and j are for the dosage [AD].*

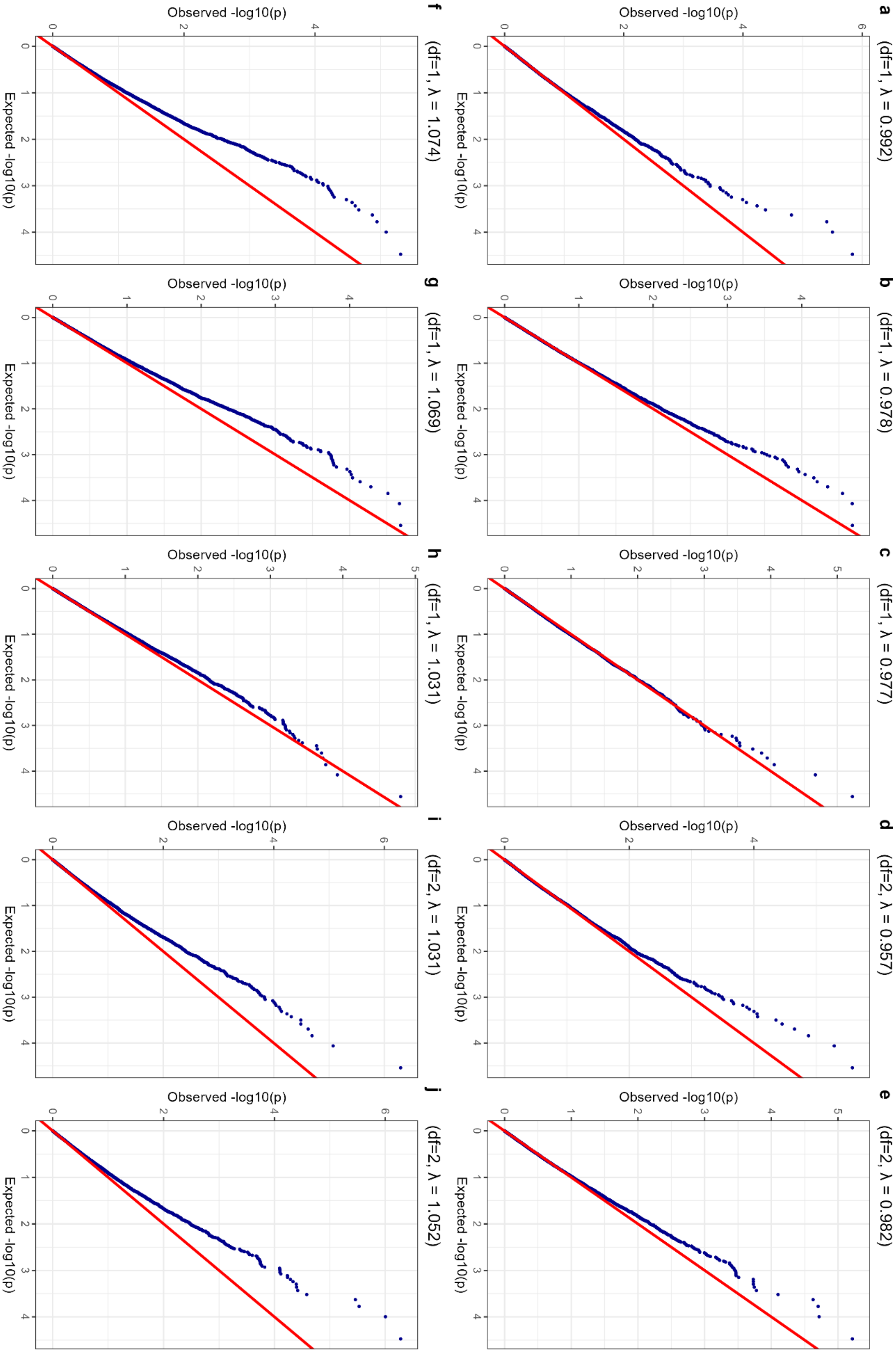

***Supplementary Figure 5*** *Q-Q plots for the GWAS marker association of the phenotypic trait Flowering FLO. Subplots a to e are for the GWAS realized with SNP-based GRM and Subplots f to j for the GWAS realized with haplotype-based GRM. Subplots a and f are for the dosage [A]. Subplots b and g are for the dosage [F]. Subplots c and h are for the dosage [M]. Subplots d and i are for the dosage [FM]. Subplots e and j are for the dosage [AD].*

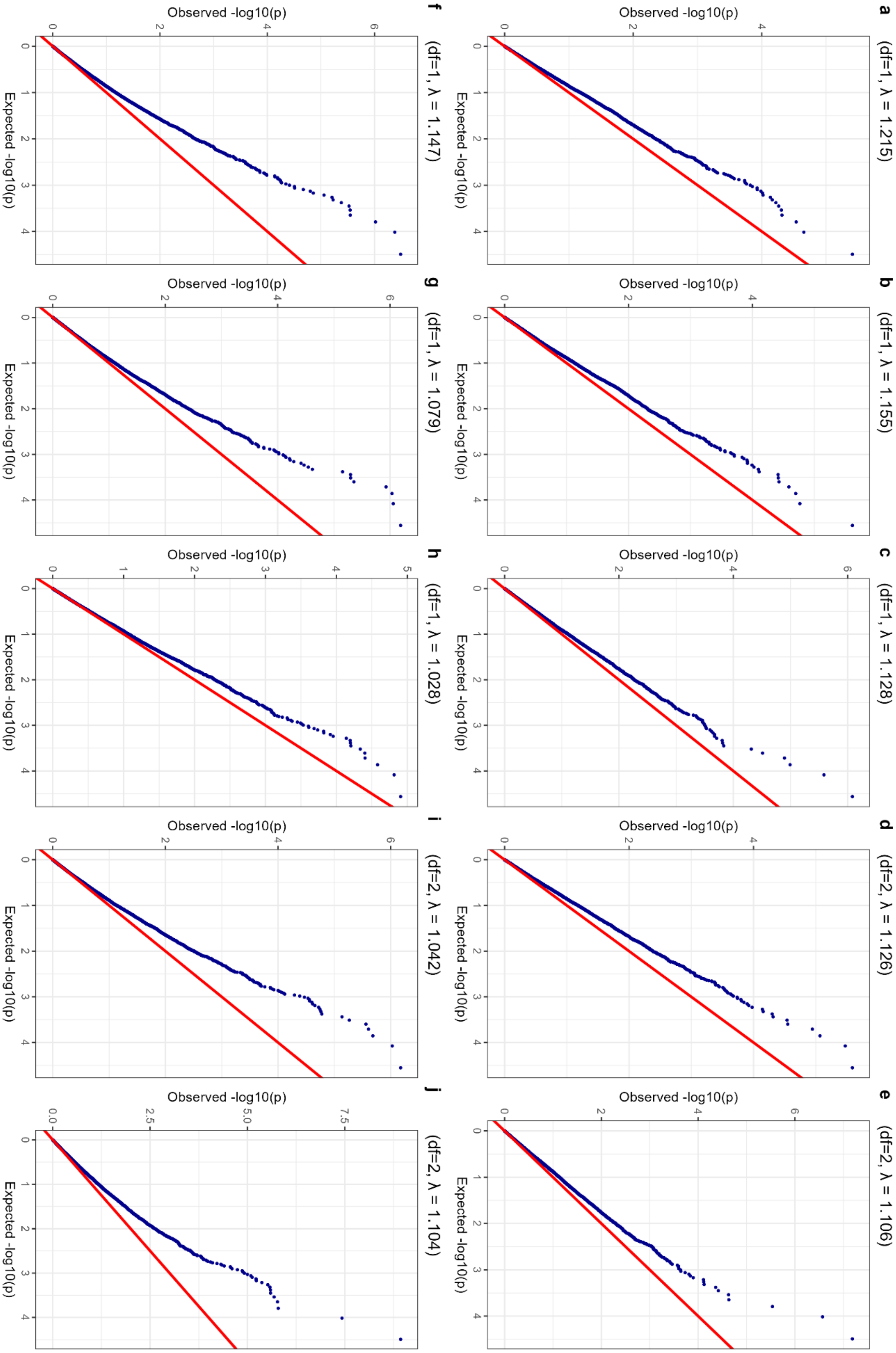

***Supplementary Figure 6** Q-Q plots for the GWAS marker association of the phenotypic trait Grain Moisture. Subplots a to e are for the GWAS realized with SNP-based GRM and Subplots f to j for the GWAS realized with haplotype-based GRM. Subplots a and f are for the dosage [A]. Subplots b and g are for the dosage [F]. Subplots c and h are for the dosage [M]. Subplots d and i are for the dosage [FM]. Subplots e and j are for the dosage [AD].*

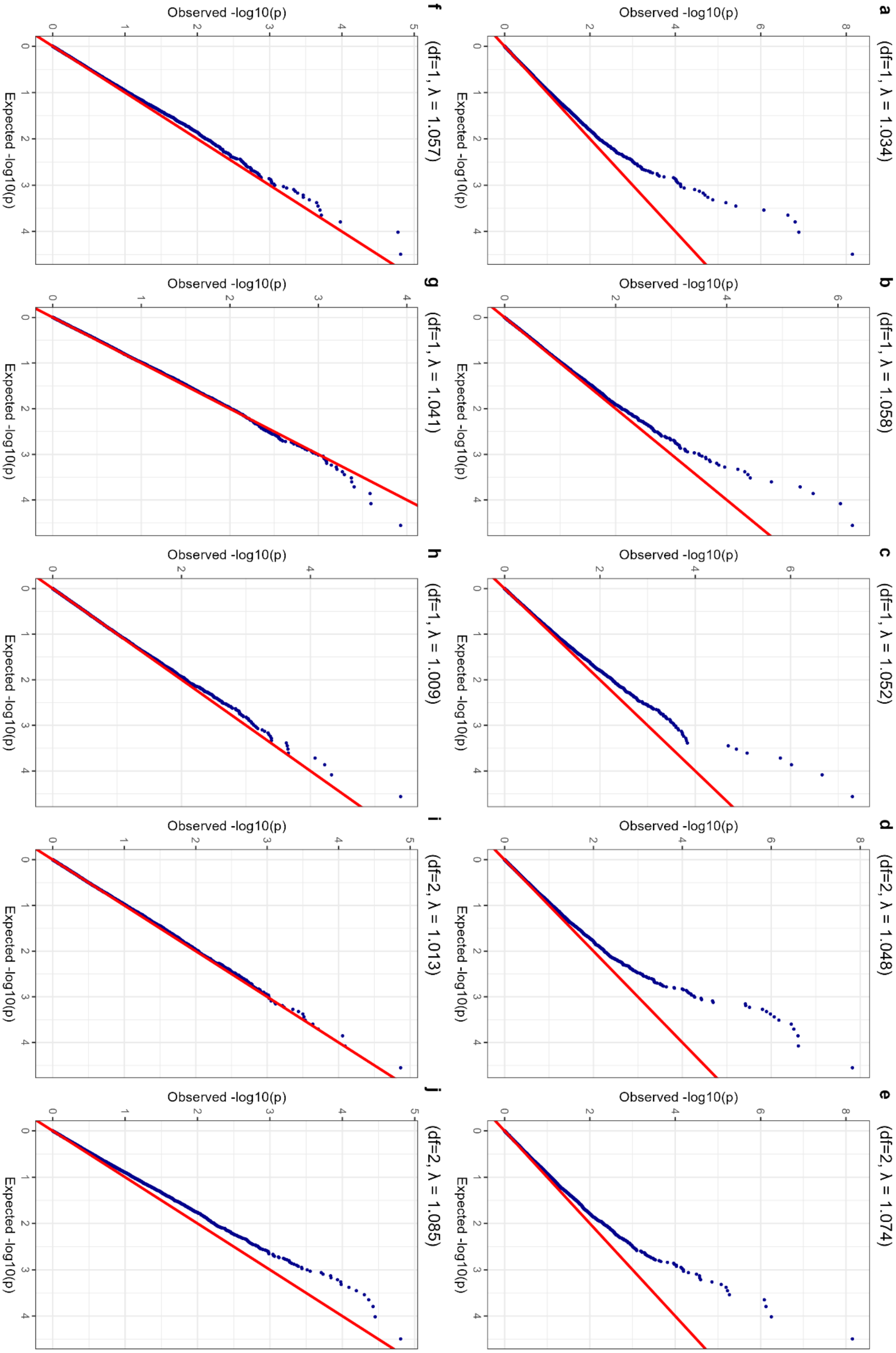

***Supplementary Figure 7** Q-Q plots for the GWAS marker association of the phenotypic trait Grain Yield GY. Subplots a to e are for the GWAS realized with SNP-based GRM and Subplots f to j for the GWAS realized with haplotype-based GRM. Subplots a and f are for the dosage [A]. Subplots b and g are for the dosage [F]. Subplots c and h are for the dosage [M]. Subplots d and i are for the dosage [FM]. Subplots e and j are for the dosage [AD].*

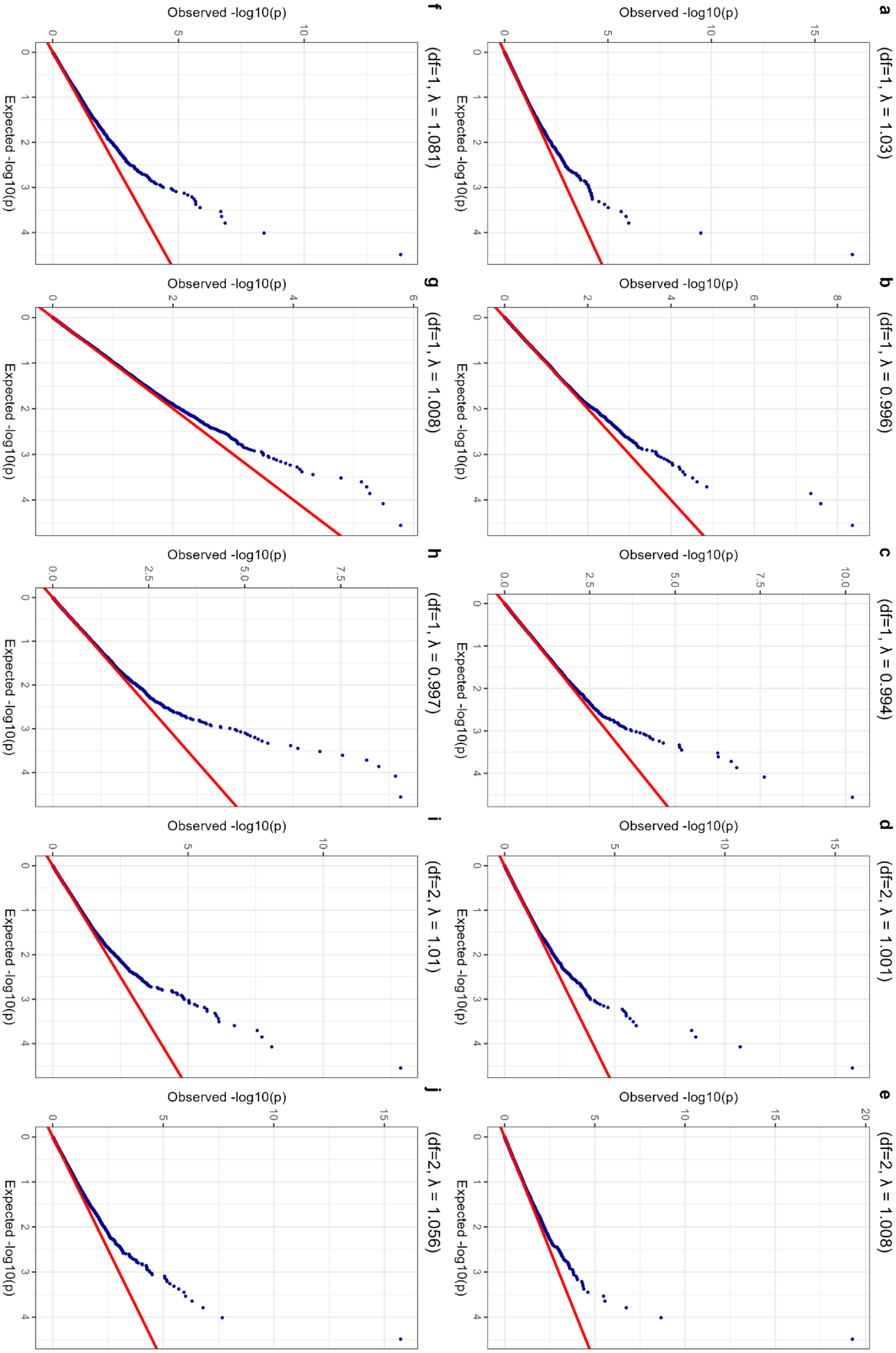

***Supplementary Figure 8*** *Q-Q plots for the GWAS marker association of the phenotypic trait Plant Height PH. Subplots a to e are for the GWAS realized with SNP-based GRM and Subplots f to j for the GWAS realized with haplotype-based GRM. Subplots a and f are for the dosage [A]. Subplots b and g are for the dosage [F]. Subplots c and h are for the dosage [M]. Subplots d and i are for the dosage [FM]. Subplots e and j are for the dosage [AD].*

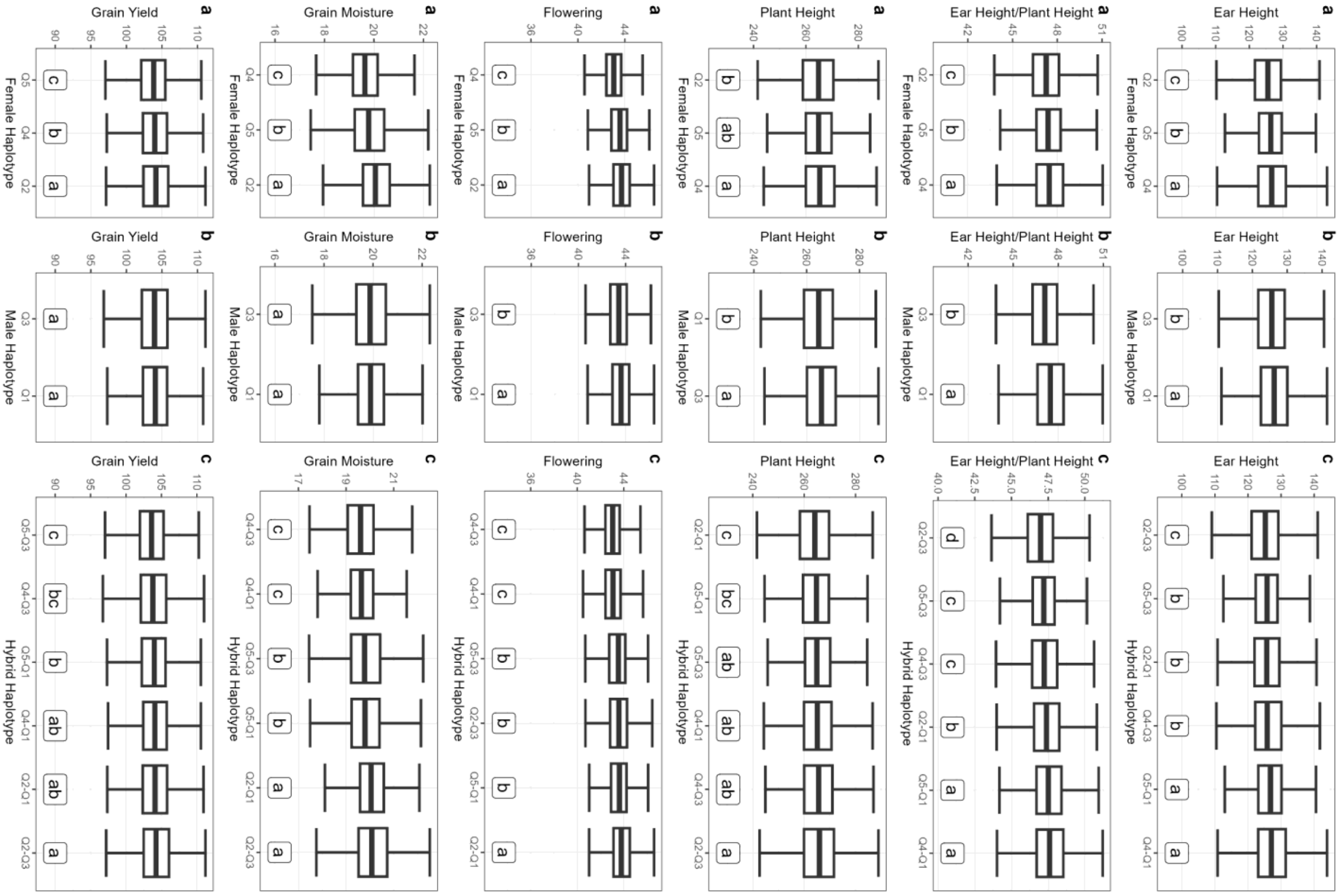

***Supplementary Figure 9** Boxplots for the haplotypes obtained from QTL1.1 depending on each phenotypic trait. Letters correspond to the Tukey HSD test groups.*

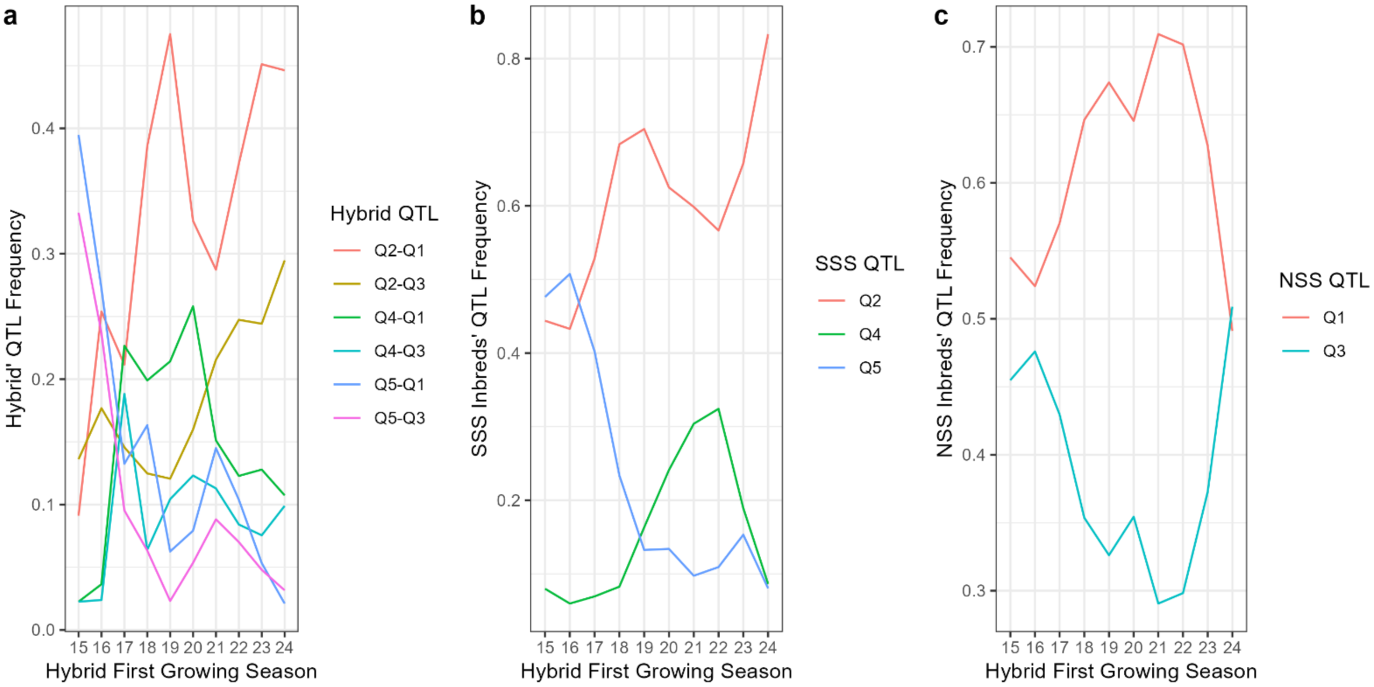

***Supplementary Figure 10** Evolution of the frequencies of the haplotype from QTL1.1 depending on the hybrid first growing season, for the female SSS haplotype, male NSS haplotype, and the hybrid combination haplotype*

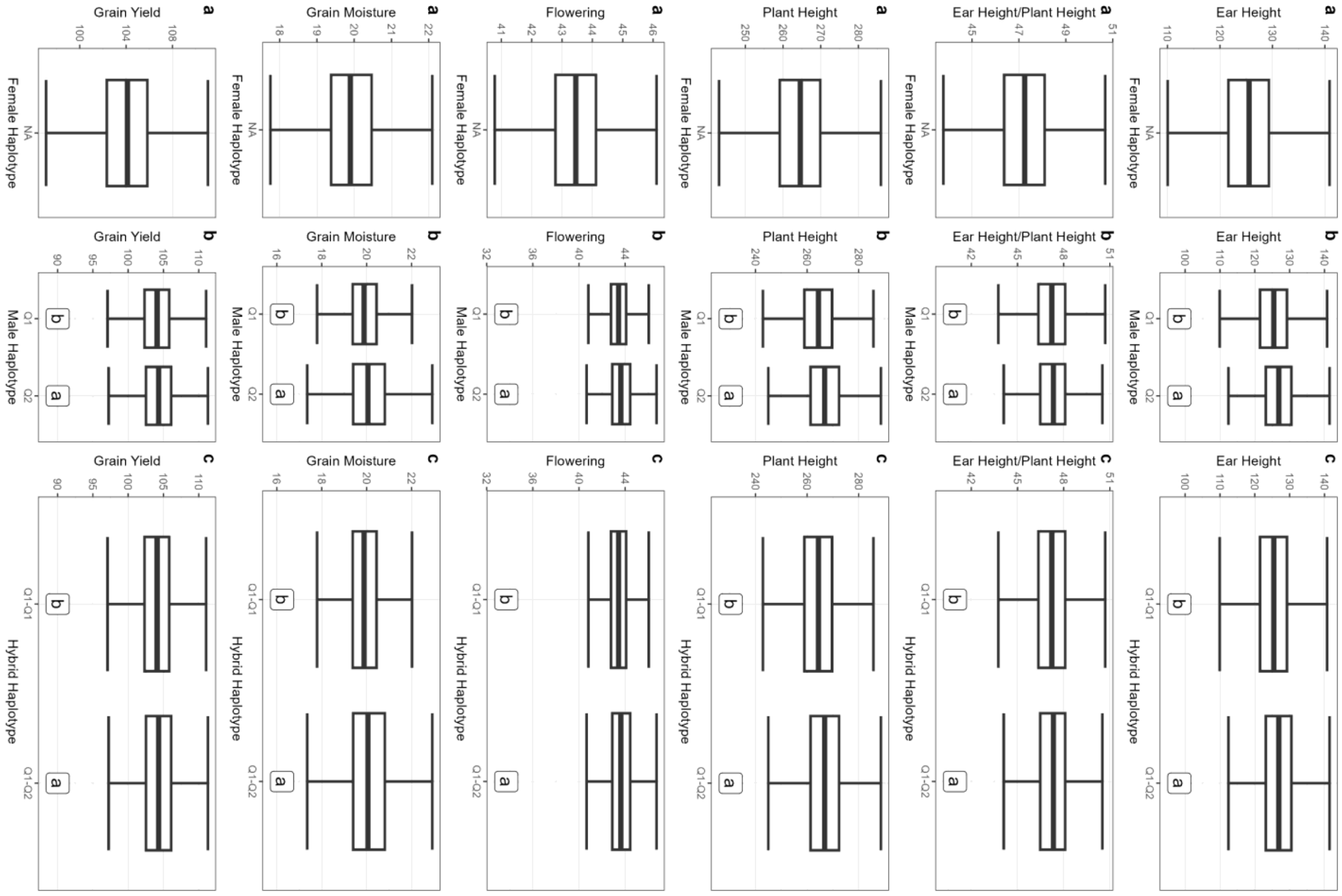

***Supplementary Figure 11** Boxplots for the haplotypes obtained from QTL3.1 depending on each phenotypic trait. Letters correspond to the Tukey HSD test groups.*

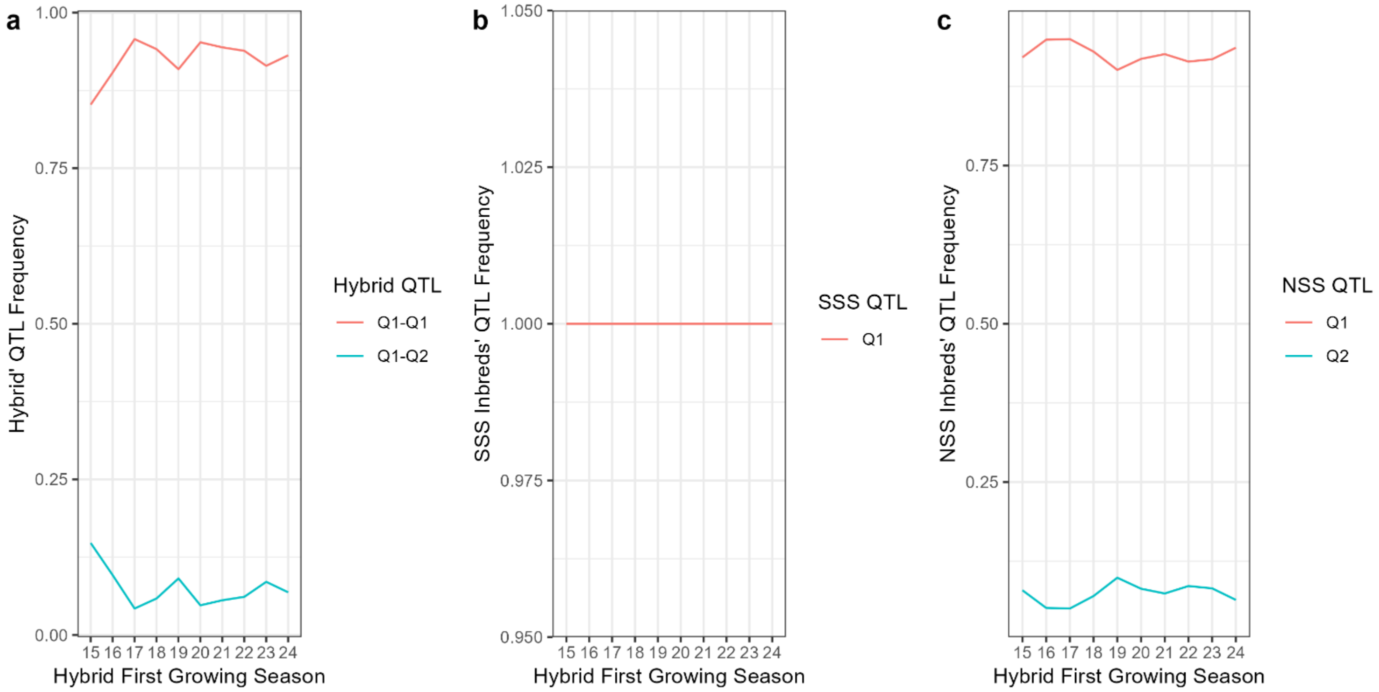

***Supplementary Figure 12** Evolution of the frequencies of the haplotype from QTL3.1 depending on the hybrid first growing season, for the female SSS haplotype, male NSS haplotype, and the hybrid combination haplotype*

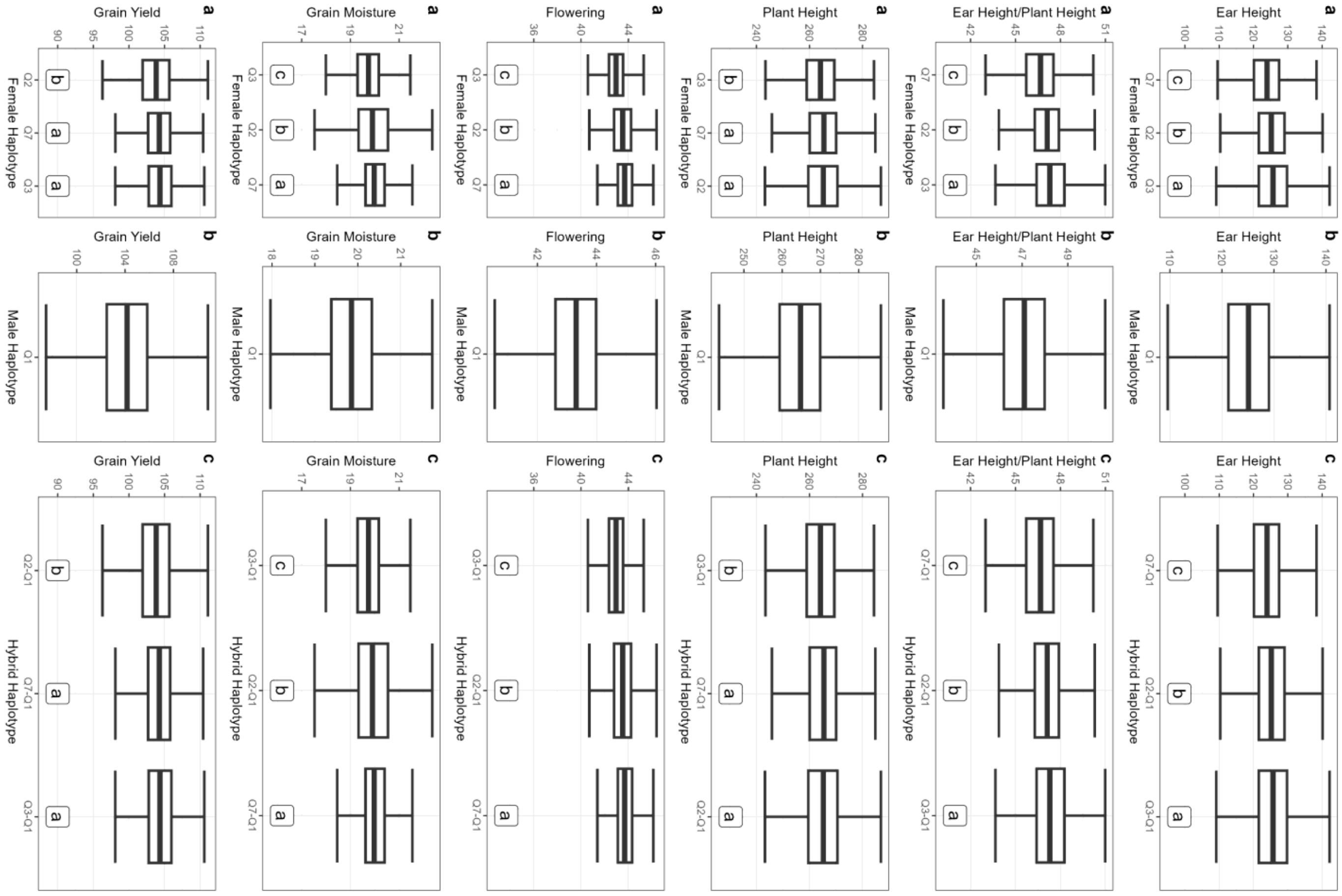

***Supplementary Figure 13*** *Boxplots for the haplotypes obtained from QTL3.2 depending on each phenotypic trait. Letters correspond to the Tukey HSD test groups.*

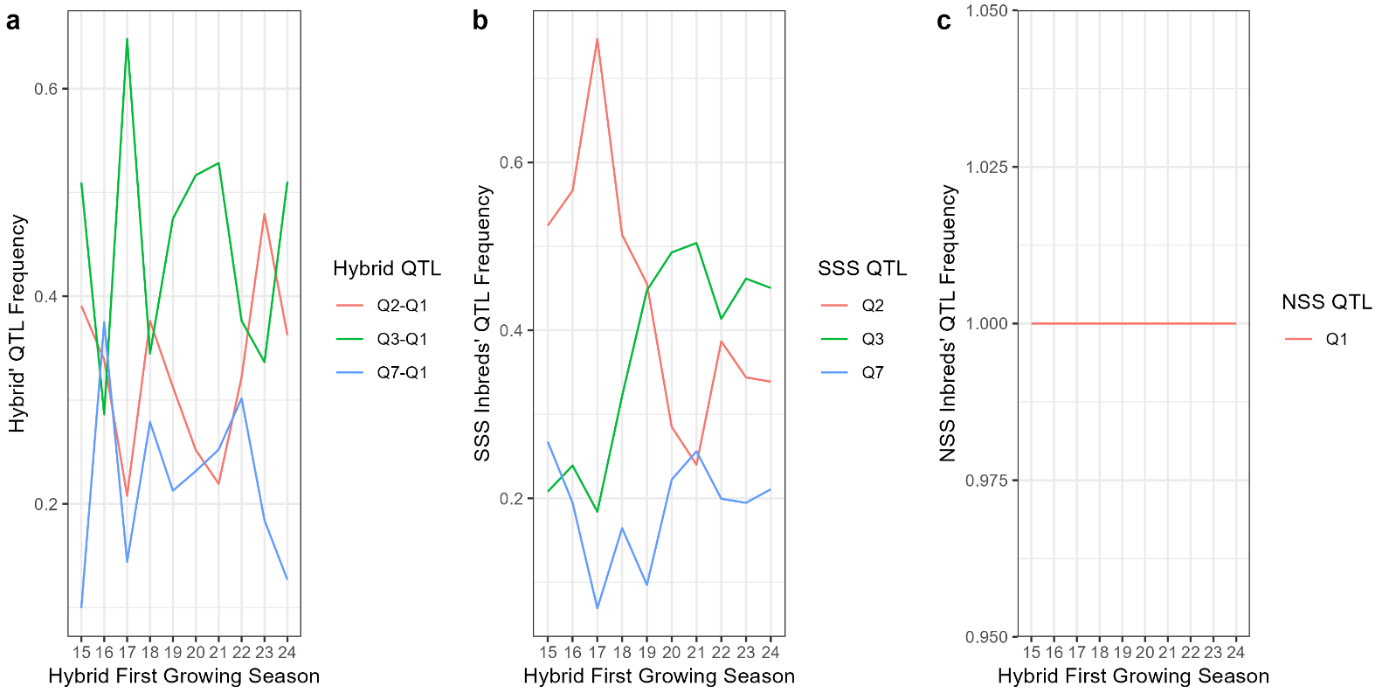

***Supplementary Figure 14*** *Evolution of the frequencies of the haplotype from QTL3.2 depending on the hybrid first growing season, for the female SSS haplotype, male NSS haplotype, and the hybrid combination haplotype*

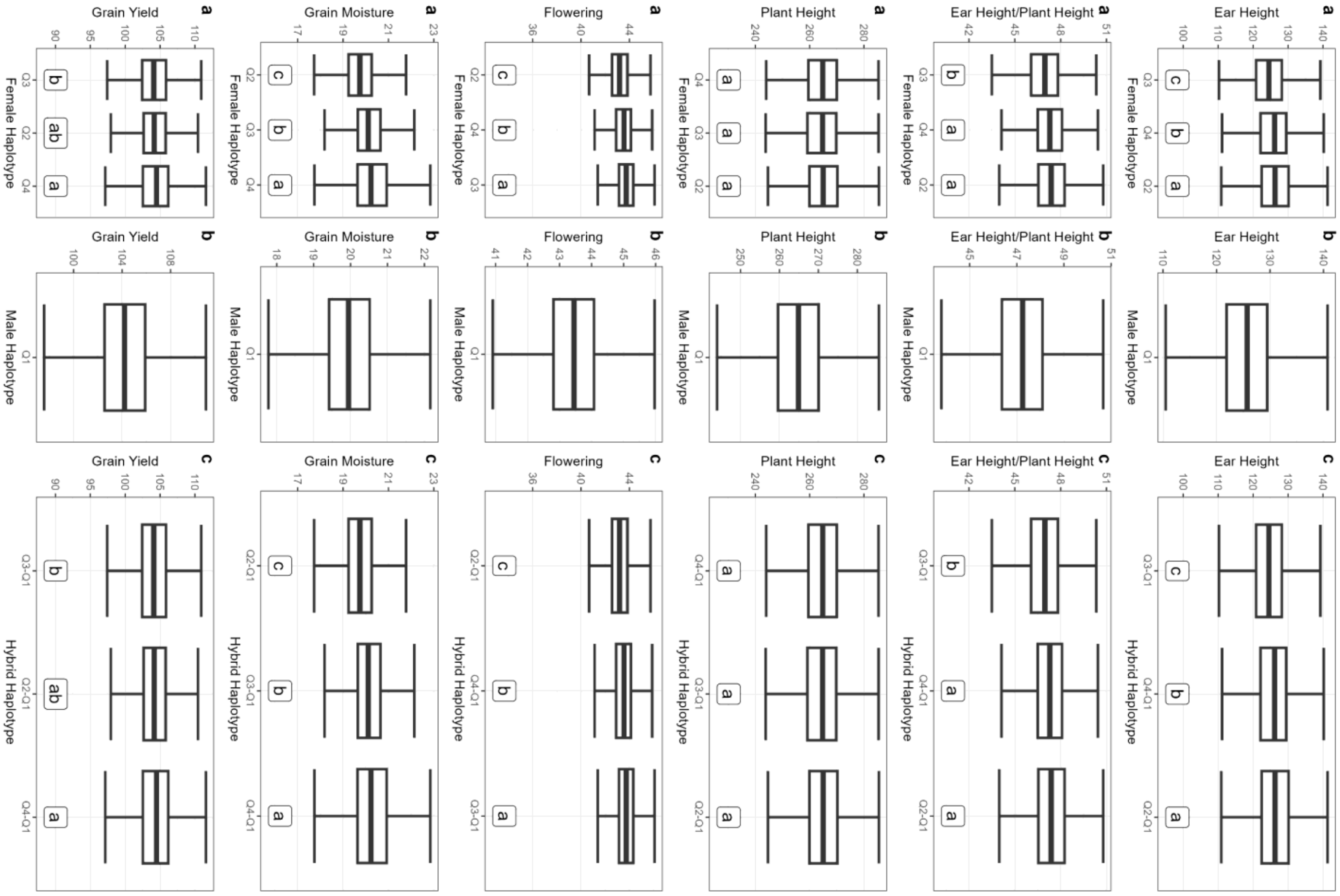

***Supplementary Figure 15** Boxplots for the haplotypes obtained from QTL3.3 with haplotype-based GRM depending on each phenotypic trait. Letters correspond to the Tukey HSD test groups.*

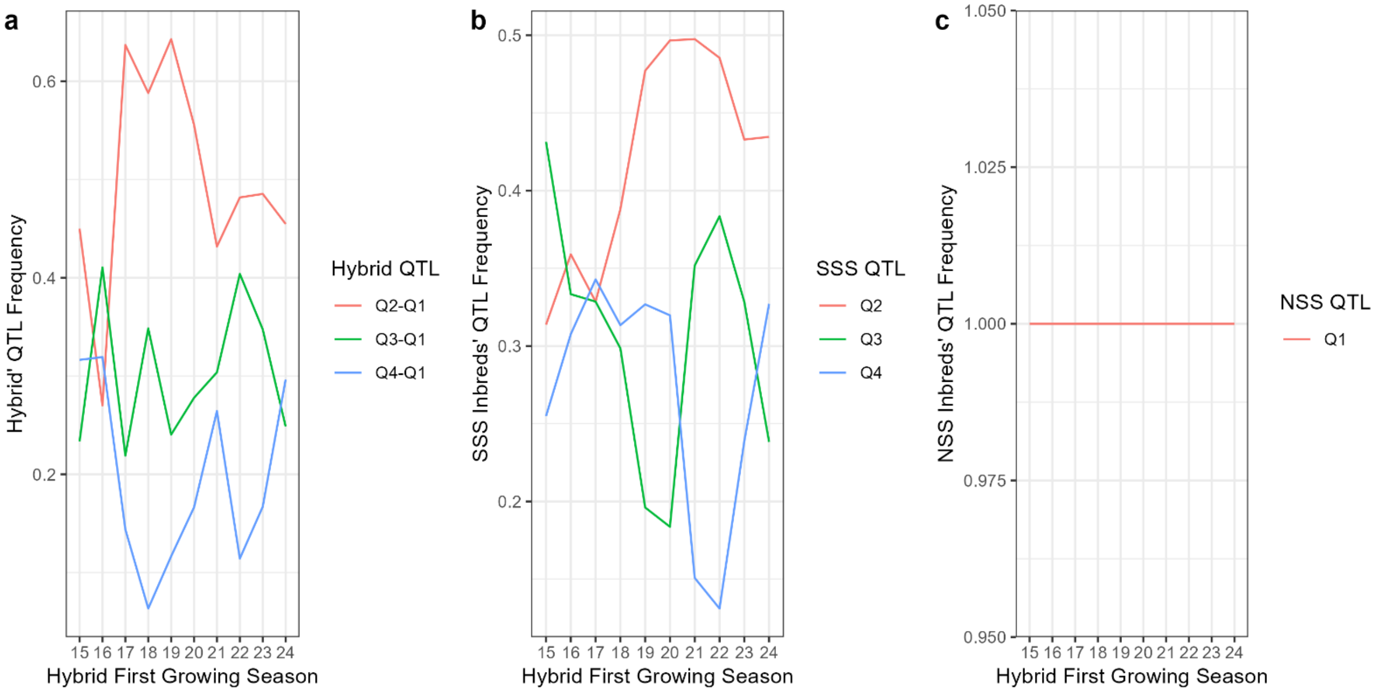

***Supplementary Figure 16** Evolution of the frequencies of the haplotype from QTL3.3 with haplotype-based GRM depending on the hybrid first growing season, for the female SSS haplotype, male NSS haplotype, and the hybrid combination haplotype*

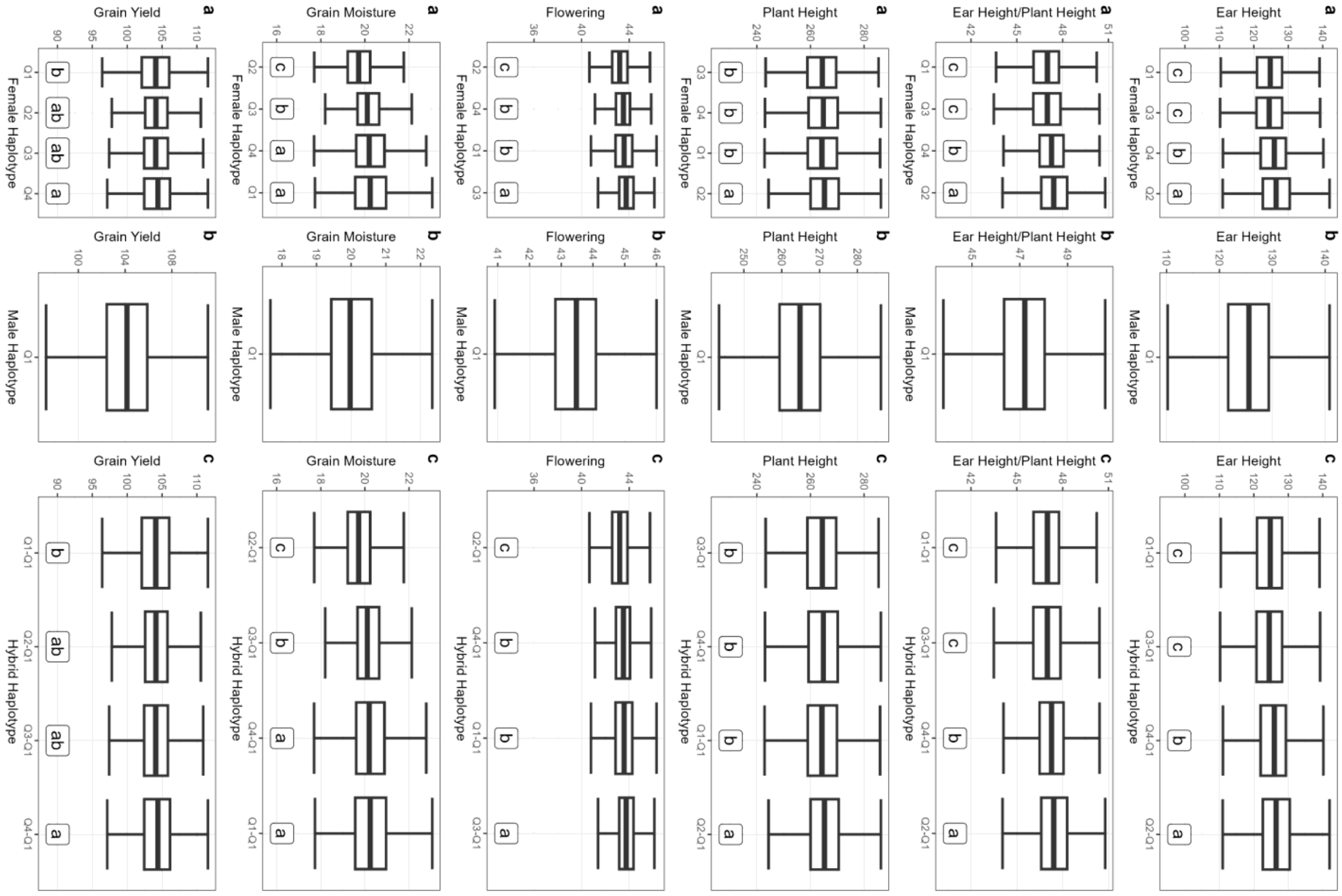

***Supplementary Figure 17*** *Boxplots for the haplotypes obtained from QTL3.3 with SNP-based GRM depending on each phenotypic trait. Letters correspond to the Tukey HSD test groups.*

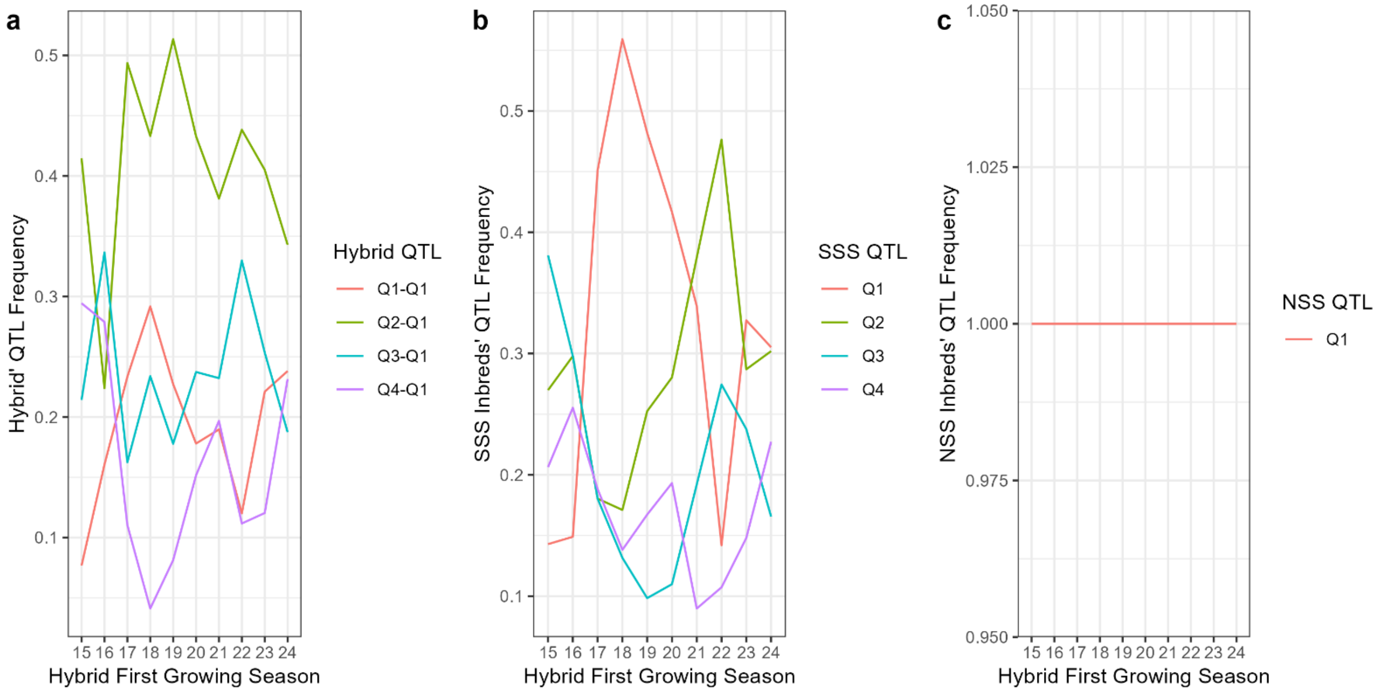

***Supplementary Figure 18*** *Evolution of the frequencies of the haplotype from QTL3.3 with SNP-based GRM depending on the hybrid first growing season, for the female SSS haplotype, male NSS haplotype, and the hybrid combination haplotype*

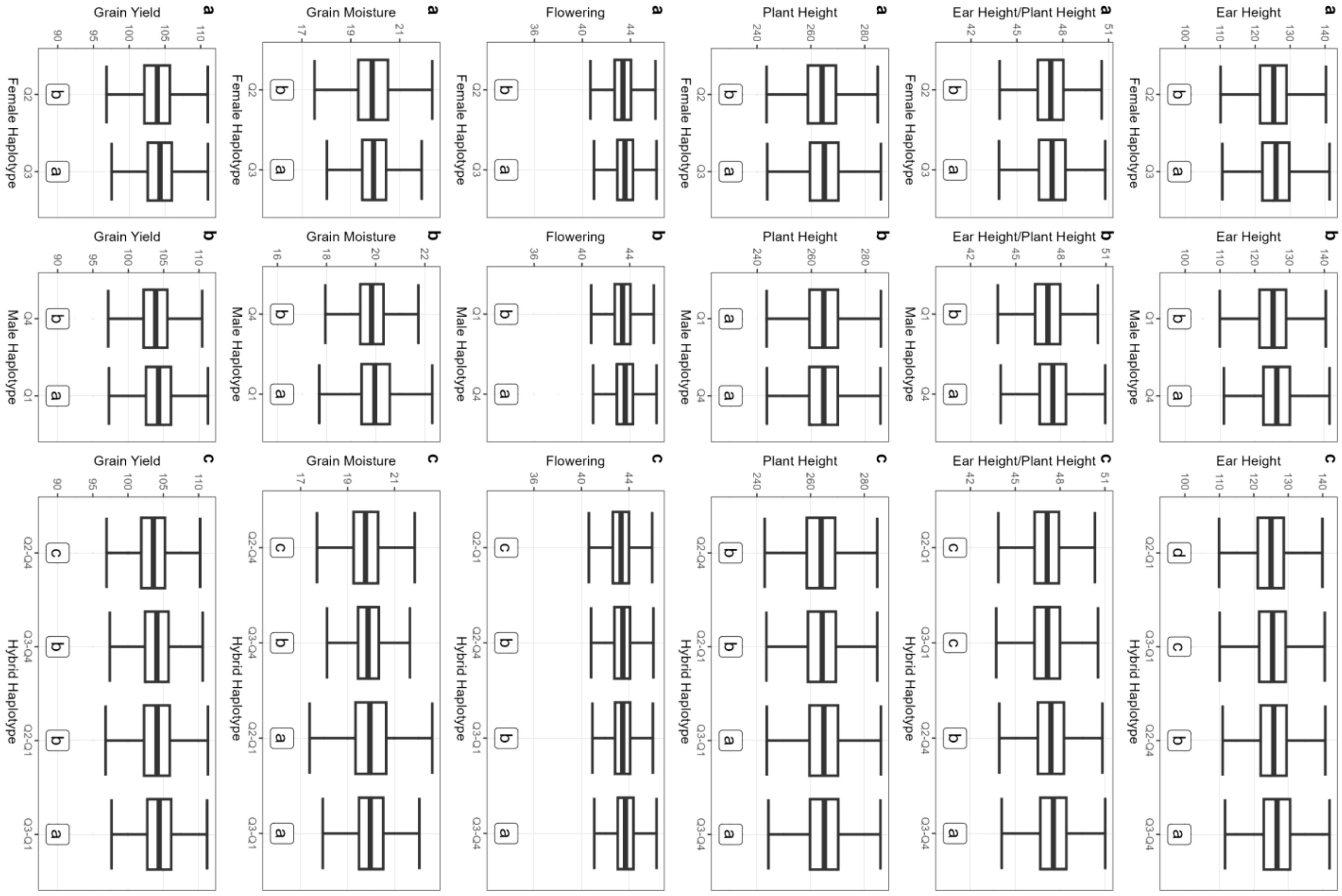

***Supplementary Figure 19*** *Boxplots for the haplotypes obtained from QTL6.1 with haplotype-based GRM depending on each phenotypic trait. Letters correspond to the Tukey HSD test groups.*

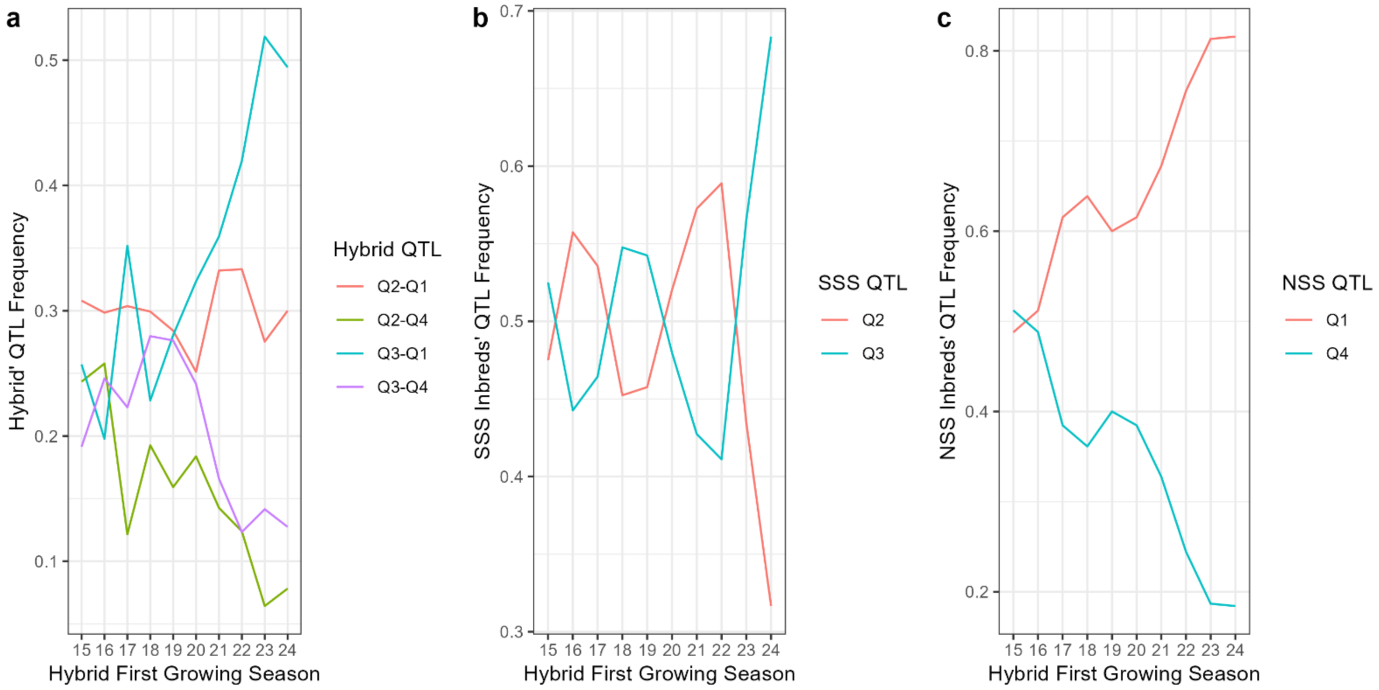

***Supplementary Figure 20*** *Evolution of the frequencies of the haplotype from QTL6.1 with haplotype-based GRM depending on the hybrid first growing season, for the female SSS haplotype, male NSS haplotype, and the hybrid combination haplotype*

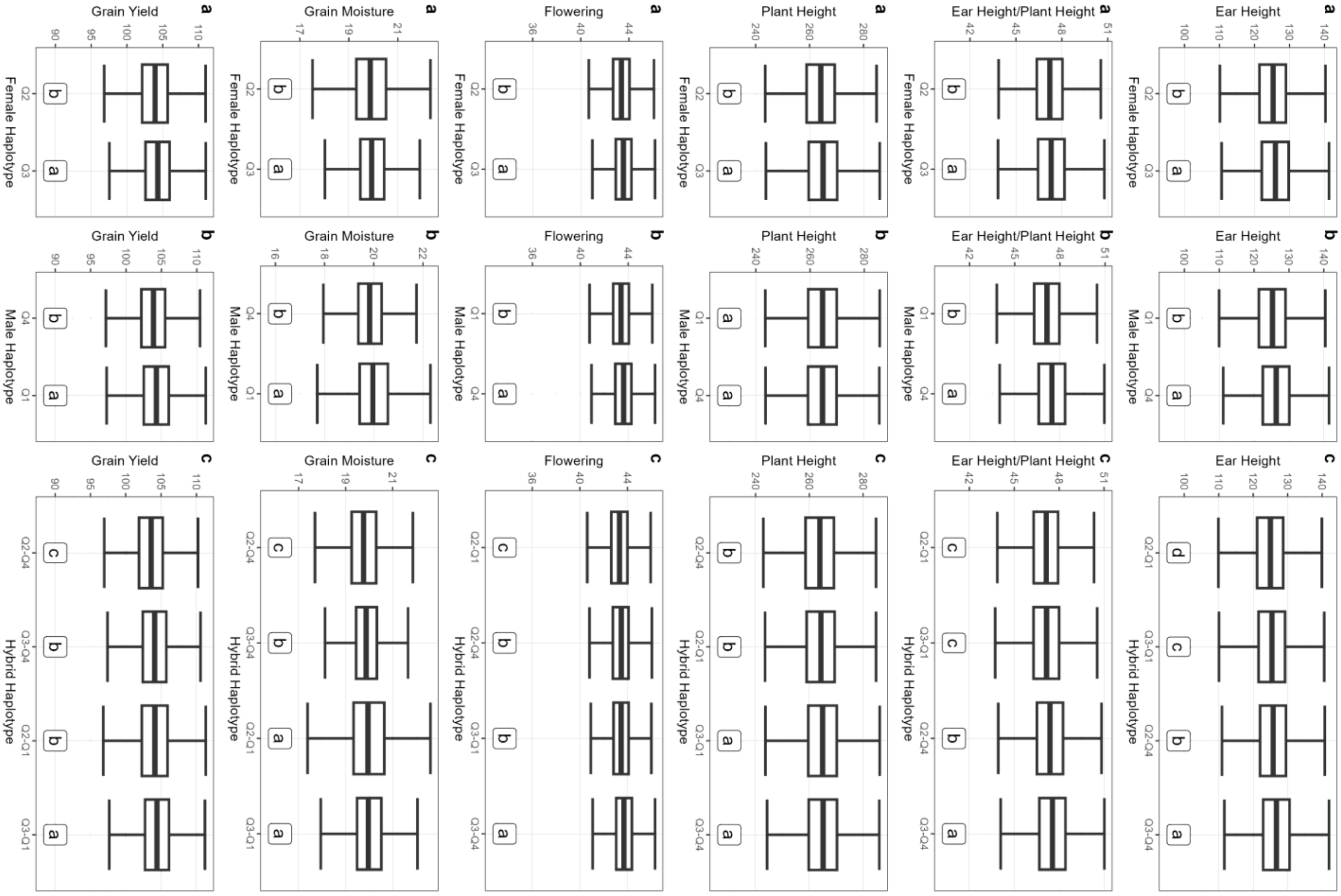

***Supplementary Figure 21** Boxplots for the haplotypes obtained from QTL6.1 with SNP-based GRM depending on each phenotypic trait. Letters correspond to the Tukey HSD test groups.*

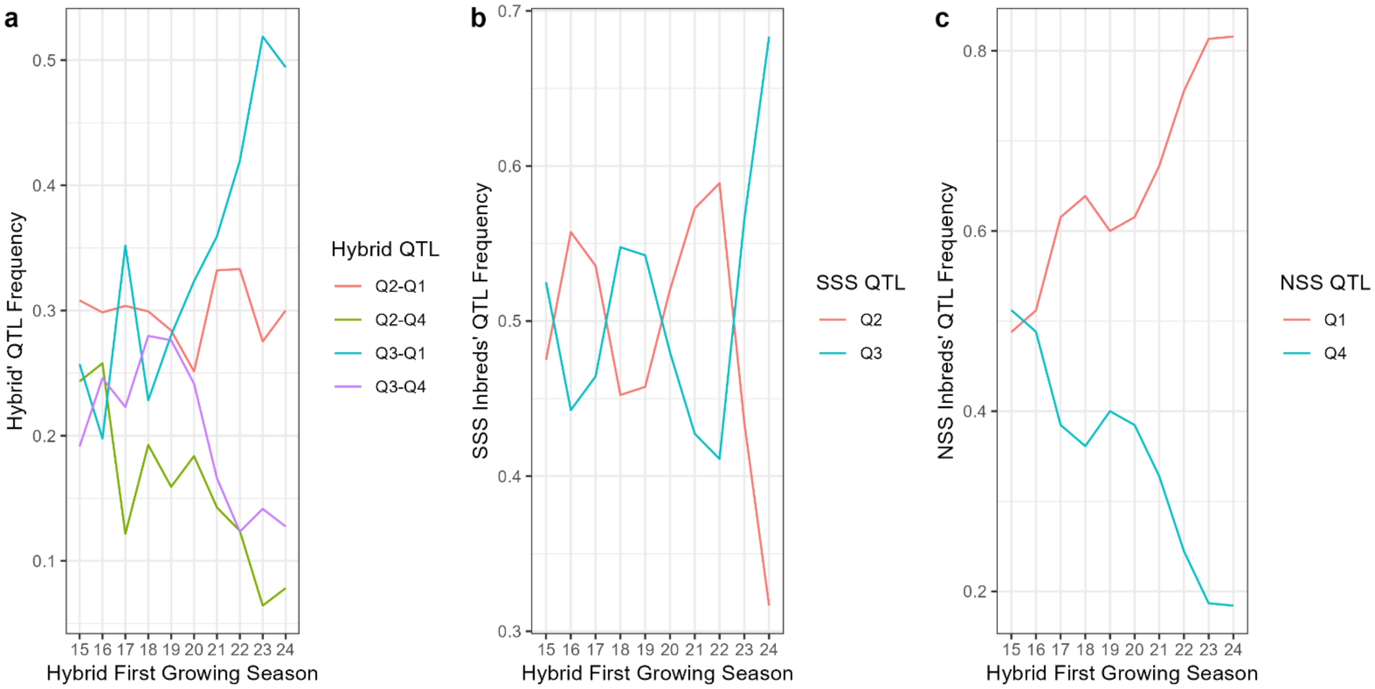

***Supplementary Figure 22** Evolution of the frequencies of the haplotype from QTL6.1 with SNP-based GRM depending on the hybrid first growing season, for the female SSS haplotype, male NSS haplotype, and the hybrid combination haplotype*

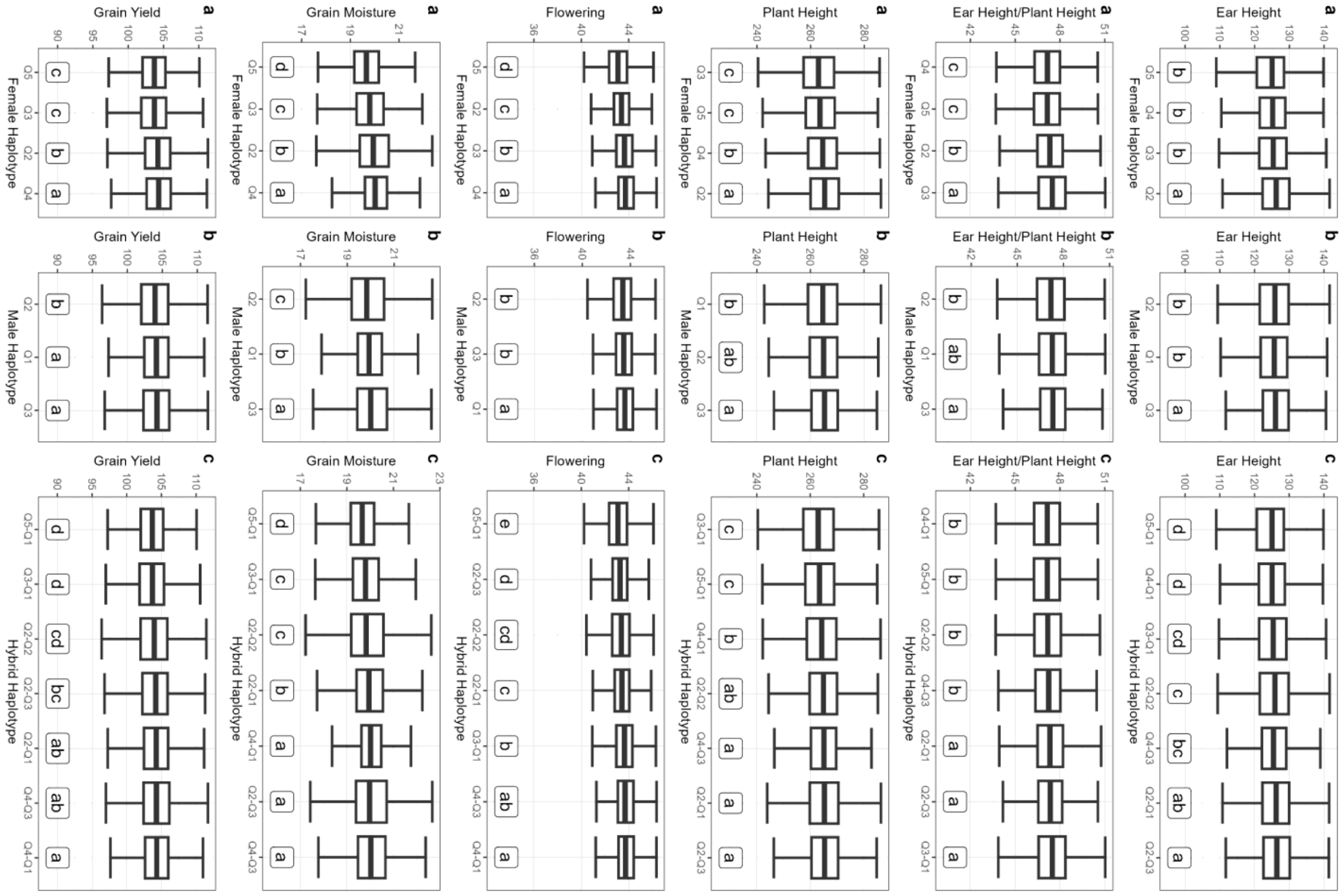

***Supplementary Figure 23*** *Boxplots for the haplotypes obtained from QTL6.2 depending on each phenotypic trait. Letters correspond to the Tukey HSD test groups.*

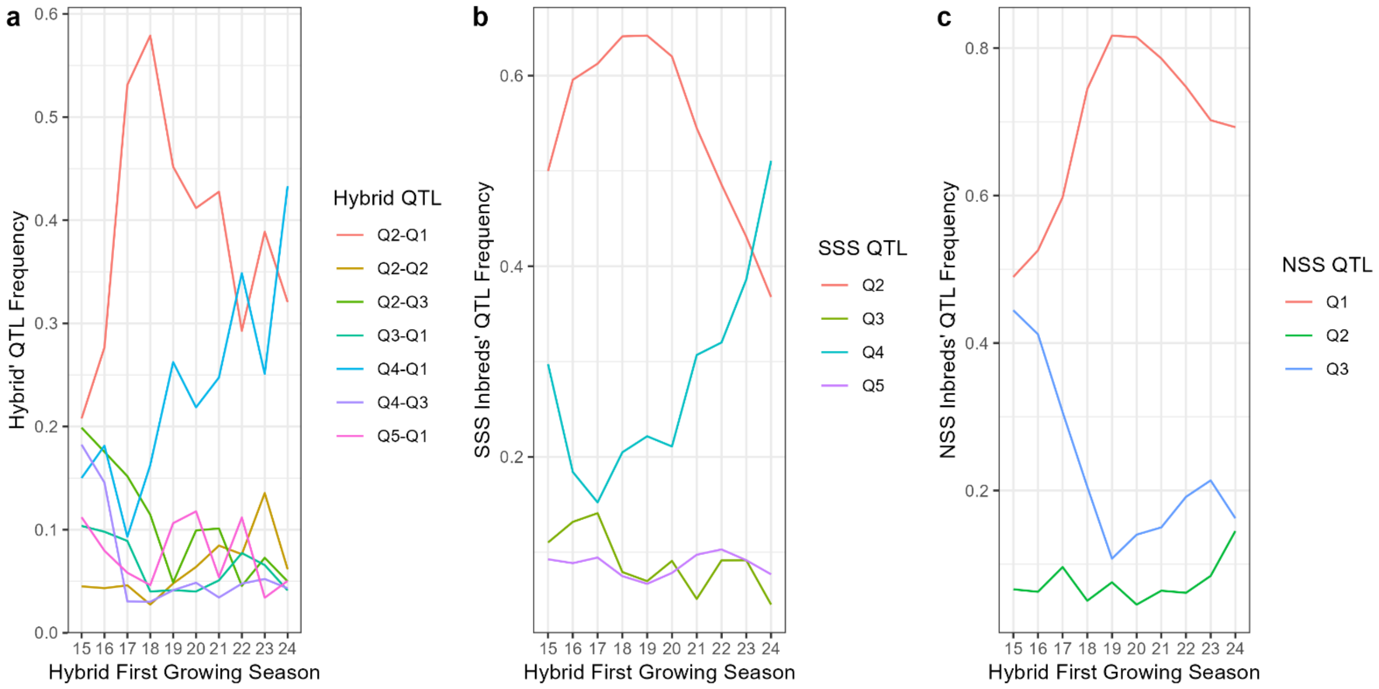

***Supplementary Figure 24*** *Evolution of the frequencies of the haplotype from QTL6.2 depending on the hybrid first growing season, for the female SSS haplotype, male NSS haplotype, and the hybrid combination haplotype*

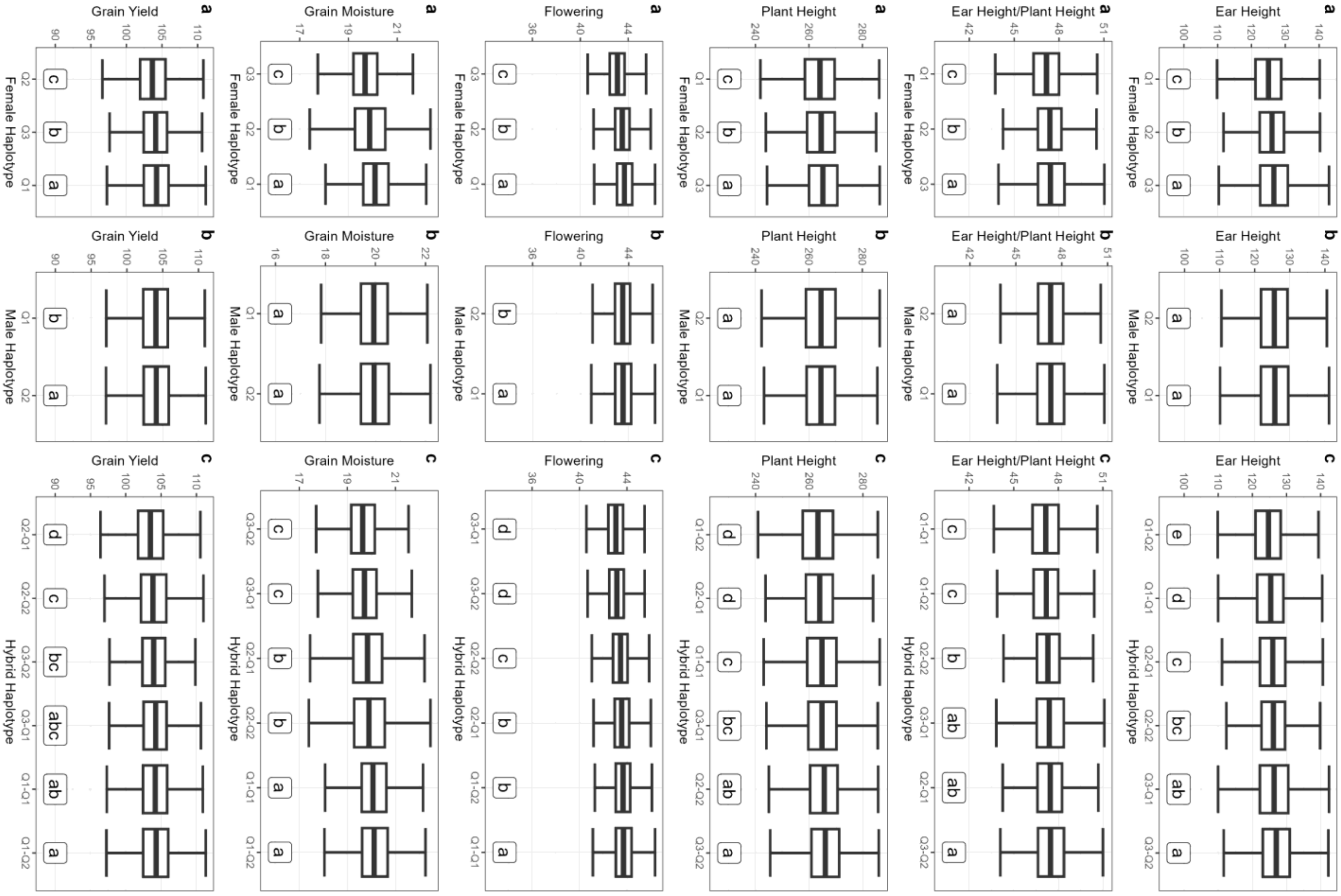

***Supplementary Figure 25*** *Boxplots for the haplotypes obtained from QTL7.1 depending on each phenotypic trait. Letters correspond to the Tukey HSD test groups.*

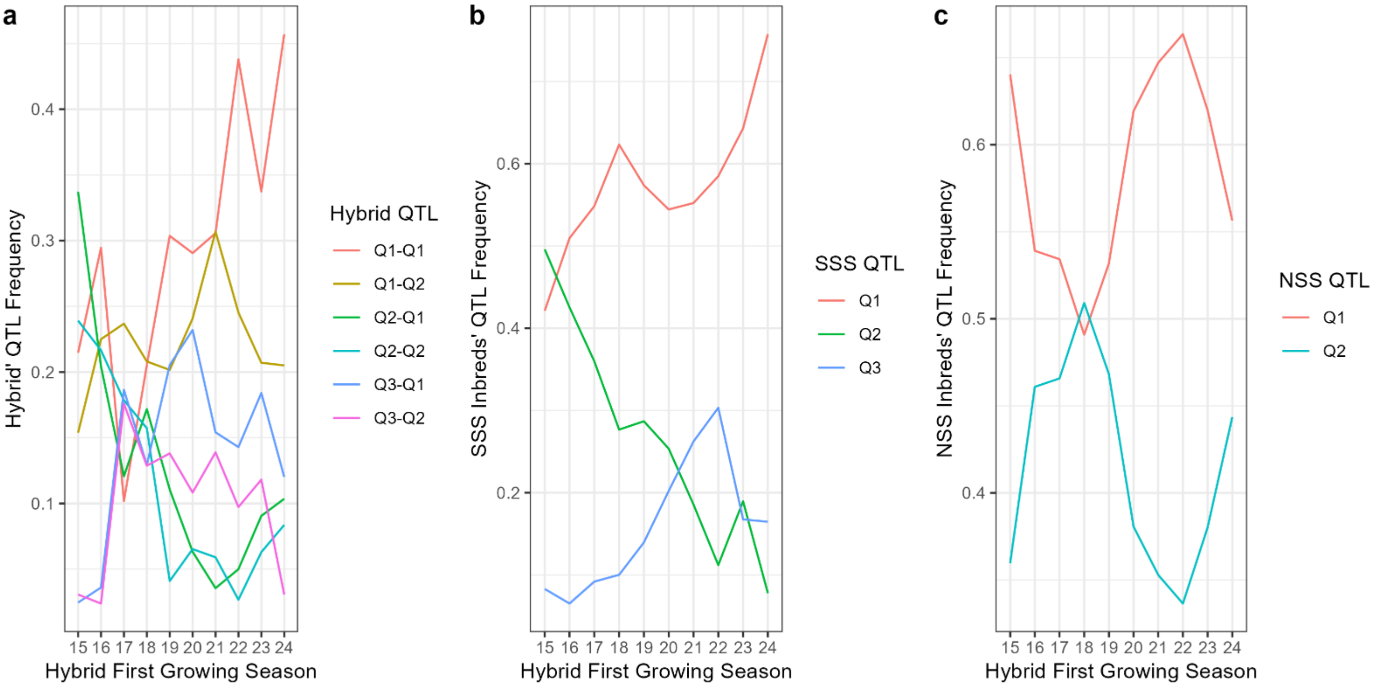

***Supplementary Figure 26*** *Evolution of the frequencies of the haplotype from QTL7.1 depending on the hybrid first growing season, for the female SSS haplotype, male NSS haplotype, and the hybrid combination haplotype*

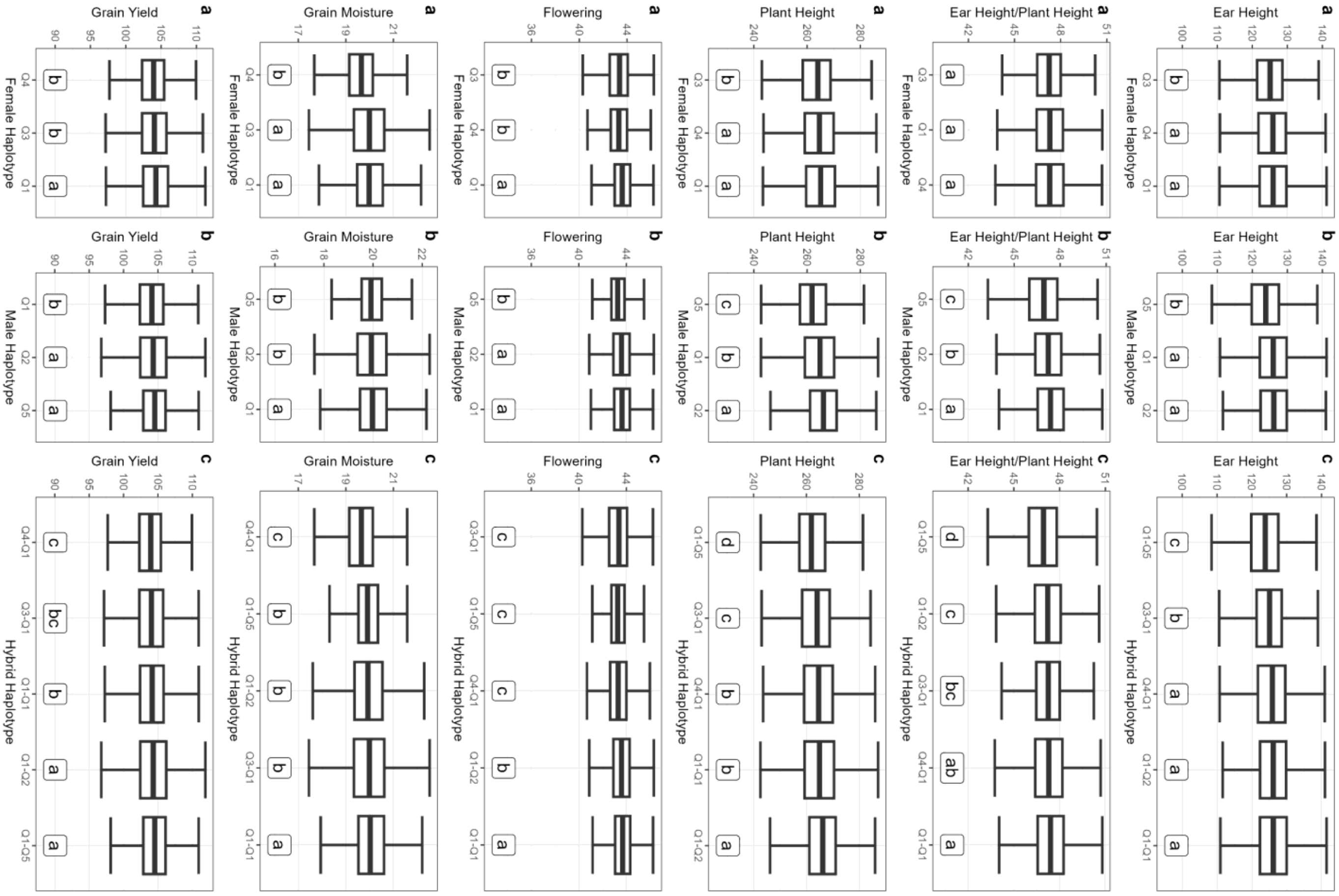

***Supplementary Figure 27** Boxplots for the haplotypes obtained from QTL8.1 with haplotype-based GRM depending on each phenotypic trait. Letters correspond to the Tukey HSD test groups.*

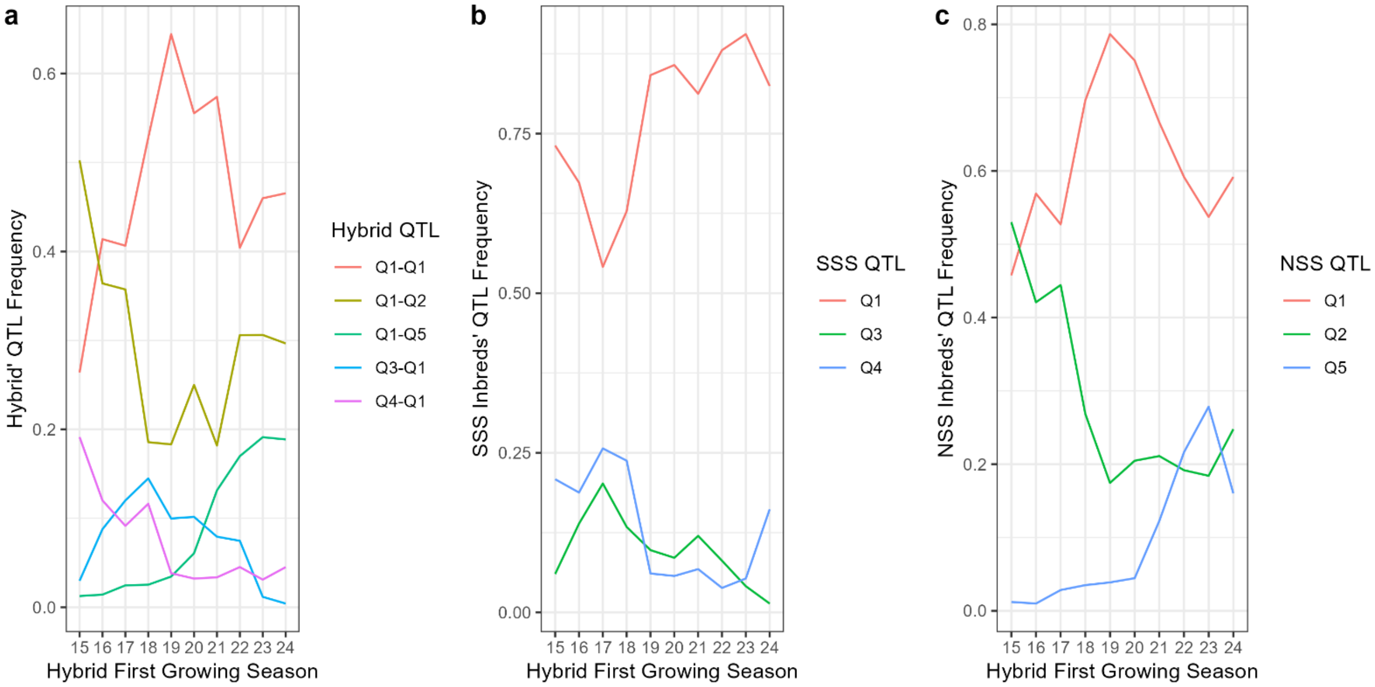

***Supplementary Figure 28** Evolution of the frequencies of the haplotype from QTL8.1 with haplotype-based GRM depending on the hybrid first growing season, for the female SSS haplotype, male NSS haplotype, and the hybrid combination haplotype*

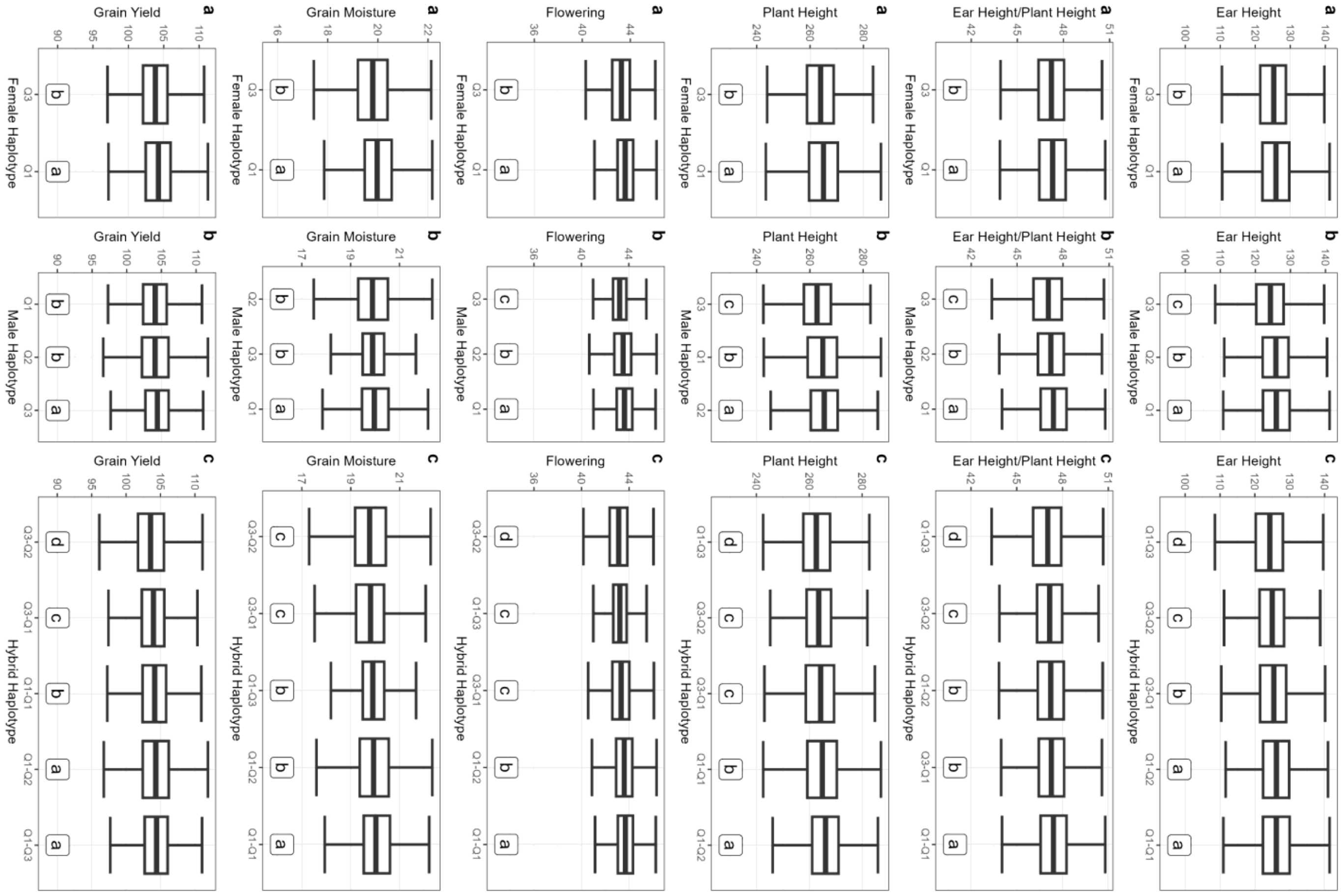

***Supplementary Figure 29*** *Boxplots for the haplotypes obtained from QTL8.1 with SNP-based GRM depending on each phenotypic trait. Letters correspond to the Tukey HSD test groups.*

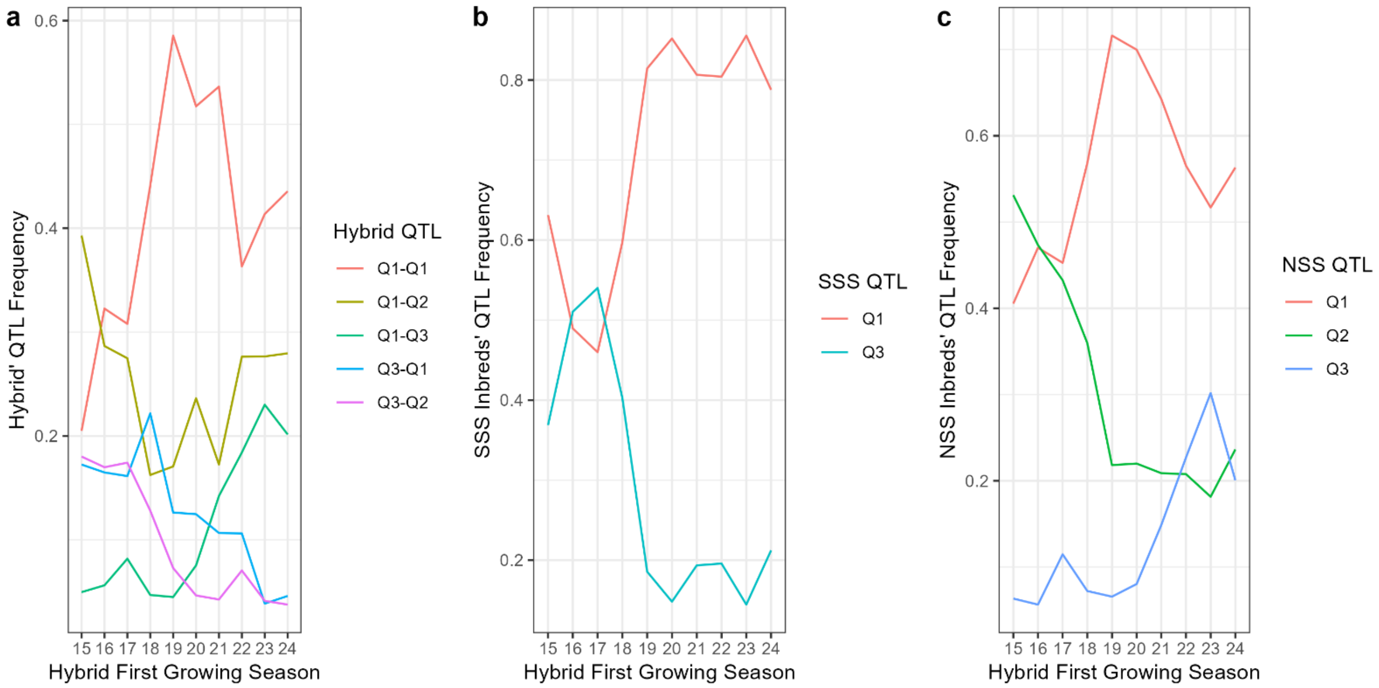

***Supplementary Figure 30*** *Evolution of the frequencies of the haplotype from QTL8.1 with SNP-based GRM depending on the hybrid first growing season, for the female SSS haplotype, male NSS haplotype, and the hybrid combination haplotype*

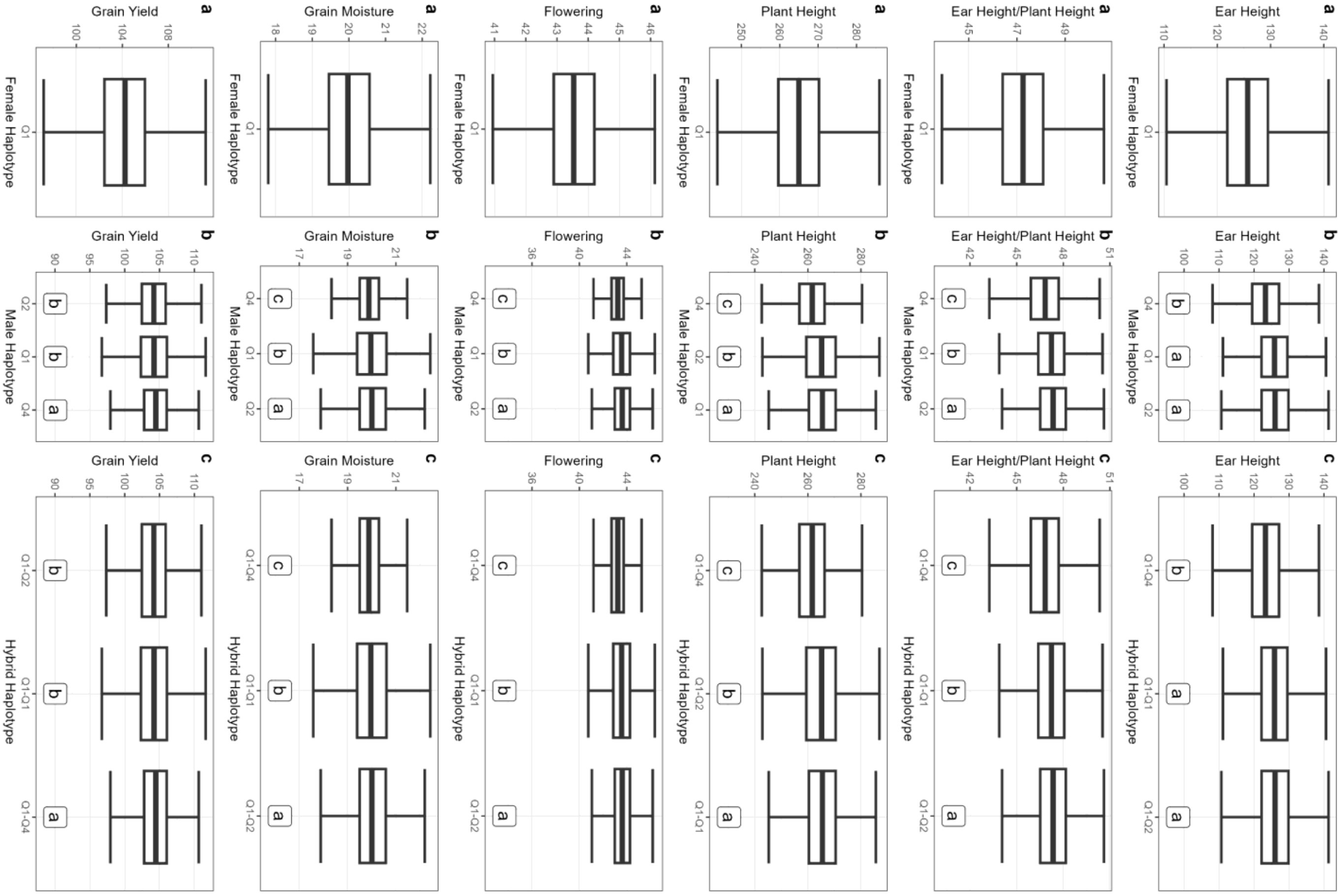

***Supplementary Figure 31** Boxplots for the haplotypes obtained from QTL8.2 depending on each phenotypic trait. Letters correspond to the Tukey HSD test groups.*

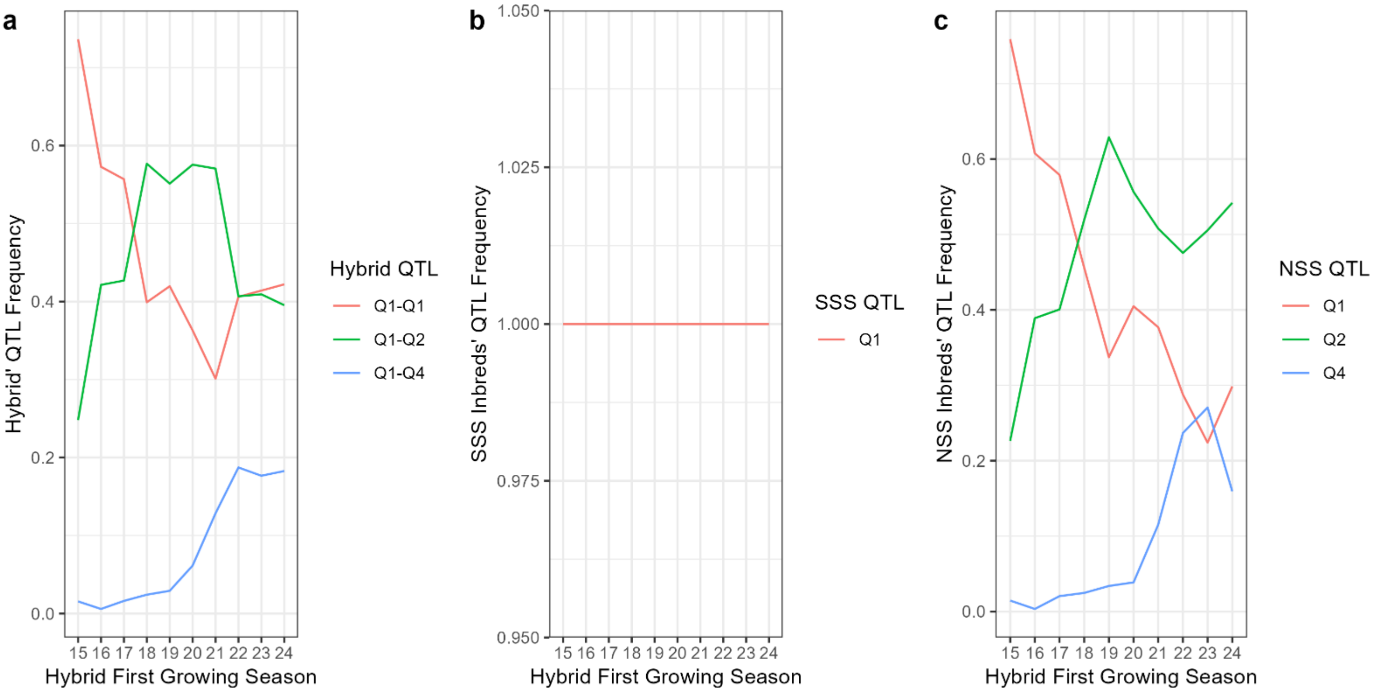

***Supplementary Figure 32** Evolution of the frequencies of the haplotype from QTL8.2 depending on the hybrid first growing season, for the female SSS haplotype, male NSS haplotype, and the hybrid combination haplotype*
